# Spontaneous Facial Movement Dynamics Embody Social Inference and Coordination

**DOI:** 10.64898/2026.12.25.776104

**Authors:** Guangyao Qi, Soo-Ji Baek, Amelia Johnson, Shreya Saxena, Steve W. C. Chang

## Abstract

Coordinated social behaviors require interacting agents to generate predictions about the actions of one another, evaluate shared outcomes, and adapt behavior across time. While these are core computations in multi-agent reinforcement learning, it remains unclear whether and how these components are expressed in the internal state dynamics of agents. Here, we studied spontaneous facial dynamics in pairs of macaques performing a social gaze coordination game. Monkeys coordinated more frequently than expected under independent decision-making and exhibited faster response times on coordinated than uncoordinated trials, indicating active mutual prediction, not coincidental alignment. Recurrent agents trained on the same game with multi-agent reinforcement learning also learned to coordinate, where ablating predictions made by each agent of both its own upcoming actions and those of its partner abolished this coordination. To investigate whether spontaneous facial dynamics carry these predictions, we derived facial motion energy from frame-by-frame keypoint displacement, providing a model-free measure of facial movement. Pre-stimulus baseline motion carried separable signals of the upcoming action of the agent, the action of the partner, and the joint action, expressed in partly distinct facial regions. Facial dynamics further carried signals of outcome evaluation and signed prediction errors, and trial-by-trial variability in these facial prediction errors predicted subsequent behavioral adjustment. Moreover, a shared, low-dimensional facial dynamics subspace between social agents underpinned how monkeys predicted the coordinated behavior of the partner. Finally, predictive information about social coordination was distributed across multiple facial action units, highlighting a prominent role for distributed facial dynamics in signaling social alignment. Together, these results show that primate facial dynamics embody a shared, compositional expression of predictive and learning-related computations, offering a continuous behavioral window onto the internally guided mechanisms supporting real-time social coordination.

## Introduction

Effective social interaction requires that individuals continuously predict one another’s actions, evaluate shared outcomes, and update expectations over time ^1,2^. Inference-based social coordination is a hallmark of advanced social decision-making involving multiple agents and can be formalized in computational frameworks such as multi-agent reinforcement learning (MARL) ^3^, where agents maintain internal models of others to align behavior in real time ^4^. Coordinated actions, ranging from joint attention to cooperative decision-making, often emerge without explicit communication, suggesting that predictions and inferences about others’ intentions are generated internally rather than externally instructed ^5^. Despite extensive research in social decision-making ^6–8^, it remains unknown how these predictive computations unfold over time in spontaneous movements of facial features during naturalistic social interaction.

Facial movements are a prominent channel through which both human and nonhuman primates convey and regulate social information ^9,10^. In addition to their communicative role, facial movements are tightly coupled to internal states such as arousal, expectation, and outcome evaluation ^11,12^. Prior work has shown that facial dynamics covary with cognitive variables, including reward anticipation, uncertainty, and learning signals, suggesting that facial movements may reflect ongoing internal computations as opposed to merely expressive output ^13,14^. Recent advances in high-resolution videography and landmark-based tracking have enabled quantitative analyses of primate facial movements with fine temporal precision ^15–19^. These approaches reveal that facial activity is structured, coordinated across facial regions, and amenable to continuous measurement, raising the possibility that facial dynamics provide a real-time readout of internal predictive and evaluative processes during social coordination behavior ^20^. Here we directly tested this hypothesis that spontaneous facial dynamics embody the predictive computations that support social coordination.

In dyads of macaques performing a social gaze coordination game that requires simultaneous decisions, we asked whether spontaneously occurring facial dynamics preceding action encode expectations about one’s own behavior, the partner’s behavior, and jointly favorable outcomes, and whether these signals predict successful coordination. To ask which computations this coordination requires, we also trained pairs of recurrent agents on the same game with MARL to evaluate if it learns to coordinate and whether the predictions of both its own and its partner’s upcoming action in the hidden state is required for coordination. Using high-resolution facial landmark tracking and computational modeling, we then asked whether facial dynamics provide a trial-to-trial readout of predictive, evaluative, and learning-related computations during dyadic coordination, and if these dynamics align across agents in a shared low-dimensional space. Finally, we defined a set of continuous, keypoint-derived action units (AUs) and quantified how baseline facial AU activity predicts upcoming outcomes and how the interactions among AUs organize facial behavior. By integrating behavioral, computational, and facial analyses, our study positions facial dynamics as a measurable and structured substrate through which internal social computations are embodied during real-time primate interaction.

## Results

### Social coordination reflects mutual prediction over independent choice

A total of four macaques in three pairs (MT-MH [M1-M2], ML-ME, ML-MH) participated in a social gaze coordination game in which both agents were required to make temporally coordinated gaze fixations on stimuli positioned between them (**Fig. 1A**). On each trial, monkeys decided whether to fixate on the central stimulus to receive a drop of juice reward. Critically, an additional drop of juice reward was delivered if and only if both monkeys coordinated their gaze to the central target within the sample and decision phase of the same trial (Methods), defining a successfully coordinated mutual benefit (**Fig. 1B**). This task structure with a defined payoff matrix allowed us to distinguish coordination from coincidental co-occurrence by directly comparing observed joint outcomes with those expected under independent decision-making. Importantly, during the game, two monkeys sat face-to-face, and their facial movements were continuously recorded (**Fig. 1C**).

**Figure 1.**
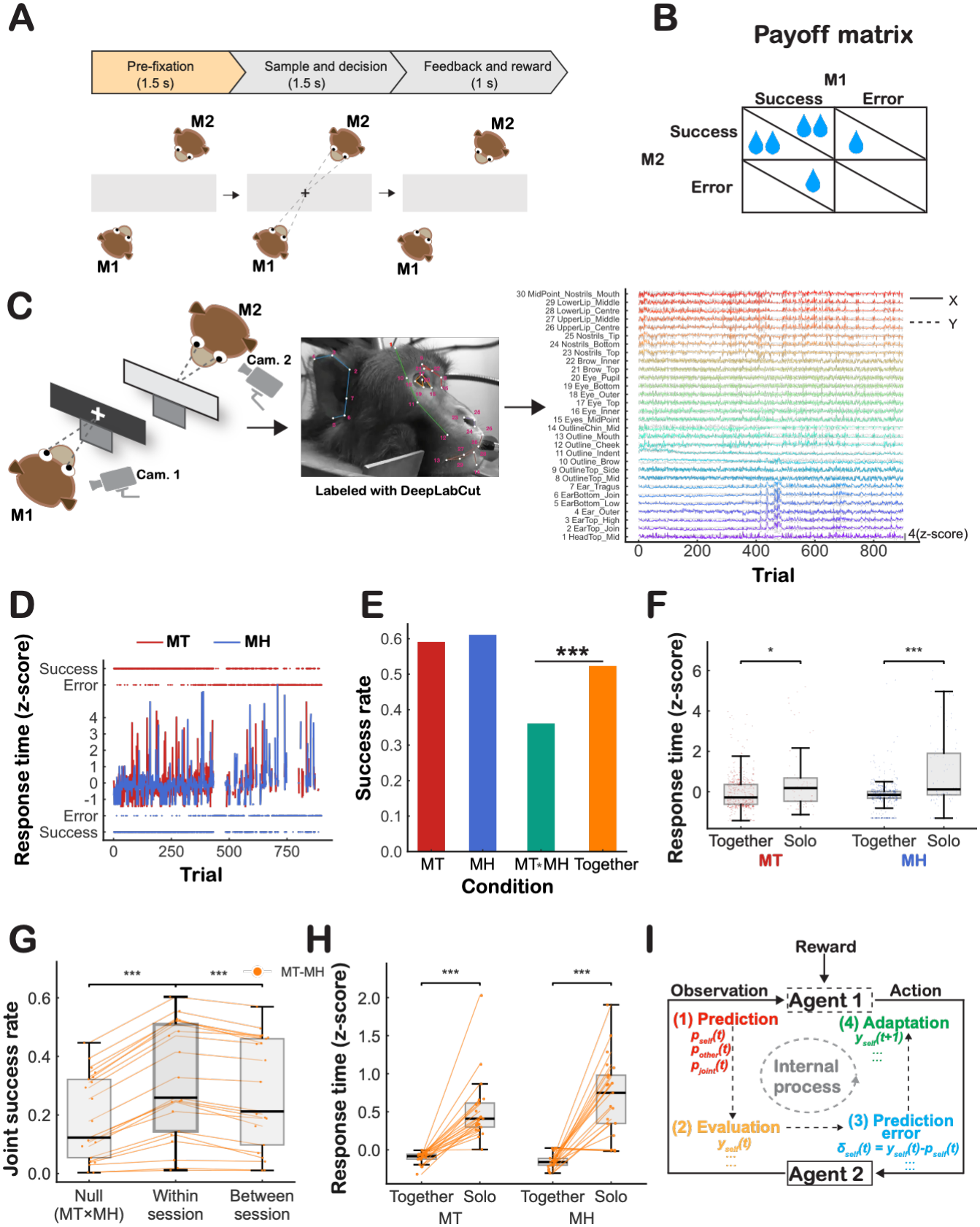
Social gaze coordination game, coordination behaviors, and conceptual framework. **(A)** Trial structure of the coordination game involving pairs of macaques sitting face-to-face. Both monkeys in a pair (M1 and M2) were required to fixate their gaze on a stimulus on the visual displays in front of them to receive a reward. The two display monitors were lowered to allow full visual access to each other’s faces. **(B)** The payoff matrix of the social gaze coordination game. When two monkeys fixated successfully in coordination, they received additional rewards than when they fixated solo without coordination. **(C)** Facial landmark tracking using two high-speed cameras near each animal’s face, showing tracked keypoints spanning eye, brow, mouth/lip, and ear regions. **(D-F)** An example session (MT-MH) showing gaze coordination behaviors. **(D)** Response time and trial success/error as a function of trial order. **(E)** The rate of joint success (‘together’) is significantly higher than *P*(MT) × *P*(MH) (proportion z-test). **(F)** The response times in successfully coordinated trials (‘together’) were shorter than those in trials without coordinated fixations (‘solo’) in both monkeys (Wilcoxon rank-sum test). Boxes, median and quartiles; whiskers, 1.5 times the interquartile range; dots, single trials. **(G)** Across sessions of the MT-MH pair (*n* = 21), the rate of joint success within a session is higher than the independent-behavior prediction (null, MT × MH) and then a rate-matched between-session control (Methods) (two-sided Wilcoxon signed-rank test). **(H)** Across sessions of MT-MH pair (*n* = 21), the response times for coordinated trials were shorter than solo trials (Wilcoxon signed-rank test). The results from the other two pairs are shown in **Fig. S1**. **(I)** Conceptual observation-action framework linking (i) prediction, (ii) evaluation, (iii) prediction error, and (iv) behavioral adaptation in a multi-agent reinforcement learning context. In this framework, facial activity encodes predictive components (self, other, joint) before action. After action execution and reward delivery, agents evaluate outcomes, compute prediction errors, and adjust subsequent behaviors based on prediction errors. Facial dynamics are hypothesized to express outcome prediction and evaluation, as well as prediction errors. * *P* < 0.05; *** *P* < 0.001. Details of statistical analyses are provided in **Table S2**.

If the two monkeys acted independently, the probability of joint success should equal the product of their individual success probabilities, *P*(M1) × *P*(M2), where M1 and M2 signify the paired monkeys. Coordinated behavior, however, predicts an excess of joint outcomes beyond this independent baseline. In an example session (MT-MH; 900 trials), the observed probability of joint fixation was indeed significantly higher than the value predicted from independent choice probabilities (*P*(together) > *P*(M1) × *P*(M2); **Fig. 1D-E**), with joint success rates exceeding the independent expectation by a large margin (proportion z-test, *P* = 2.1 × 10⁻²²). This effect generalized across days and across all three pairs. In the MT-MH pair, joint success exceeded both the independent prediction and a fixation rate-matched between-session control in each of 21 sessions (Wilcoxon signed-rank test, *P* = 9.5 × 10⁻⁷ for both; **Fig. 1G**). The same held in the ML-MH pair (14 sessions; *P* = 1.2 × 10⁻⁴ for both comparisons) and the ML-ME pair (11 sessions; *P* = 0.0020 against the independent prediction and *P* = 0.014 against the between-session control) (**Fig. S1A, C**). These results demonstrate that coordinated outcomes cannot be explained by independent decisions of the two agents but instead reflect mutual prediction between the two interacting animals.

If joint success reflects active coordination rather than coincidental fixations under independent choices, it should also be associated with enhanced preparatory or motivational states. Consistent with this prediction, an example session shows that response times were significantly shorter on coordinated fixations than solo fixations for both monkeys (Wilcoxon rank-sum test; MT: *P* = 0.011; MH: *P* = 6.2 × 10⁻⁸; **Fig. 1F**, an example session). This effect was highly consistent across sessions and monkeys (Wilcoxon signed-rank test; MT-MH, *P* = 9.5 × 10⁻⁷ for MT and 3.1 × 10⁻⁵ for MH; ML-MH, *P* = 1.2 × 10⁻⁴ for ML and 0.0012 for MH; ML-ME, *P* = 0.0020 for ML and 0.0020 for ME; **Fig. 1H** for MT-MH and **Fig. S1B, D** for the other two pairs), indicating that coordination was associated with faster action initiation rather than delayed or accidentally timed responses. Because the size of the reward was not cued and depended on whether the partner also fixated on the same trial, a faster response in anticipation of the larger reward would itself require predicting the partner’s fixation. Importantly, the faster responses were also not explained by the reward of the previous trial, the time in the session or the pupil-indexed arousal of the pair. With these variables as covariates in a regression of the response time, coordinated trials remained faster in all six animals (MT-MH, *P* = 1.6 × 10⁻⁴ for MT and 4.8 × 10⁻⁶ for MH; ML-MH, *P* = 1.2 × 10⁻⁴ for ML and 0.0012 for MH; ML-ME, *P* = 0.0020 for ML and 0.0039 for ME; **Fig. S2D** and **Fig. S1H**), whereas the reward of the previous trial (two drops versus one drop) did not change the response time (*P* = 0.131 to 0.891). Together, these behavioral results provide a robust foundation for examining whether the predictive computations supporting coordination are externally expressed in facial dynamics before action.

### Social coordination is not explained by shared arousal levels

There is a reasonable possibility that the excess of joint successes and the faster coordinated response times may have simply reflected shared arousal levels (periods in which both animals happen to be simultaneously aroused) instead of their active mutual prediction. We provide three lines of evidence against this simple account (**Fig. S2**). First, if coordination were driven by shared arousal, the two animals’ arousal states should be coupled, and especially so during coordination. Using pupil size as an index of arousal, we found that trial-by-trial pupil coupling between MT and MH was weak, although consistent across sessions (mean Spearman *r* = 0.12; Wilcoxon signed-rank test against 0, *P* = 4.8 × 10⁻⁶), and was not enhanced on coordinated relative to solo trials (mean *r* = 0.08 versus 0.10; paired Wilcoxon signed-rank test, *P* = 0.622; **Fig. S2A**). Although higher overall arousal of the pair was associated with a higher probability of coordination (logistic regression of coordination on the pair’s mean pupil, mean slope β = 0.65; Wilcoxon signed-rank test against 0, *P* = 9.5 × 10⁻⁷), the pupil-indexed arousal levels of the two animals were only weakly coupled and showed no coordination-specific synchronization, arguing against shared arousal as the source of coordinated behavior. In the other two pairs, pupil coupling was also weak and was not enhanced on coordinated trials (ML-MH, *r* = 0.04, *P* = 0.268, 14 sessions; ML-ME, *r* = 0.14, *P* = 0.0039, 10 sessions; coordinated versus solo trials, *P* = 0.326 and 0.846; **Fig. S1G**). Second, the shared arousal account does not predict a stable structure in response patterns. MT and MH responded with a consistent temporal asymmetry: MH reliably responded first (MT responded before MH on 26% of the trials; *P* = 2.9 × 10⁻⁶ against 50%; 21 sessions; **Fig. S2B**). Such a stable leader-follower asymmetry^21^ is incompatible with symmetric arousal co-fluctuation. Third, the response times of MT and MH were positively coupled on a trial-by-trial basis (Spearman *r* = 0.06, *P* = 0.0014; **Fig. S2C**), and this coupling exceeded a control in which one series was shifted by 15 trials (*P* = 0.0049). After removing slow within-session trends, it was no longer significant (*r* = 0.01, *P* = 0.082), suggesting that there was a contribution of session-level slow drift shared by the two animals. The other two pairs showed the same asymmetry, whereas in both a weak response-time coupling remained after detrending (ML-MH, *r* = 0.17, *P* = 0.0017; ML-ME, *r* = 0.07, *P* = 0.042; **Fig. S1E, F**). Together, these controls indicate that social coordination in this task is not a by-product of shared arousal between the animals but is accompanied by directionally structured behavioral coupling, consistent with active mutual prediction.

### A predictive coding framework for real-time social coordination

Social coordination requires interacting agents to form internal models that link observations, actions, and outcomes over time. In multi-agent settings, this process extends beyond predicting one’s own behavior to include forecasting a partner’s actions and evaluating joint outcomes ^3^. We formalize this process within a multi-agent reinforcement learning (MARL) framework in which each agent (i) generates predictions about self-related, other-related, and joint behavioral outcomes, (ii) evaluates realized outcomes, (iii) computes prediction errors, and (iv) adapts future behavior accordingly (**Fig. 1I**).

While many of these computations are internal and thus not observable to the agents involved, our central hypothesis is that some of the core computations are nonetheless revealed through subtle yet structured facial dynamics. We further hypothesize that spontaneous facial movements are compositional in nature – that is, predictive variables (i.e., self, other, joint) are encoded by partially separable facial components that can be recombined across different behavioral or task-related phases (i.e., prediction, evaluation, learning) and reused across agents. This framework motivates a hierarchical analysis of facial behavior, progressing from global motion energy to spatially resolved facial regions and also to more interpretable facial action units (AU).

### Coordination in artificial agents requires predicting self and partner actions

To ask which components of prediction coordination involves, and whether coordination needs them (**Fig. 1I**), we used MARL ^21–23^ to train pairs of recurrent agents on the monkeys’ game (**Fig. 2A**; Methods). Each agent maximized only its own reward and had no built-in model of its partner. Each agent also carried two internal states that changed the value of fixating over a session: reward devaluation, which grew with the juice the agent had obtained, and sunk cost, which grew with the fixations that its partner did not reciprocate. Like pairs of monkeys, trained pairs coordinated, fixating together more often than expected from their fixation rates or with the partner’s actions shifted in time (*P* = 0.002, *n* = 10 pairs), whereas untrained pairs did not (*P* = 0.63; **Fig. 2B,C**). Before each action, the hidden state of a trained agent predicted both its own upcoming action (self; decoding accuracy 0.878 ± 0.003) and its partner’s (other; 0.875 ± 0.003; *P* = 0.001 for both against a label-shuffled null), whereas that of an untrained agent predicted neither (*P* = 0.33 and 0.35; **Fig. 2D,F**).

**Figure 2.**
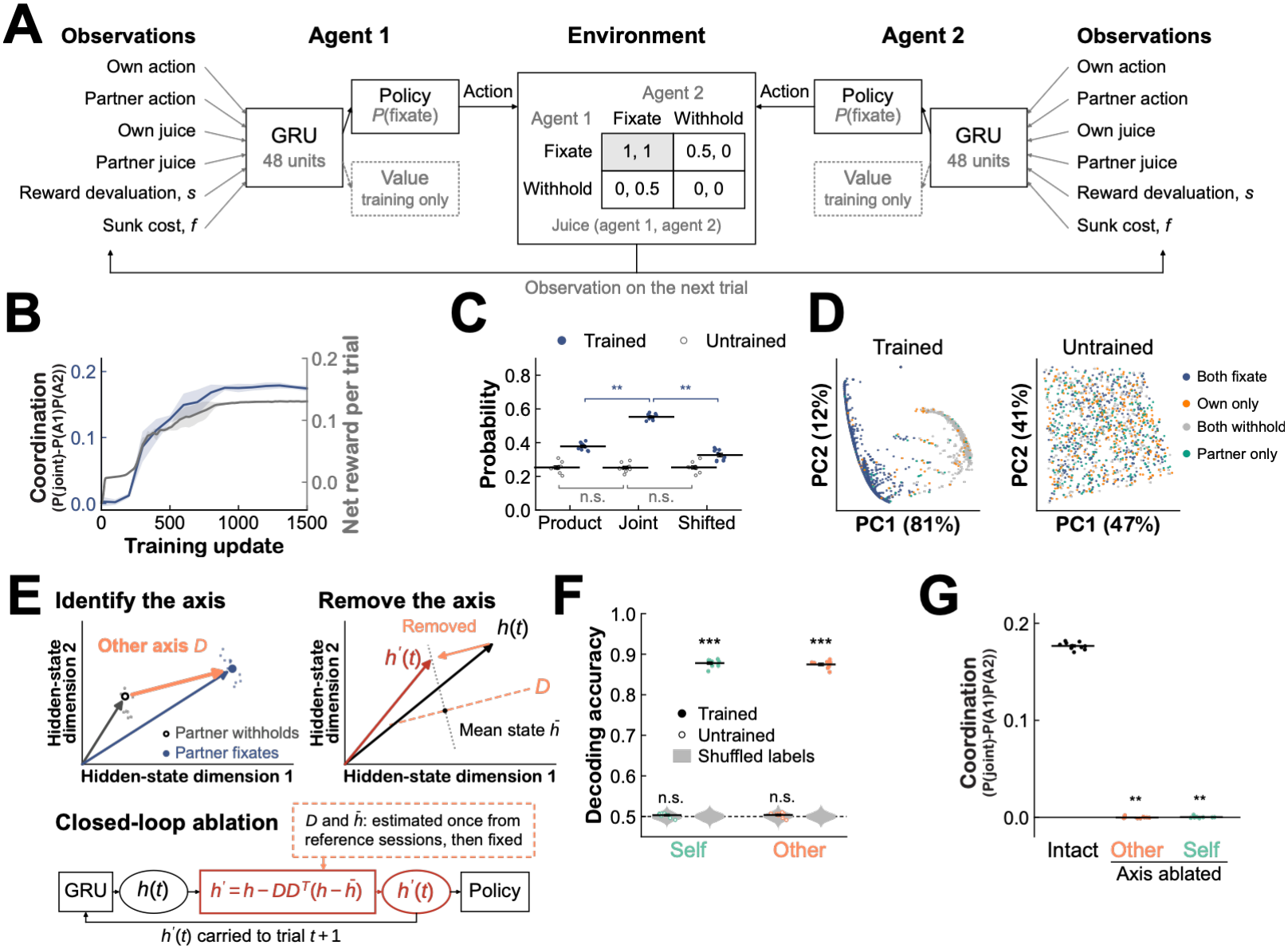
Agents trained with MARL learn to coordinate and require social predictions. **(A)** Each agent is a recurrent network (gated recurrent unit, GRU, 48 units) that receives its own and its partner’s action and juice on the previous trial and two internal states, reward devaluation (*s*) and sunk cost (*f*), and outputs the probability of fixating; each agent maximizes its own net reward under the payoff matrix (Methods). **(B)** Coordination index *C* = *P*(joint) − *P*(*a*₁)*P*(*a*₂) in frozen test sessions at each checkpoint (blue) and net reward per trial in the training batches (gray) over training. Lines and shading, mean ± s.d. over *n* = 10 pairs. **(C)** Probability of joint fixation compared with the product of the two marginal probabilities and with a time-shifted partner (Methods), for trained (filled) and untrained (open) pairs. **(D)** First two principal components of the hidden state *h(t)* of one example agent (1,200 test trials) in a trained and an untrained network; color, joint action of the upcoming trial. The first component captured 0.805 ± 0.005 (trained) and 0.547 ± 0.015 (untrained) of the variances (*n* = 20 agents per group). **(E)** Identification and closed-loop ablation of the prediction axes of the hidden state *h(t)*, the 48-dimensional GRU state before the action of trial *t*. Top, schematic of the hidden states as population activity vectors in two dimensions of the 48-dimensional state space. Left, small symbols, *h(t)* on single reference trials before the partner withheld (gray) or fixated (blue); large symbols and arrows from the origin, the two mean states. The other axis (orange) was the difference between the two mean states, computed within each of the agent’s own actions; the two differences were orthonormalized into a basis *D*. The self axis was defined in the same way from the agent’s own action, within each action of the partner. Right, removal of an axis: the component of *h(t)* along *D* was set to its value in the mean reference state *h̄* (dotted line), giving *h′(t).* Bottom, *D* and *h̄* were estimated once from the reference sessions and then held fixed. In new closed-loop sessions, *h′(t)* = *h(t)* − *DDᵀ*[*h(t)* − *h̄*] was computed directly after every GRU update and passed to the policy and to the GRU update of the next trial. The ablation was applied on every trial in both agents, with all network weights frozen, and one axis was ablated at a time. **(F)** Accuracy of linear support-vector machines that decode the agent’s own upcoming action (self) and its partner’s upcoming action (other) from *h(t)*, in trained (filled) and untrained (open) pairs (Methods). The decoders were trained independently of the axes in **E**. Gray, null distribution of the group mean from 1,000 label shuffles; dashed line, chance. Trained pairs: *P* = 1.0 × 10⁻³ for self and other; untrained pairs: *P* = 0.329 (self) and 0.346 (other); permutation test. **(G)** Coordination index in 30 new closed-loop sessions per pair with intact agents and with the other axis or the self axis ablated. *P* = 0.002 for each ablation against intact; two-sided Wilcoxon signed-rank test. In **F** and **G**, dots are pairs (*n* = 10) and lines show mean ± s.e.m. ** *P* < 0.01; *** *P* < 0.001; n.s., not significant. Details of statistical analyses are provided in **Table S2**.

To test whether these predictions are required for coordination, we removed each one from the hidden state in a closed loop, holding the component of the state along the corresponding axis (the difference between the mean states preceding the two upcoming actions) at its mean on every trial in both agents (**Fig. 2E**). Removing either the self or the other axis abolished coordination: the coordination index *C*, the probability of joint fixation minus the product of the two fixation probabilities, fell from 0.177 ± 0.001 in intact agents to −0.0001 ± 0.0003 without the other axis and 0.0002 ± 0.0003 without the self axis (mean ± s.e.m., *n* = 10 pairs; lower in all 10 pairs; two-sided Wilcoxon signed-rank test, *P* = 0.002 for each ablation; **Fig. 2G**; **Fig. S3A**). The other axis was almost the same direction as the self axis (overlap 0.992 ± 0.002, mean ± s.e.m., *n* = 10 pairs; Methods), so the hidden state carried the two predictions together. To test robustness, we then varied the hyperparameters one at a time (33 settings spanning the training, the network and the reward function; 10 pairs each; Methods). Pairs coordinated in 30 settings. In each of these, the partner’s upcoming action was successfully decoded from the hidden state (accuracy 0.61 to 0.95; permutation test, *P* = 1.0 × 10⁻³ in each setting). Crucially, removing the other axis abolished coordination (*C* ≤ 0.008; two-sided Wilcoxon signed-rank test, *P* = 0.002 in each setting; **Fig. S3B, C**). Across the 34 settings (the reference and the 33 variants), the accuracy of decoding the partner’s action increased with the coordination index (Spearman *ρ* = 0.95, *P* = 1.4 × 10⁻¹⁷; one value per setting, mean over its 10 pairs). These predictions and their role in coordination therefore did not depend on a particular choice of hyperparameters.

### Pre-stimulus facial dynamics encode hierarchical predictions about self, other, and joint outcomes

To test whether facial dynamics reveal predictive computations during social coordination, we recorded facial videos simultaneously from the two monkeys in the MT-MH pair (6 sessions) during the gaze coordination game (**Fig. 1C**). Importantly, we examined spontaneous facial movements from a pre-stimulus time window (250 ms before stimulus onset), during which no task-relevant information was available, allowing us to study internally generated facial movement dynamics associated with upcoming coordination.

Facial activity was first quantified using facial landmark motion energy derived from frame-by-frame changes in labeled keypoint positions (**Fig. 1C**; **Table S1**), providing a model-free measure of facial dynamics (Methods). If monkeys form internal predictions before acting, such states should be detectable in pre-stimulus facial motion prior to any task-relevant information. We first decoded each animal’s own upcoming action (self) and its partner’s (other) from pre-stimulus motion energy with a linear classifier, as we did for the artificial agents (**Fig. 3A**; Methods). In both monkeys, the whole face predicted both actions above chance (MT, *P* = 0.037 for its own and 0.022 for its partner’s action; MH, *P* = 0.0020 and 0.0080; *n* = 6 sessions per monkey; **Fig. 3B**), and this information was carried by the mouth and lip and the facial outline but not by the ears or the eyes (**Fig. S4**).

**Figure 3.**
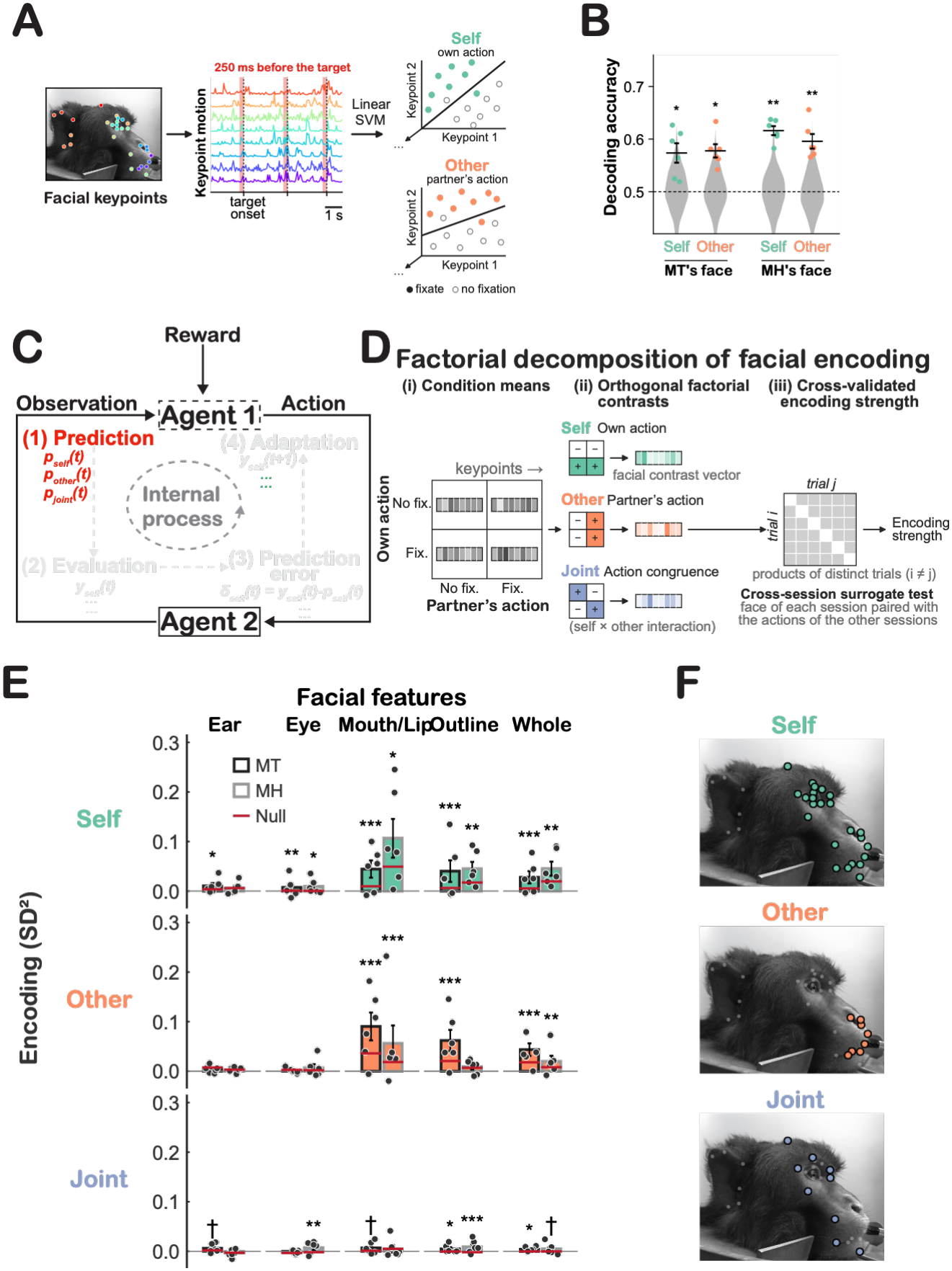
Pre-stimulus anticipatory facial encoding of upcoming actions. **(A)** Decoding of upcoming actions from the face (schematic). The motion energy of the 30 facial keypoints (left; middle, motion of eight keypoints over three trials of one session) in the 250 ms before target onset (red) was used to train linear support-vector machines that classify the upcoming action (fixation or no fixation) of the monkey itself (self) or of its partner (other). Right, illustrations of the two classifiers for two of the 30 keypoints, where each point represents a trial. **(B)** Accuracy of decoding the upcoming action of the face’s owner (self) and of its partner (other) from the motion energy of all keypoints, for MT’s and MH’s faces separately. Dots are sessions (*n* = 6 per monkey), and black lines show mean ± s.e.m. Gray, null distributions of the mean over sessions from 1,000 label permutations; dashed line, chance. * *P* < 0.05; ** *P* < 0.01; permutation tests (MT, *P* = 0.037 for self and 0.022 for other; MH, *P* = 0.002 and 0.008). **(C)** Computational schematic highlighting predictive components (self, other, joint) prior to action. **(D)** Factorial decomposition of facial encoding (multivariate contrast analysis; schematic). (i) The motion energy of the keypoints is averaged over the trials of each combination of the two animals’ upcoming actions (fixation or no fixation). (ii) The means from the four condition are weighted (+ or −) and summed, giving one contrast vector per variable: self, the animal’s own action averaged over its partner’s action; other, the partner’s action averaged over the animal’s own action; joint, their interaction (whether the two actions matched). (iii) Encoding is the squared length of the contrast vector, estimated as the product of the contrast vectors of independent trials, so that it is zero on average when the face does not depend on the actions, and it is tested against a cross-session surrogate null. The strips illustrate keypoint patterns. **(E)** Encoding of each term by the pre-stimulus motion energy of each facial region (ear, eye, mouth/lip, outline, whole face) in both monkeys (cross-validated squared length of the contrast, in squared standard deviations of the z-scored motion energy, SD²; Methods). Bars, mean ± s.e.m. across sessions; dots, sessions; red lines, mean of the cross-session surrogate null. † *P* < 0.1; * *P* < 0.05; ** *P* < 0.01; *** *P* < 0.001; one-sided cross-session surrogate test, in which each session’s face was paired with the action sequences of the other five sessions (*n* = 6 sessions per monkey). **(F)** Facial regions in which encoding exceeded the surrogate null (*P* < 0.1) in both monkeys. Details of statistical analyses are provided in **Table S2**.

Across the 21 sessions of the MT-MH pair, the monkeys looked at each other’s eye region mostly at the start of the 1.5-s pre-fixation period (before the stimulus onset), and more often before trials in which both would fixate (1.5 to 1 s before target onset; MT, 0.27 versus 0.10 of the time before trials in which both or neither fixated; MH, 0.20 versus 0.11; Wilcoxon signed-rank test, Holm-corrected *P* = 1.7 × 10⁻⁵ and 2.5 × 10⁻⁴; **Fig. S5A-C**). In the last 250 ms before target onset, each monkey looked at its partner’s eye region for less than 10% of the time (MT, 0.07; MH, 0.09). For MH this fraction did not differ between the four classes of upcoming actions (Friedman test, *P* = 0.093), whereas MT looked at MH slightly more often before trials in which both fixated than before trials in which neither fixated (0.097 versus 0.051; Friedman test, *P* = 0.0038; Holm-corrected *P* = 0.0060; **Fig. S5D**). To test whether this gaze could account for the facial signals, we repeated the decoding of the upcoming actions (Fig. 3B) without the trials on which either monkey looked at its partner’s eye region in the same window of the facial analyses (24-35% of the trials per session). Decoding from the whole face was unchanged (MT, 0.58 for its own and 0.58 for its partner’s action, permutation test, *P* = 0.023 and 0.019; MH, 0.62 and 0.60, *P* = 1.0 × 10⁻³ and 0.0080; all trials versus trials without social gaze, *P* = 1 and 0.563 in MT and 0.563 and 0.563 in MH; **Fig. S5F**), so the facial signals were unlikely related to gaze directed at the partner. In the ML-MH and ML-ME pairs, social gaze in the last 250 ms before target onset did not differ between the four classes of upcoming actions in either monkey of each pair (Friedman test; ML-MH, *P* = 0.656 for ML and 0.502 for MH; ML-ME, *P* = 0.229 for ML and 0.356 for ME), and, unlike in the MT-MH pair, social gaze 1.5 to 1 s before target onset was not consistently higher before trials in which both monkeys fixated (**Fig. S6**). Social gaze also did not strengthen the association between the two monkeys’ actions (**Fig. S5E**; **Fig. S6D, H**).

Importantly, the observed facial movements were also not caused by stereotyped facial displays such as lip-smacks or open-mouth threats: in 4,449 trials per monkey, none of the 81 candidate events detected before trial onset was confirmed as a facial expression display based on one human reviewer (upper 95% confidence bound, 0.083% of trials; **Fig. S7**). Such an absence of facial expression displays is common when pairs of monkeys facing one another were head-restrained with juice tubes in their mouths, consistent with prior work using a different face-to-face paradigm ^24^. Thus, the predictive facial signals reflected internal states rather than gaze directed at the partner or overt facial displays.

However, because coordination aligned the two animals’ actions, a face that predicts its own action also predicts the partner’s action, and thus decoding alone cannot tell whether these are two distinct predictions. We therefore tested whether facial motion energy carried separable information about (i) the agent’s own upcoming action, (ii) the partner’s upcoming action, and (iii) whether the two upcoming actions matched (joint; **Fig. 3C**). Specifically, we used a factorial decomposition of facial encoding (multivariate contrast analysis; **Fig. 3D**). We compared the facial motion between the four combinations of the two animals’ upcoming actions with three orthogonal contrasts: the animal’s own action averaged over its partner’s action (self), the partner’s action averaged over the animal’s own action (other), and their interaction, that is, whether the two actions matched (joint; Methods). Because the other term was measured at fixed levels of the animal’s own action, it cannot arise from the correlation between the two animals’ actions. Pre-stimulus motion of the whole face encoded the self and other terms in both monkeys (cross-session surrogate test; MT, *P* = 6.4 × 10⁻⁵ for each, the smallest *P* value possible with this test; MH, *P* = 0.0085 and 0.0036) and the joint term in MT (*P* = 0.019; MH, *P* = 0.057) (**Fig. 3E, F**).

Notably, these predictive signals were distributed across the face. When motion energy was decomposed by facial region, the regions that carried each variable were largely the same in the two monkeys: the animal’s own upcoming action was encoded by the eye (*P* = 0.0061 and 0.042, MT and MH), the mouth and lip (*P* = 6.4 × 10^−5^ and 0.012) and the facial outline (*P* = 6.4 × 10^−5^ and 0.0099), the partner’s upcoming action by the mouth and lip (*P* = 6.4 × 10^−5^ and 7.0 × 10^−4^), and the joint term by the facial outline (*P* = 0.017 and 6.4 × 10^−5^). The ears carried only the self term in MT (*P* = 0.037) and none of the terms in MH (**Fig. 3E, F**). The eye region, which did not support decoding of the upcoming actions (**Fig. S4**), nevertheless carried the self term in the contrast analysis, which measures the difference between the condition means directly rather than through the accuracy of a classifier and is therefore more sensitive to small differences. Together, these results suggest that spontaneous facial dynamics provide a structured readout of predictive variables related to the self, other, and joint outcomes before action selection.

### Facial components are reused to encode outcome evaluation and prediction errors

After coordinating an action with a conspecific, agents may evaluate outcomes to update their future expectations (**Fig. 1I**). We tested whether facial dynamics following feedback (reward outcome defined by the payoff matrix in **Fig. 1B**) encoded self, other, and joint outcomes (**Fig. 4A**). With the same multivariate contrast analysis, applied to the facial motion before the next trial and to the outcomes of the trial, the whole face encoded the self and the partner’s outcomes in both monkeys (MT, *P* = 6.4 × 10⁻⁵ and 0.0074; MH, *P* = 0.0016 and 7.7 × 10⁻⁴) and the joint outcome in MT (*P* = 6.4 × 10⁻⁵; MH, *P*= 0.097) (**Fig. 4B**). In both monkeys, the self outcome was encoded by the mouth and lip (MT, *P* = 6.4 × 10⁻⁵; MH, *P* = 0.0028) and the facial outline (*P* = 6.4 × 10⁻⁵ and 5.1 × 10⁻⁴), and the partner’s outcome by the mouth and lip (*P* = 0.0058 and 1.3 × 10⁻⁴); the joint outcome was encoded by the mouth and lip and the outline in MT only (*P* = 6.4 × 10⁻⁵ for each) (**Fig. 4B, C**).

**Figure 4.**
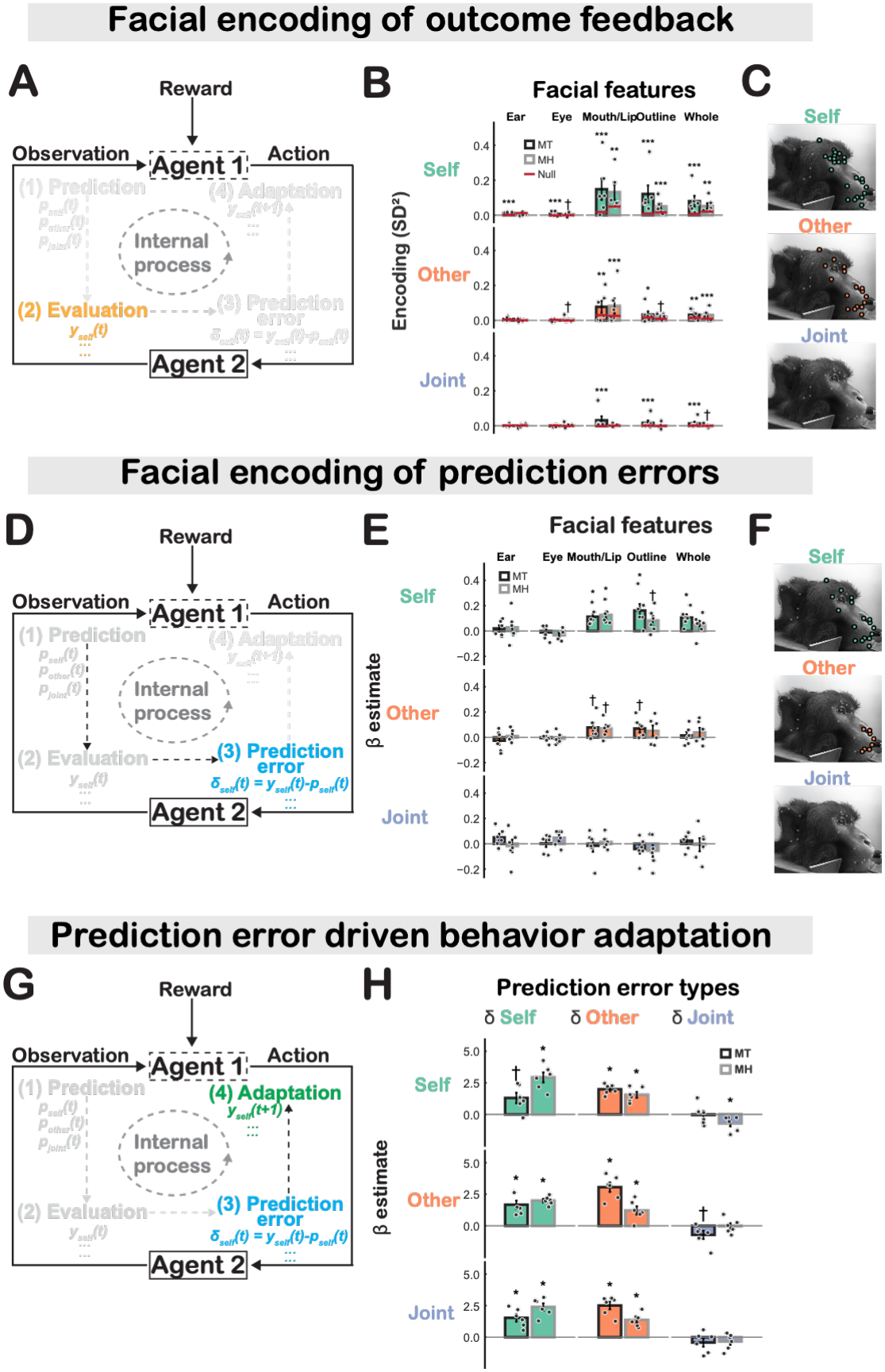
Facial encoding of outcome feedback, prediction errors, and adaptive behavioral updating. **(A)** Conceptual framework illustrating how facial activity reflects internal computations during outcome processing in a multi-agent reinforcement learning context. **(B)** Encoding of outcome feedback (multivariate contrast analysis as in Fig. 3D, E, with the conditions defined by the outcomes of the trial) across facial regions (ear, eye, mouth/lip, outline, and whole face) for self-, other-, and joint outcomes. In **B**, **E** and **H**, bars show mean ± s.e.m. across sessions for each monkey and dots show single sessions. Facial motion was measured in the pre-stimulus window of the trial that followed the feedback. **(C)** Facial regions in which encoding exceeded the surrogate null (*P* < 0.1) in both monkeys. **(D)** Conceptual schematic highlighting prediction error computation following outcome evaluation, defined as the discrepancy between expected and observed outcomes. Facial activity is hypothesized to encode signed prediction errors that drive learning and adaptation. **(E)** Facial encoding of prediction errors across facial regions for self-, other-, and joint-related outcomes. Standardized regression coefficients (change in motion energy, in standard deviations, per standard deviation of the prediction error; mean ± s.e.m. across sessions) reveal distinct, outcome-specific prediction error signals distributed across facial regions, with consistent patterns across monkeys. **(F)** Facial regions in which the weight of the prediction error differed from zero (*P* < 0.1) in both monkeys. **(G)** Conceptual framework linking facially encoded prediction errors to behavioral adaptation on subsequent trials. Prediction error signals update internal states, biasing future action selection. **(H)** Behavioral adaptation, quantified as the logistic regression weights (change in the log-odds of success per unit prediction error) of the prediction errors of trial *t* on the self, other, and joint outcomes of trial *t* + 1. Positive weights indicate that larger facially derived prediction errors are followed by a higher probability of success. In B, red lines show the mean of the cross-session surrogate null; † *P* < 0.1; * *P* < 0.05; ** *P* < 0.01; *** *P* < 0.001; one-sided cross-session surrogate test. In E and H, † *P* < 0.1; * *P* < 0.05; two-sided Wilcoxon signed-rank test against 0. *n* = 6 sessions per monkey. Details of statistical analyses are provided in **Table S2**.

Moreover, in reinforcement learning frameworks, learning is driven by prediction errors – the mismatch between expected and observed outcomes. We found that the change in pre-stimulus facial motion from one trial to the next varied with the signed prediction errors of the trial (**Fig. 4D-F**; Methods). These signals were carried by the mouth and lip region and the facial outline. These were mainly associated with the self prediction error in the mouth and lip region in both MT and MH and the outline and the whole face in MT (*P* = 0.031 for each, the smallest *P* value possible with six sessions). By contrast, the eye and ear regions carried none. Critically, trial-by-trial variation in these facial prediction errors also predicted what happened on the next trial (**Fig. 4G-H**). When the outcome of a trial was better than predicted for the subject monkey or for its partner (a larger self or other prediction error), the next trial was more likely to be successful for the subject, its partner and the pair. Each of these weights was positive in all six sessions for both monkeys (*P* = 0.031, the smallest *P* value possible with six sessions), except the weight of MT’s self prediction error on MT’s own next success, which was positive in five of six sessions (*P* = 0.063). A larger joint prediction error was instead followed by a lower probability of MH’s success (in the model of MH’s face, *P* = 0.031; in that of MT’s face, *P* = 0.063). These relationships are consistent with the use of the facial prediction errors in adjusting behavior. Given that distributed facial regions encoded both evaluative and learning-related signals across task phases, our results support that overlapping facial components were reused for distinctive processes during social coordination.

### A shared cross-agent facial communication subspace supports social coordination

If facial movement dynamics embody core components related to agents’ internal state dynamics for upcoming social coordination, there may be shared facial dynamics between interacting agents prior to their joint behaviors. We therefore tested whether facial dynamics from one monkey predicted the partner’s future gaze behavior and whether the two facial activity time series shared a low-dimensional correlated subspace (**Fig. 5A**). Decoding analyses using raw keypoint positions showed that facial dynamics predicted coordinated behavior both within and across agents (**Fig. 5B-C**), with performance exceeding chance and shuffled null distributions (accuracy 0.41 to 0.47 against a chance level of 0.33; *P* = 0.0040, 0.001, 0.0020 and 0.001 for MT→MT, MH→MH, MT→MH and MH→MT).

**Figure 5.**
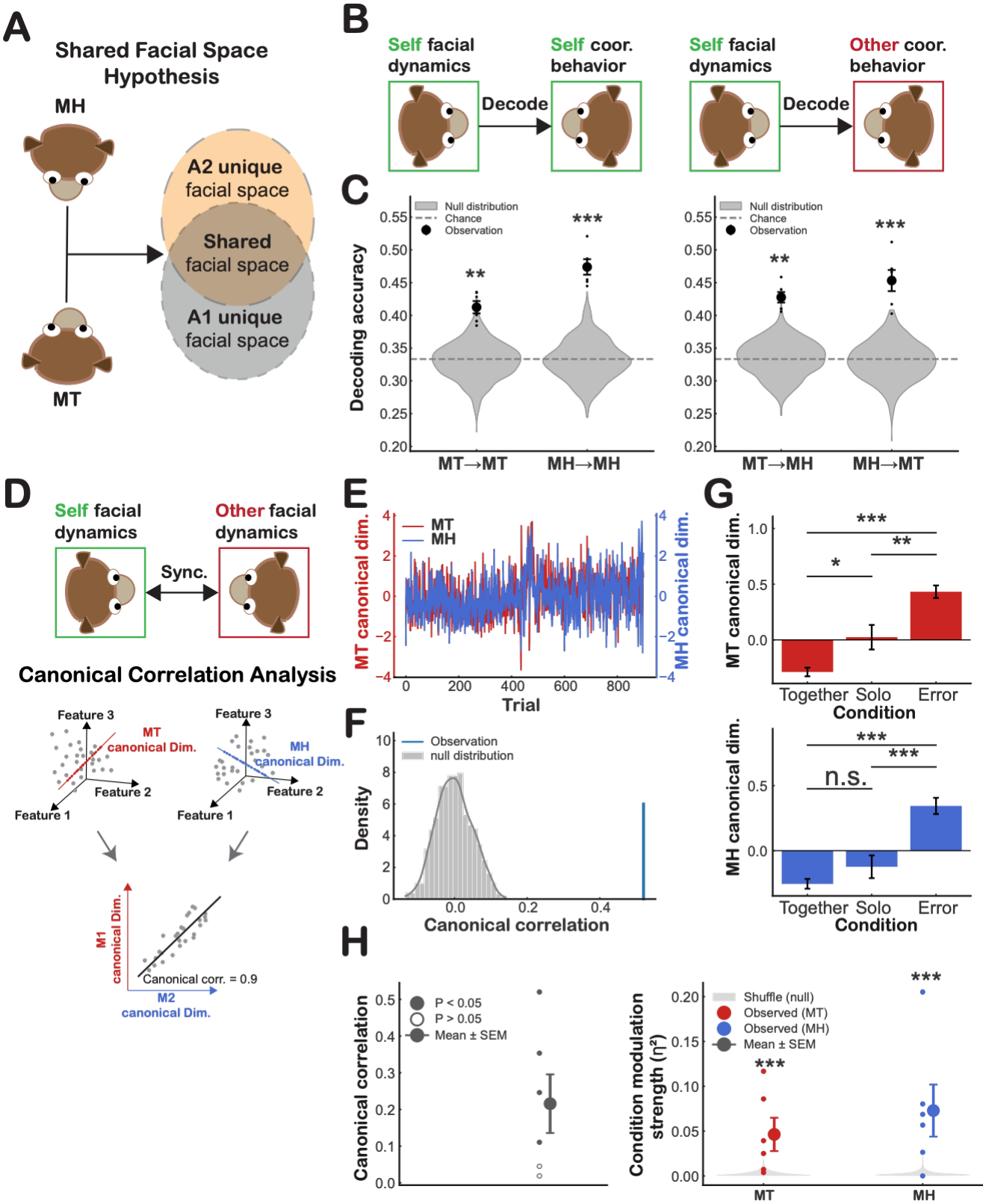
A shared cross-agent facial communication subspace supports social coordination. **(A)** Schematic of the shared facial space hypothesis. Each agent’s facial dynamics comprise agent-specific components and a shared facial subspace that supports cross-agent communication during social interaction. **(B)** Decoding framework for testing cross-agent predictability. Facial dynamics from one agent were used to decode either its own coordinated behavior (self-decoding) or the partner’s coordinated behavior (cross-agent decoding). **(C)** Decoding accuracy distributions for within-monkey (MT→MT, MH→MH) and cross-monkey (MT→MH, MH→MT) prediction of the behavioral state (MT-MH pair, *n* = 6 sessions). Observed decoding accuracy exceeded shuffled null distributions and chance levels (permutation test; *P* = 0.004 for MT→MT, *P* = 0.002 for MT→MH, and *P* = 0.001 for MH→MH and MH→MT), indicating reliable facial-to-behavior predictability both within and across agents. **(D)** Conceptual illustration of synchronized facial dynamics between agents and the canonical correlation analysis (CCA) used to identify maximally correlated facial dimensions across agents. **(E-G)** An example session indicates the synchronized facial dynamics between agents. **(E)** Time courses of the first canonical facial dimensions for each monkey across trials, demonstrating strong trial-by-trial covariation in shared facial activity. **(F)** Distribution of canonical correlations compared with a shuffled null distribution. Observed correlations was well outside the null, confirming the presence of a statistically significant shared facial subspace. **(G)** Values of the canonical dimension of each monkey on trials in which both monkeys succeeded (together), only one monkey succeeded (solo), or that monkey failed (error). Group differences were assessed using a one-way ANOVA followed by Tukey’s HSD post hoc tests for multiple comparisons. n.s., not significant; * *P* < 0.05; ** *P* < 0.01; *** *P* < 0.001. **(H)** Summary statistics of canonical correlation strength and condition modulation. Left: mean canonical correlation across sessions (± s.e.m.). Right: modulation of the shared facial dimension by behavioral condition (η²) against an outcome-shuffled null. Each point indicates one session. Details of statistical analyses are provided in **Table S2**.

We found a robust shared low-dimensional facial component whose activity covaried across agents on a trial-by-trial basis (**Fig. 5D-F**). The cross-validated canonical correlation exceeded the trial-shuffled null in 4 of 6 sessions (mean 0.22, range 0.02 to 0.52; *P* = 0.031 across sessions; **Fig. 5H**); the session shown in **Fig. 5E-G** is the session with the highest correlation (0.52). The canonical values differed between coordinated, solo, and error trials in both monkeys (one-way ANOVA in the example session, *P* = 6.6 × 10⁻²⁵ in MT and 5.0 × 10⁻¹⁷ in MH; η² above the outcome-shuffled null across sessions, *P* = 0.001 for each monkey). These findings indicate that facial dynamics include shared and structured components that align across agents for successful coordination.

### Facial action units reveal a low-dimensional organization of facial dynamics

To obtain an interpretable description of facial movement activity, we derived a set of continuous facial action units (AUs) from keypoint geometry, following the established macaque AU framework ^17^ with the further addition of ear movements ^25^ (**Fig. 6A**; Methods). AUs were calculated within the same pre-stimulus baseline period.

**Figure 6.**
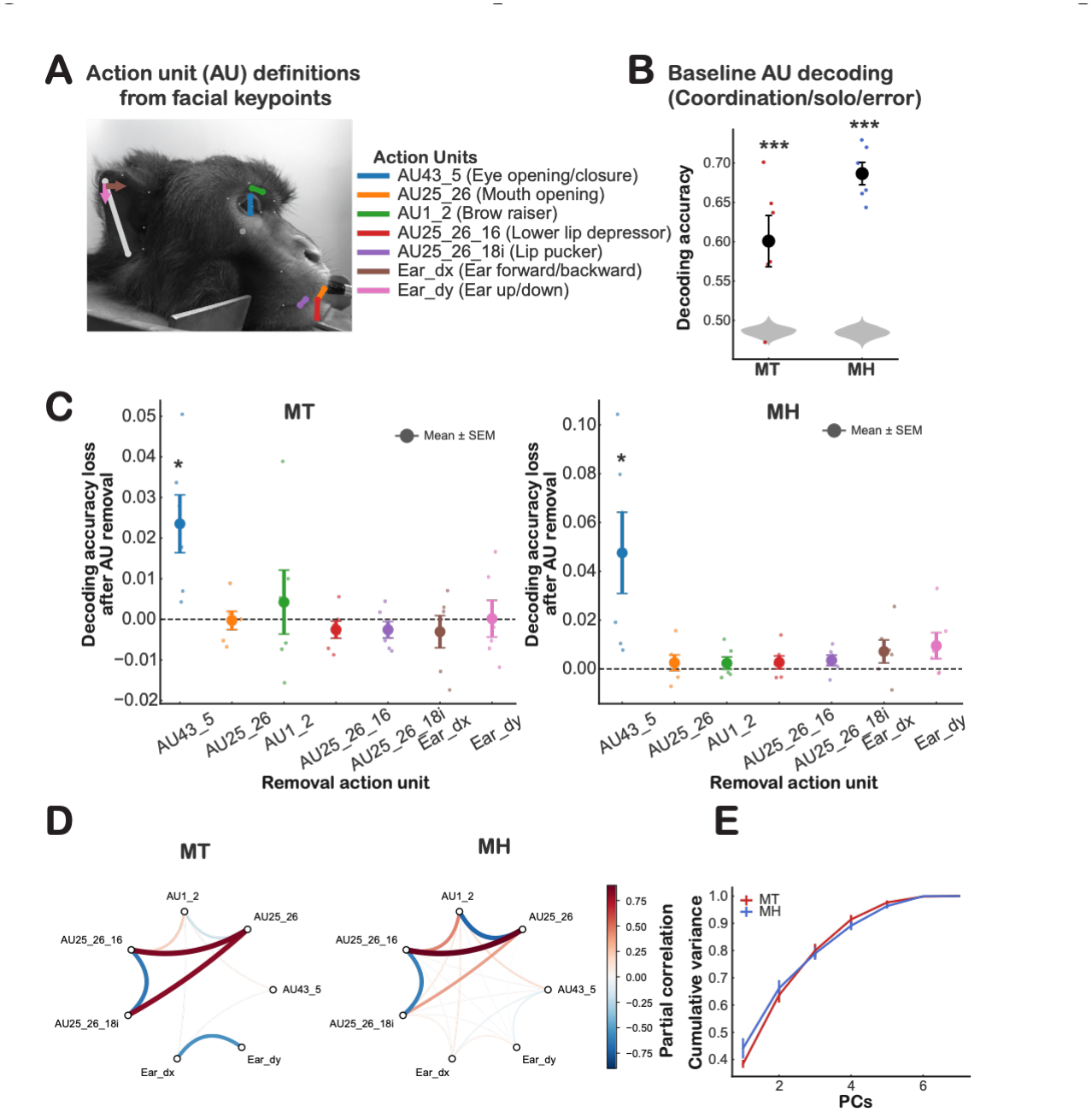
Facial action units predict social coordination. **(A)** Definition of the seven key facial action units (AUs) derived from facial keypoints ^17^, with the addition of ear movement AUs. **(B)** Decoding accuracy of behavioral outcomes from baseline AU activity, shown separately for each monkey. Dots, sessions; black, mean ± s.e.m.; gray, null distributions of the mean over sessions from 1,000 label permutations (*** *P* ≤ 0.001). **(C)** AU-level ablation analysis showing changes in decoding accuracy after removal of individual AUs (mean ± s.e.m. across sessions). * *P* < 0.05; one-sided Wilcoxon signed-rank test against 0 (*n* = 6 sessions per monkey). **(D)** Chord diagrams depicting AU-AU partial correlations for each monkey (median across sessions; color and line width, sign and strength of the correlation). **(E)** Cumulative explained variance from PCA of AU activity, averaged across sessions (mean ± s.e.m. across sessions). Details of statistical analyses are provided in **Table S2**.

Similar to the keypoint-based analysis, pre-stimulus AU activity robustly predicted coordination outcomes above chance in both monkeys (accuracy 0.60 in MT and 0.69 in MH, against 0.49 for the label-permuted nulls; *P* = 0.001 for each; **Fig. 6B**). Notably, AU-level ablation showed that removing any single AU caused only modest reductions in decoding accuracy, indicating that predictive information was again distributed across facial AUs and not localized to a single feature (**Fig. 6C**). Of these AUs, the eye opening/closure movements contributed more than the others, indicating differential but not exclusive importance of this AU feature.

While predictive information was distributed across facial AUs overall, there were clear structural organizations. Structured dependencies were found among AUs, particularly among mouth– and brow-related units, which were conserved in both monkeys (**Fig. 6D**). Furthermore, AU activity occupied a low-dimensional space, with the first few principal components explaining the majority of variance (e.g., explained variance > 80% with 4 principal components; **Fig. 6E**), suggesting that the predictive facial activity is organized into a few coordinated patterns of movement and not in independent AUs.

## Discussion

Social interaction requires individuals to anticipate others’ actions, evaluate shared outcomes, and update expectations over time ^26,27^. Our research reveals that predictive computations supporting adaptive behaviors between two coordinating agents are embodied in spontaneous facial movement dynamics prior to any action. Facial movements signaled predictive variables related to one’s own upcoming action, the partner’s action, and joint outcomes before overt behavior occurs during social interaction (**Fig. 3**). Following feedback, facial dynamics were associated with outcome evaluation and prediction errors whose trial-by-trial variability predicted subsequent behavioral adjustments (**Fig. 4**). Moreover, facial activity was partially aligned across interacting agents such that facial dynamics from one monkey predicted the partner’s coordinated behavior with shared low-dimensional components that covaried across individuals (**Figs. 5-6**). Notably, none of the facial activity examined was related to stereotypical facial expressions (**Fig. S7**), favoring the interpretation that this activity is associated with internal states underlying prediction and learning rather than affective processing. Overall, these findings indicate that spontaneously occurring facial movements during ongoing social interaction can provide a continuous behavioral readout of predictive and learning-related processes that unfold in real time.

During social coordination, facial activity from one monkey predicted the partner’s coordinated behavior, and low-dimensional components of facial dynamics were shared across agents. Similar alignment has been observed in neural activity across interacting brains, suggesting that coordinated behavior can emerge from coupled internal states between individuals ^28–31^. Importantly, the presence of shared social alignment in facial behavior suggests that predictive states may become externally observable through subtle motor cues ^32^. In primates, the motor system embodies social information. For example, mirror neurons in the premotor cortex represent both one’s own and others’ actions ^33^, and some premotor neurons encode similar motor acts differently in social and nonsocial contexts ^34^. Because facial movements are visible to social partners, these signals, regardless of whether they are intentionally directed to partners or not, could contribute to synchronizing expectations and actions during cooperative or coordinated behavior.

The coordinating MARL agents indicated which of these computations coordination requires. Recurrent networks trained by reinforcement learning have been used as models of the computations of the prefrontal cortex ^35^, and artificial agents can learn to predict the behavior of other agents ^36^. Although our agents were given no model of their partner, their hidden states came to predict the partner’s upcoming action along with their own, and ablating these predictions abolished coordination (**Fig. 2F, G; Fig. S3**). In these agents, the prediction was therefore part of the mechanism of coordination and not a by-product. We speculate that, as proposed in our framework (**Fig. 1I**), the prediction of the upcoming actions is closely linked to facial dynamics. In the artificial agents, the prediction was learned from the history of actions and outcomes, with no face and no signal exchanged within a trial. In the monkeys, the same prediction was expressed in facial movements before the action. Spontaneous movements of the whole face carried the predictions of both one’s and partner’s actions in each animal (**Fig. 3B, E**), whereas the signals of outcome evaluation and prediction error had idiosyncratic facial regions in the two animals (**Fig. 4**). In the MARL agents, the prediction signals occupied largely the same axis of the hidden state, so the partner’s action was predicted together with the agent’s own. This is expected in a coordination game, in which an agent should fixate when it expects its partner to fixate. The prediction of the partner’s upcoming action parallels neurons that encode a partner’s upcoming decision in the anterior cingulate cortex during a Prisoner’s Dilemma game ^37^ and in the amygdala during observational learning ^38^. In the Prisoner’s Dilemma study, cooperation declined when the animals could not see each other ^37^, which suggests that animals also use signals from the partner that our MARL agents lack, such as the facial movements described here. The model predicts that the prediction of the partner’s action is aligned with the prediction of the animal’s own action in such populations.

Our study supports that facial behavior functions as an embodied dynamical signaling system that can influence social prediction during real-time social interaction. Classical work emphasized partner-directed facial expressions as discrete signals communicating emotional states ^39^. More recent studies, however, suggest that facial behavior can be understood as a continuous and coordinated system in which multiple facial features dynamically evolve to convey socially relevant information ^20^. Consistent with this perspective, predictive information in our data was distributed across several facial regions rather than localized to a single facial feature, with different facial features conveying information about one’s own behavior, partner’s behavior, and joint behavior.

Overall, the current findings align with emerging work showing that subtle facial and bodily movements can encode latent internal variables such as emotional states, arousal, and cognitive expectations ^12,13,18,40,41^. Our study extends this framework to social interaction by demonstrating that spontaneous facial movements embody predictive variables related not only to the internal states of oneself but also those related to the anticipated behavior of social partners. Our findings also complement recent work showing that facial cues influence expectations about upcoming conversational responses and social outcomes, and combinations of facial signals can alter how communicative intent is interpreted ^42,43^. Emerging evidence suggests that facial dynamics are involved in a bidirectional process during social interaction, whereby internal predictive states shape facial dynamics, and vice versa. Facial signals themselves can provide information that can influence a partner’s expectations and responses, contributing to a closed-loop processing between interacting agents. In this view, facial dynamics may serve not only as a readout of internal predictive processes but also as an integral channel through which predictive information is transmitted between interacting agents.

## Data and Code Availability

Behavioral data presented in this paper and the analysis codes will be available through https://github.com/changlabneuro/primate_facial_coordination upon acceptance of the manuscript.

## Acknowledgments

We are extremely grateful to Nicholas A. Fagan, Melodi Inceboz, and Amrita Nair for their general research support and for providing helpful feedback on this work. This work was supported by the National Institute of Mental Health (R01 MH128190 to S.W.C.C) and the National Institute on Drug Abuse (BRAIN Initiative U01 DA063534 to S.W.C.C. and S.S.).

## Author contributions

G.Q., S.B., S.W.C.C. conceptualized the study, G.Q. and S.B. collected the data, G.Q. developed the analysis pipeline and analyzed the data, and G.Q. and S.W.C.C. wrote the original manuscript. G.Q. generated the multi-agent reinforcement learning models, and G.Q., A.J., S.S., and S.W.C.C. evaluated them. All authors contributed to reviewing and editing the manuscript.

## Methods

### Experimental Procedures

#### Animals

Four rhesus macaques (*Macaca mulatta*) participated in this study, including three adult males and one adult female. Two adult male macaques, MT (male, age 14 years, weight 15 kg) and ML (male, 15 years, 16 kg), served as M1, and two adult macaques, MH (male; 14 years old; 9 kg) and ME (female; 14 years old; 12 kg), served as M2. These animals formed three social dyads in the social gaze coordination game. In these dyads, MT was paired with MH, and ML was paired with both ME and MH (M1-M2: MT-MH, ML-ME, ML-MH). The M1 and M2 labels are relative within each dyad and used only to distinguish the two animals in a pair. Simultaneous facial video recordings from the two monkeys in the MT-MH dyad provided the facial activity data. All monkeys were unrelated and maintained on a 12-hr light/dark cycle with unrestricted food access and controlled fluid access during testing. Procedures adhered to NIH guidelines and were approved by the Yale Institutional Animal Care and Use Committee and in compliance with the National Institutes of Health Guide for the Care and Use of Laboratory Animals.

#### Behavioral task procedures

Monkeys performed the social gaze coordination game designed to examine how two interacting animals coordinate gaze behavior to obtain rewards guided by a payoff matrix (**Fig. 1A**). During experimental sessions, two monkeys were head-restrained and seated face-to-face in primate chairs, allowing direct visual interaction between the animals (**Fig. 1C**). Each monkey viewed a behavioral display positioned 50 cm in front of the animal. The experimental arrangement (lowered monitors) allowed both monkeys to see each other’s entire face while simultaneously viewing the monitor. Each trial consisted of three sequential phases: pre-fixation, sample and decision, and feedback and reward.

Trials began with a pre-fixation period (1.5 s) during which no task-relevant stimulus was presented. This period served as a baseline interval before the appearance of the fixation target. Following this period, the task entered the sample and decision phase (1.5 s for both monkeys). During this phase, a fixation cross appeared at the center of the display, subtending approximately 6° of visual angle. Monkeys were required to orient their gaze toward the fixation cross and maintain the fixations for 0.2 s (both monkeys). Successful fixation was determined using a tolerance window of 4° visual angle centered on the fixation target.

After the decision phase, the task proceeded to the feedback and reward phase (1 s). Reward amounts depended on the fixation behavior of both animals according to the payoff matrix (**Fig. 1B**). If only one monkey fixated on the cross, the animal received a single reward consisting of one drop of juice. If both monkeys simultaneously fixated on the cross within the same decision phase, each animal received two drops of juice, corresponding to the single reward plus an additional reward. This condition was defined as a successfully coordinated trial. The next trial then began with the pre-fixation period.

Each pair performed one session per day, divided into blocks, most often of 50 or 100 trials. The three pairs completed 21 (MT-MH), 14 (ML-MH) and 11 (ML-ME) sessions, with 6-26 blocks and 329-1,629 trials per session. Facial dynamics were analyzed in six sessions of the MT-MH pair (564-1,030 trials per session).

#### Behavioral monitoring

Eye position was continuously monitored from both monkeys using EyeLink 1000 infrared eye-tracking cameras (SR Research). Before each recording session, eye position signals were calibrated using a standard five-point screen calibration. Experimental control and eye-tracking acquisition were implemented using Psychtoolbox ^44,45^ and the EyeLink toolbox ^46^ in MATLAB (MathWorks).

Facial movements were captured using two monochrome cameras (FLIR Blackfly S BFS-U3-13Y3M-C) equipped with 6 mm fixed focal length lenses (UC Series). Each camera was positioned approximately 15 cm from the lateral side of a monkey’s face and oriented at approximately 90° relative to the facial plane, providing a lateral view of facial movements. Videos were captured at 18 Hz and synchronized to the behavioral acquisition system via a hardware trigger (GPIO; 6--pin Hirose cable), which provided frame-by-frame digital timestamps for alignment between video frames and behavioral events. For the MT-MH dyad, facial movements of both animals were simultaneously recorded during task performance for subsequent facial movement analyses.

#### Facial keypoint extraction

Markerless facial tracking was performed using DeepLabCut ^16^. Because the facial geometry and appearance differed between subjects, separate models were trained for each monkey (MT and MH). For each subject, 200 frames were manually annotated to train the model. These frames were sampled from the videos of 10 blocks, with 20 frames labeled per video to capture a wide range of facial configurations across the behavioral session. Each video corresponded to a single block.

In total, 31 keypoints were labeled. Thirty points corresponded to facial anatomical landmarks covering the head outline, ear structure, brow, eyes, nostrils, lips, and chin. To dissociate mouth movements from interactions with the juice delivery tube, an additional landmark marking the top of the tube was included during labeling (**Table S1**). This tube landmark was excluded from all subsequent analyses, leaving 30 facial landmarks used for behavioral analyses.

DeepLabCut projects were configured with a ResNet-50 backbone network and the default data augmentation pipeline. For each subject, 95% of labeled frames were used for training, and 5% for testing, and networks were trained for 100,000 iterations. The resulting models achieved training errors of 4.7-5.4 pixels and test errors of 5.2-5.3 pixels. The trained subject-specific networks were then applied to all videos recorded from that subject to extract continuous facial keypoint trajectories.

#### Alignment, per-trial summarization of facial signals, and pre-stimulus facial dynamics

Video signals were synchronized to the behavioral task through the hardware frame triggers (see *Behavioral monitoring*). For each trial, facial landmark positions and pupil size were summarized within a 250-ms window immediately preceding stimulus onset: all video frames whose timestamps fell in the interval [*t* − 0.25 s, *t*), where *t* is the stimulus-onset time, were selected (approximately four to five frames at the 18-Hz acquisition rate). Within each session, landmark coordinates or pupil values that exceeded the session mean by more than 3 s.d. were treated as tracking artifacts, set to missing, and linearly interpolated across frames. The per-trial value of each landmark coordinate (*x* and *y*) and of pupil size was then taken as the median across the selected frames, yielding one value per landmark coordinate and one pupil value per trial. Outcome-related analyses used the same window of the next trial, which followed the reward of the current trial. Facial motion energy was derived from the frame-to-frame Euclidean displacement of each landmark (see Facial motion energy quantification) and summarized per trial within the same window. All subsequent facial analyses operated on these per-trial, median-summarized values. We focused on analyzing the pre-stimulus time window (250 ms before stimulus onset) to examine spontaneous facial dynamics with no task-relevant information.

### Data Analysis

#### Behavioral coordination and response times

To determine whether coordinated gaze fixations indexed active mutual prediction rather than the coincidental co-occurrence of two independent decisions, we compared the observed rate of jointly successful (‘together’) trials with the rate expected under independent decision-making. For each session, we computed each monkey’s marginal success probability, *P*(M1) and *P*(M2), as the fraction of trials on which that animal successfully gazed at the target, and defined the independence prediction as their product, *P*(M1) × *P*(M2). A trial was classified as coordinated when both animals fixated successfully on the same trial, as ‘solo’ when only one animal succeeded, and as an error when neither succeeded. For individual sessions, the observed number of coordinated trials was tested against the independence prediction using a two-sided proportion z-test. Across sessions, observed coordinated success rates were compared with the corresponding independence predictions and with a between-session control using two-sided Wilcoxon signed-rank tests, separately for each pair. The between-session control estimates the rate of joint success expected from two animals that perform the task at the same rates but not together. For each session *j*, the trial sequence of M2 in session *j* was paired trial by trial with the sequences of M1 from the three other sessions of the pair with the closest M1 success rate, and the sequence of M1 in session *j* with the sequences of M2 from the three other sessions with the closest M2 success rate (each pairing truncated to the shorter sequence); the control value of session *j* is the mean joint-success rate over these six pairings.

Response time was measured as the latency from the fixation target onset to successful gaze acquisition, and was z-scored within each monkey and session to remove session-level differences in overall response speed. For each animal, response times on coordinated trials were compared with response times on solo trials, first within sessions (Wilcoxon rank-sum test) and then across sessions by comparing per-session means (Wilcoxon signed-rank test, computed separately for M1 and M2). All sessions of a pair entered these analyses, except one ML-ME session without a solo trial of ML, which has no response time for that trial type and was left out of the response-time comparison. Behavioral analyses were performed for each of the three pairs separately (MT-MH, **Fig. 1**; ML-MH and ML-ME, **Fig. S1**).

#### Control analyses for a shared arousal account

To test whether coordination could simply be explained by shared arousal (i.e., periods in which both animals are simultaneously aroused) rather than by mutual prediction, we conducted the following control analyses on the behavioral data.

##### Pupil coupling

Pupil size was recorded from both animals with the EyeLink 1000 system and summarized as a single value per trial per animal. Pupil size was taken in the 250-ms window before stimulus onset (see Alignment, per-trial summarization of facial signals, and pre-stimulus facial dynamics) in all sessions of each pair (MT-MH, 21 sessions; ML-MH, 14; ML-ME, 10; one ML-ME session with a flat pupil signal was left out), where each pair was analyzed separately. Trials on which either animal blinked or the pupil signal was clipped (sentinel values ≤ −4.9) were discarded (1.8-35.2% of trials per session). The remaining per-trial pupil values were z-scored separately for each animal within each session, so that all pupil measures express within-session and within-animal deviations from that animal’s own mean pupil size. Inter-animal pupil coupling was quantified per session as the Spearman rank correlation between the two animals’ z-scored trial-wise pupil size, computed across all valid trials and, separately, across coordinated (both animals succeeded) and solo trials (exactly one animal succeeded) (only conditions with ≥ 10 trials were included). Coupling values were tested against zero across the sessions of each pair (two-sided Wilcoxon signed-rank test) and compared between coordinated and solo trials (paired Wilcoxon signed-rank test). We additionally fit a logistic regression predicting the binary coordination outcome from the pair’s joint pupil, defined as the mean of the two animals’ z-scored pupil values, summarizing the per-session slope across sessions. Because the Spearman correlation is rank-based, the coupling estimates were unaffected by the linear z-scoring, while the within-session, within-animal, normalization was important for the logistic regression.

##### Response-time coupling and lead

For each session (MT-MH, 21 sessions; ML-MH, 14; ML-ME, 11), response times were z-scored by animal and by session, and the analysis was restricted to trials on which both animals responded. Inter-animal response-time coupling was quantified as the Spearman correlation between the two animals’ z-scored response times. To test whether this coupling reflected a slow, shared drift across the session rather than trial-by-trial covariation, each response-time series was detrended by subtracting a 25-trial moving average and the correlation recomputed. A shifted control was then generated by circularly shifting one animal’s response-time series by 15 trials. Raw, detrended and shifted control were tested against zero across sessions (Wilcoxon signed-rank test) and compared (paired Wilcoxon test). To test for a directional asymmetry in response times, we computed, per session, the proportion of trials on which M1’s response time was shorter than M2’s (i.e., M1 responded first) and tested this against chance (0.5) across sessions (Wilcoxon signed-rank test).

##### Controlling response time analyses for reward history, time and arousal

Because coordinated trials yielded two drops of juice and solo trials one drop, faster responses on coordinated trials could reflect the larger reward rather than a prediction of the partner’s action. The reward of a trial was known only after both animals have responded. We thus controlled for the variables that were available before the response: the reward obtained on the previous trial, the position of the trial in the session (satiety and fatigue), and arousal. For each session and animal, we took the trials on which the animal fixated (coordinated or solo) and fit a least-squares regression of the z-scored response time (as in **Fig. 1H**) on the outcome of the trial (coordinated = 1, solo = 0), the animal’s reward on the previous trial of the same block (0, 1 or 2 drops, coded with two indicator variables; the first trial of each block was left out), the position of the trial in the session (0 to 1), and the pair’s mean z-scored pupil before the trial (Pupil coupling, above). The coefficient of the outcome (adjusted effect, in units of the z-scored response time) and the raw difference between coordinated and solo trials were tested against zero across sessions (two-sided Wilcoxon signed-rank test), in the sessions of **Fig. 1H** and **Fig. S1B, D**, in which each animal had at least 5 coordinated and 5 solo trials (MT-MH, 21 sessions; ML-MH, 14; ML-ME, 10; the ML-ME session with a flat pupil signal was the session without solo trials of ML). The difference between the coefficients of the two previous-reward levels (2 versus 1 drop) was tested in the same way, in the sessions in which both levels occurred (MT, 19 sessions; ML in ML-MH, 12).

#### Multi-agent reinforcement learning model of the coordination game

We modeled the gaze coordination game with multi-agent reinforcement learning (MARL) ^47^. Two recurrent agents played a repeated game with each other, and each agent learned its own policy from its own reward while its partner learned at the same time. Recurrent networks trained by reinforcement learning have been used as models of the computations of animals performing a task ^35,48^, and independent deep reinforcement learning agents have been used to study cooperation in social dilemmas. We refer to an agent as *i* (*i* = 1 or 2) and to its partner as *j* (*j* ≠ *i*). On every trial *t*, agent *i* chose an action *a_i_*(*t*): it either fixated on its target (*a_i_*(*t*) = 1) or not (*a_i_*(*t*) = 0). The action of its partner on the same trial, *a*_j_(*t*), was defined in the same way. The juice followed the payoff matrix of the task, normalized by its maximum. An agent that fixates alone received 0.5, two agents that fixate together received 1 each, and an agent that withholds received nothing,

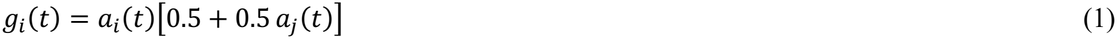

With probability *ε* = 0.05 the executed action was the opposite of the action chosen by the agent (motor noise); juice, observations and every behavioral measure used the executed actions.

Each agent carried two internal states that were updated after every trial and changed the value of fixating over a session. Reward devaluation *s_i_* integrated the juice obtained, and sunk cost *f_i_* integrated the fixations that the partner did not reciprocate:

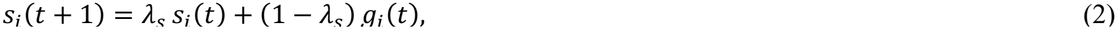

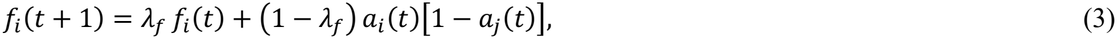

with *λ_s_* = 0.99 (time constant of about 100 trials) and *λ_f_* = 0.9 (about 10 trials). The net reward of a trial is

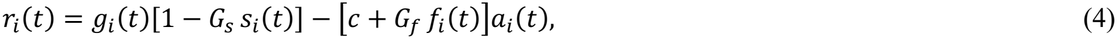

with fixation cost *c* = 0.35, *G_s_* = 1 and *G_f_* = 1.5, evaluated with the states at the start of the trial. The two states enter the net reward in different ways, reflecting two reasons why an animal may stop fixating. Reward devaluation acts as satiety, so *s* scales down the value of the juice as juice accumulates, whereas sunk cost reflects the partner’s lack of engagement, so *f* raises the cost of fixating after fixations that the partner did not reciprocate. Each agent maximized its own discounted net reward; there was no shared reward. A session lasted 200 trials, and the internal states started every session at zero. Both agents of a pair had the same hyperparameters.

##### Agent architecture

Each agent was a recurrent network with a gated recurrent unit (GRU) of 48 units^49^. Its observation on trial *t* had six components, its own and its partner’s executed action and juice on the previous trial and its two internal states,

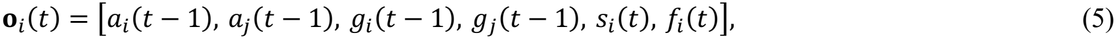

and the hidden state was updated as

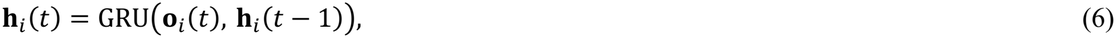

starting from **h***_i_* = **0** at the beginning of each session. We call **h***_i_*(*t*), the state after the update with the observation of trial *t* and before the action of trial *t*, the hidden state of trial *t*.

Linear read-outs of **h***_i_*(*t*) provided the policy and the value. The policy was the probability of fixating,

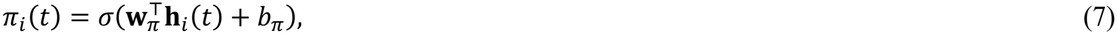

where *σ*(*x*) = 1/(1 + *e*^−*x*^) was the logistic function, and the action drew from a Bernoulli distribution with this probability. We call the argument of *σ* the policy logit. The value, *V_i_*(*t*) = **w***_V_*^T^**h***_i_*(*t*) + *b_V_*, was used only during training.

##### Training

The two agents of a pair were trained at the same time as independent learners ^50^, the decentralized setting of MARL: each agent had its own parameters, value function and optimizer, received only its own observation (which includes the partner’s action and juice on the previous trial) and its own reward, and treated its partner as part of its environment, which therefore changed as the partner learned. No parameters, gradients, value function or reward were shared between the agents. Each agent was trained with advantage actor-critic (A2C), the synchronous variant of A3C ^51^and the Adam optimizer ^52^ (learning rate 3 × 10^−3^). Each update used a batch of 32 dyads that each played one full session of 200 trials, and gradients were obtained by back-propagation through the whole session (back-propagation through time ^53^). The agents were implemented and trained in PyTorch ^54^. For each agent and dyad, the discounted return was defined as,

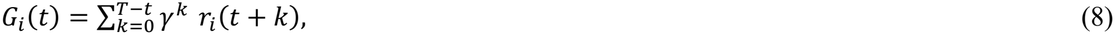

with *γ* = 0.9 and *T* = 200, was standardized across the trials of the session (mean subtracted, divided by the standard deviation), and the advantage was *A_i_*(*t*) = *G_i_*(*t*) − *V_i_*(*t*). The loss of agent *i* was

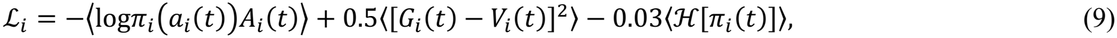

where ⟨⋅⟩ is the average over trials and dyads, *π_i_*(*a_i_*(*t*)) is the probability of the action taken, ℋ is the entropy of the Bernoulli policy and the advantage is treated as a constant in the first term. Training lasted 1,500 updates (48,000 sessions per agent). We trained 10 pairs with random seeds 0 to 9, which set the initial weights, the action sampling and the motor noise; all other settings were the same for every pair. The weights of both agents were saved at update 0, every 100 updates and at the last update.

##### Test sessions and untrained pairs

After training, the weights were frozen, and each pair played 6 test sessions of 200 trials (reference sessions; 1,200 trials per agent). Actions were sampled from the policy, and the motor noise was drawn independently of training. The decoding, the principal components and the estimation of the axes below used these sessions. Untrained pairs are the same networks at their initial weights (the initialization of the corresponding trained pair) and were tested in the same way. To follow coordination over training (**Fig. 2B**), each saved pair was tested in 6 new sessions with frozen weights; the net reward per trial was the mean over both agents, the 32 dyads and the 200 trials of each training batch, smoothed with a moving average of 25 updates.

##### Coordination index and nulls of joint fixation

For each session, we computed the coordination index

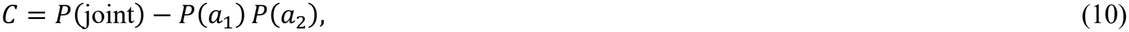

where *P*(joint) is the fraction of trials on which both agents fixated and *P*(*a*_1_) and *P*(*a*_2_) are the fixation rates of the two agents. *C* is the covariance of the two binary action sequences and is zero for agents that act independently, regardless of their fixation rates. The value of a pair is the mean over its sessions. In **Fig. 2C** *P*(joint) is compared with two nulls: the product of the two fixation rates, and a shifted-partner control in which the partner’s action sequence of the session was shifted in time by 20 to 99 trials in both directions without wrapping around the end of the session (joint fixation computed on the overlapping trials), and *P*(joint) was averaged over all shifts. The shift keeps each agent’s fixation rate and most of its serial dependence and removes only the alignment of the two agents’ actions. Circular shifts were not used because they bias the control downward: the cross-covariances of two sequences sum to zero over all circular lags.

##### Principal components of the hidden state

For one agent (pair 0, agent 1) the hidden states of the 1,200 reference trials were centered on their mean, and the first two principal components were obtained by singular value decomposition, separately for the trained and the untrained network (**Fig. 2D**); the fraction of variance on the first component was computed in the same way for every agent. Trials are colored by the joint action of the same trial, which the hidden state precedes.

##### Decoding of upcoming actions from the hidden state

We decoded the agent’s own upcoming action, *a_i_*(*t*) (self), and its partner’s upcoming action, *a*_j_(*t*) (other), from **h***_i_*(*t*) with the procedure used to decode coordinated behavior from the facial dynamics (**Fig. 5C**). Each agent and test session was analyzed separately. The 48 units were z-scored across the 200 trials of the session. On each of 1,000 iterations we drew, without replacement, a balanced subsample of 20 trials per class (fixate and withhold) and scored a linear support-vector machine ^55^ by fivefold stratified cross-validation, with accuracy as the measure (chance 0.5). For the null, on every iteration the labels of the subsample were permuted and the whole procedure, including the folds and the fit, was repeated. The accuracy of a session was the mean over the 1,000 iterations, and the value of a pair was the mean over its 2 agents and 6 sessions. For the group null, the shuffled accuracies of each iteration were averaged over the pairs in the same way, giving *N* = 1,000 values of the group mean under the null, and

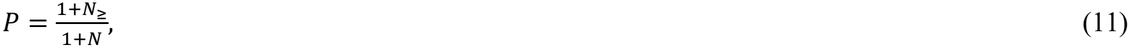

where *N*_≥_ is the number of null values that are greater than or equal to the observed group mean.

##### Action-related axes of the hidden state

For each agent of each trained pair, we estimated two axes from its 1,200 reference trials, with the convention of a coding direction, the difference between the mean population states of two groups of trials ^56^. The other axis was spanned by the differences between the mean hidden states on trials on which the partner fixated and withheld, computed separately for each action of the agent itself, and the self axis by the corresponding differences for the agent’s own action within each action of the partner:

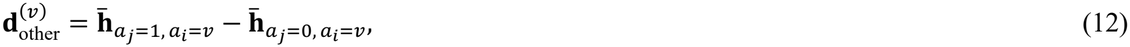

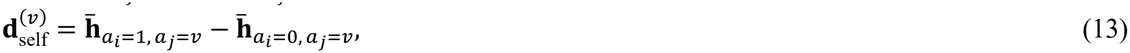

where *v* ∈ {0,1} and 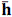 with a subscript is the mean hidden state over the trials that meet the condition in the subscript. The two difference vectors of each axis were orthonormalized by singular value decomposition, giving a basis *D* ∈ ℝ^48×2^. Removing the span of *D* makes the class means equal within each level of the non-target action, the condition under which no linear decoder can separate the classes.

The overlap of the two axes was measured as 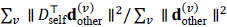, the fraction of the squared length of the two difference vectors that define the other axis (equation (12)) that is retained after projection onto the subspace spanned by the self axis (1 when they lie entirely within it, 0 when they are orthogonal to it), averaged over the two agents of a pair. We used the class-mean differences rather than the weights of a decoder because a decoder weight vector is one of many directions that separate the classes, and removing it leaves the information in place. The axes were therefore estimated independently of the decoders in **Fig. 2F**.

##### Closed-loop ablation

An axis was removed from the hidden state by mean ablation,

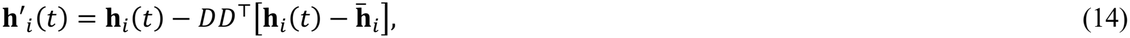

where 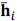 is the mean hidden state of the agent over its reference trials, so that the component along the axis is held at its reference mean. The ablation was applied directly after the GRU update on every trial, in both agents of a pair (each with its own *D* and 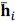), with all weights frozen. The ablated state **h**′*_i_*(*t*) was passed to the read-outs and was carried to the GRU update of the next trial, so the ablation acted in closed loop on the interaction of the two agents. *D* and 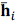 were estimated once from the reference sessions and were not re-estimated during ablation, and one axis was ablated at a time. For each pair and condition (intact, other axis ablated, self axis ablated) the agents played 30 new sessions of 200 trials. The random numbers that set the motor noise and the uniform random numbers *u* used to sample the actions (*a_i_*(*t*) = 1 if *u* < *π_i_*(*t*)) were identical across conditions (common random numbers), so the motor noise and the sampling noise were matched, and the conditions differed only by the ablation. *C* was computed for each session and averaged over the 30 sessions of the pair.

##### Robustness to hyperparameters

We trained 10 further pairs for each of 33 settings in which one hyperparameter was changed from its reference value and all others were kept: learning rate (10^−3^, 10^−2^), batch size (16, 64 dyads), weight of the value loss (0.25, 1), weight of the entropy term (0.01, 0.1), discount factor *γ* (0.5, 0.8, 0.97), number of hidden units (16, 32, 96), trials per session (100, 400), *G_s_* (0.5, 1.5), *λ_s_* (0.95, 0.995), *G_f_* (0.5, 1, 3), *λ_f_* (0.5, 0.8, 0.95), fixation cost *c* (0.2, 0.5, 0.65) and action noise *ε* (0, 0.1, 0.2, 0.3). For each setting, the coordination index, the decoding of the upcoming actions from the hidden state and the closed-loop ablation were computed as for the reference pairs. The axes were estimated separately for each agent from its own reference sessions, and the test sessions were run in the environment of that setting. A setting was counted as coordinating when its mean coordination index exceeded 0.02.

#### Social gaze

Gaze of both monkeys was recorded with the EyeLink 1000 system and summarized in 50-ms bins. A bin counted as social gaze when more than half of its samples fell in the partner’s eye region (the region calibrated for the task, enlarged by 50 pixels, about 1.5°, on each side). Task events were aligned to the gaze signal by the time of entry into the fixation region. For each session of the MT-MH pair (21 sessions), we computed social gaze around target onset separately for the four classes of upcoming actions (both monkeys, only MT, only MH, or neither fixated), using trials without a target onset in the preceding 2.6 s. The classes were compared across sessions with the Friedman test and pairwise with two-sided Wilcoxon signed-rank tests (Holm-corrected). To test whether social gaze strengthened coordination, we compared the phi correlation of the two monkeys’ actions between trials without, with less and with more social gaze in the 1.5-s pre-fixation period. The same analyses were applied to the ML-MH and ML-ME pairs (13 and 10 sessions; one session of each pair lacked the eye-region calibration; **Fig. S6**). Finally, to test whether social gaze accounted for the facial signals, the decoding of the upcoming actions (Decoding of upcoming actions) was repeated without the trials in which either monkey looked at the partner’s eye region during the facial window (**Fig. S5F**).

#### Detection of facial expressions

Facial keypoints were obtained as described above. We scored four stereotypical facial expressions (hereafter ‘displays’) described for rhesus macaques ^25^.

##### Measures

All distances were expressed in face units, the distance from the posterior eye corner to the nose (**Fig. S7B**).

(i) Jaw opening: the distance between the upper and lower lip.
(ii) Lip protrusion: the forward position of the upper lip along the eye-to-nose axis.
(iii) Lip-corner retraction: the backward position of the lip corner along that axis.
(iv) Brow raise: the height of the brow above the pupil.
(v) Mouth rhythm: the 3 to 8 Hz amplitude envelope of jaw opening (**Fig. S7C to H**).

Each measure was converted to a robust z score, (*x* − median) / (1.4826 × MAD), relative to the 40% of frames with the least mouth movement.

##### Displays

Candidate events were periods in which a measure exceeded z = 3 for at least 0.2 s. They were classified by prespecified rules (**Fig. S7I**):

(i) Lip-smack: lip protrusion with at least three jaw cycles at 3 to 8 Hz and little jaw opening.
(ii) Open-mouth threat: a jaw opening of 0.2 to 2 s with brow raise and no rhythmic movement.
(iii) Fear grin: lip-corner retraction with the jaw closed.
(iv) Yawn: a jaw opening lasting at least 2 s or with eye closure.

Licking produced high z scores even though the movements were small, so threats and yawns also required a jaw opening of at least 0.30 face units. Rhythmic mouth movement that did not meet the lip-smack criteria was classified as licking.

##### Review and statistics

No keypoint captured tooth exposure. Every candidate overlapping a pre-trial window was therefore reviewed by a human scorer against predefined criteria (**Fig. S7I**). A display was counted only if all of its defining features were visible. For example, a fear grin required visible teeth. The pre-trial window was 0.5 s before trial onset. For each monkey and display, we report the percentage of trials containing a confirmed display, with 95% Clopper-Pearson confidence intervals. The result was unchanged with stricter thresholds.

##### Sensitivity

We added synthetic displays of typical amplitude to quiet periods of real keypoint tracks (18 per display and monkey; **Fig. S7J**) and re-analyzed them with the same rules. The procedure detected 97% of lip-smacks, 89% of open-mouth threats, 78% of fear grins and 100% of yawns.

#### Encoding from facial dynamics

##### Facial motion energy quantification

To obtain a model-free description of facial dynamics, we quantified facial motion energy directly from the DeepLabCut keypoint trajectories. Brief tracking dropouts were linearly interpolated across time, and no additional spatial or temporal smoothing was applied to the raw coordinates. For each of the 30 facial landmarks, instantaneous motion energy was defined as the Euclidean displacement of that landmark between consecutive video frames,

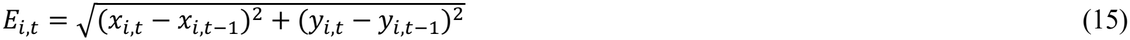

where *i* indexes the facial landmark, *t* indexes the video frame, and *x_i_*_,*t*_ and *y_i_*_,*t*_ are the horizontal and vertical image coordinates of landmark *i* in frame *t*; this yields one non-negative motion-energy time series per landmark. For each trial, per-landmark motion energy was summarized within the 250-ms pre-stimulus window for analyses.

##### Decoding of upcoming actions

To compare the faces with the hidden states of the artificial agents (**Fig. 2F**), we also decoded each monkey’s own upcoming action (fixation or no fixation; self) and its partner’s upcoming action (other) from the pre-stimulus motion energy of the monkey’s face, with the procedure used for the agents. Motion energy was z-scored within each session; on each of 1,000 iterations a balanced subsample of 20 trials per action was drawn and a linear support-vector machine was scored by fivefold stratified cross-validation (chance 0.5). For the null, the labels of the subsample were permuted and the whole procedure repeated (1,000 permutations), and the group mean over the six sessions was compared with the null distribution of the group mean. The whole face (30 keypoints) and each region (ear, 6 keypoints; eye, 7; mouth and lip, 8; outline, 9) were analyzed separately for each monkey.

##### Encoding Analysis

We used a cross-validated multivariate contrast analysis of the 2 × 2 design, analogous to cross-validated MANOVA ^57^, to test whether pre-stimulus facial motion energy carried separable information about the upcoming action of the self, that of the partner, and whether the two actions matched (joint). On each trial *t*, the fixation-success indicators of the two animals, *o*_1_(*t*), *o*_2_(*t*) ∈ {0,1}, defined four mutually exclusive behavioral conditions *c* ∈ {FF, FS, SF, SS}, corresponding to (*o*_1_, *o*_2_) = (0,0), (0,1), (1,0) and (1,1), where SS denotes a coordinated success. For each condition we computed the mean facial-motion vector across keypoints,

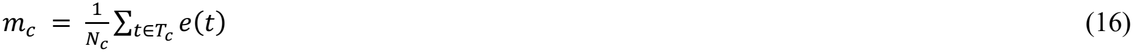

where *e*(*t*) = [*e*_1_(*t*), …, *e_K_*(*t*)] is the vector of per-keypoint motion energy on trial *t* (*K* = 30 landmarks for the whole face, or the subset of landmarks belonging to a given facial region), *T_c_* is the set of trials assigned to condition *c*, and *N_c_* = |*T_c_*|. Motion energy was z-scored per keypoint across the trials of the session before the condition means were computed (missing values left out). Taking the analyzed animal as Agent 1 and ordering the conditions (FF, FS, SF, SS), each predictive variable *v* ∈ {self, other, joint} was defined by a contrast of the 2 × 2 (self × other) design, with weights (−1, −1, 1, 1)/2 for self (the animal’s own upcoming action, averaged over its partner’s action), (−1, 1, −1, 1)/2 for other (the partner’s upcoming action, averaged over the animal’s own action) and (1, −1, −1, 1)/2 for joint (their interaction, that is, whether the two actions matched). When the partner’s face was analyzed, self and other were exchanged accordingly (**Fig. 3D**). The three contrasts are orthogonal: in the 2 × 2 design, the means of the four conditions are the sum of the grand mean, the two main effects (self and other) and their interaction (joint), so that the analysis is a factorial decomposition of the facial pattern. The contrast vector of variable *v* is

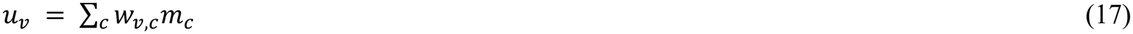

where *w*_v,c_ is the weight of condition *c* for variable *v*. The encoding of *v* was quantified as the squared length of *u*_v_ per keypoint, estimated without bias:

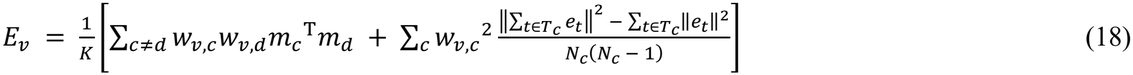

where *K* is the number of keypoints, *e*_t_ is the z-scored motion-energy vector of trial *t*, and the second term replaces each squared condition mean by the mean of the products of different trials of that condition, so that only products of independent trials enter (cross-validated estimate). *E*_v_ is therefore zero in expectation when facial motion does not depend on the conditions, and it can be negative. We used these contrasts rather than a regression of the facial representational dissimilarity matrix on model matrices for self, other and joint, because any two of the four conditions differ in exactly two of the three labels. The three model matrices then sum to a constant over the six pairs of conditions, and their weights cannot be separated from the intercept.

This yielded one value *E*_v_ per predictive variable for each session and each facial region (ear, eye, mouth/lip, outline, and whole face). Group-level significance was assessed with a cross-session surrogate test. The facial data of each session were paired with the action sequences of both animals from each of the other five sessions (cut, or repeated from the start, to the length of the session), which keeps the runs, rates and slow changes of the behavior and removes only the trial-by-trial correspondence. The mean over the six sessions, *Ē*, was compared with the means *Ē*\* of all 5^6^ = 15,625 combinations of one surrogate per session,

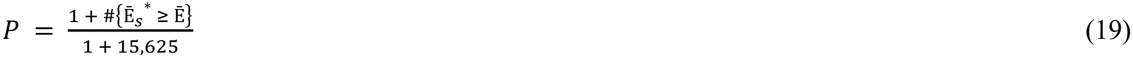

(one-sided; smallest possible *P* = 6.4 × 10⁻⁵). Values are reported as mean ± s.e.m. For the whole face, the results were the same when the mean over keypoints was subtracted on each trial, so that only the pattern across keypoints entered (self and other; MT, *P* = 0.0013 and 6.4 × 10⁻⁵; MH, *P* = 0.013 and 0.0023).

To test whether the same facial components were reused to encode outcome-related information after feedback, the identical analysis (equations 15-19) was applied to the facial motion energy in the pre-stimulus window of the next trial (*t* + 1), which follows the feedback of trial *t*, with the four conditions defined by the realized outcome of trial *t* rather than by the upcoming action. The face maps (Figs. 3F, 4C, 4F) show the regions with *P* < 0.1 in both monkeys (Figs. 3F and 4C, surrogate test above; **Fig. 4F**, test of the prediction-error weights below).

#### Reinforcement-learning model, prediction errors, and behavioral adaptation

We interpreted outcome evaluation within a reinforcement-learning framework in which each agent holds a trial-by-trial expectation about the self, partner, and joint outcomes and updates behavior according to the discrepancy between the expected and realized outcomes (the prediction error). Facial dynamics were recorded in the MT-MH pair (M1, MT; M2, MH), and each monkey’s face was analyzed separately. On each trial *t* the three binary outcomes were defined as

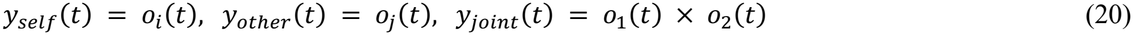

where *o*_1_(*t*) and *o*_2_(*t*) indicate whether M1 and M2 fixated successfully on trial *t*. For each outcome type *v*, the agent’s expected probability of success was estimated from the pre-stimulus facial motion pattern using a leave-one-out cross-validated logistic-regression decoder,

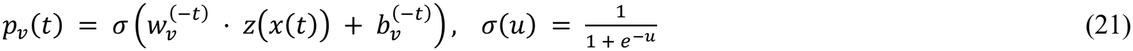

where *x*(*t*) is the 30-dimensional vector of pre-stimulus per-keypoint motion energy on trial *t*, *z*(·) denotes per-feature z-scoring (missing values imputed by the feature mean), *σ*(·) is the logistic (sigmoid) function, and *w_v_*^(−*t*)^ and *b_v_*^(−*t*)^ are the L2-regularized logistic-regression weights and intercept trained on all trials except *t* (leave-one-out; inverse-regularization strength *C* = 1, lbfgs solver). We note that the reinforcement-learning terminology is used descriptively: no free reinforcement-learning parameter (such as a learning rate) was fitted, and the expected value was obtained directly as the cross-validated decoder read-out of the facial pattern rather than from a recursive value-updating model. The signed prediction error for each outcome type was then

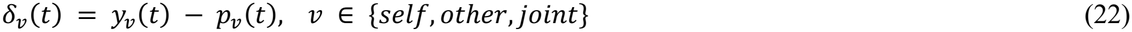

To relate these learning signals to facial dynamics, regional facial motion on trial *t* was defined as the mean absolute motion across the keypoints of region *r*, *a_r_*(*t*) = 1⁄|*R_r_*| ∑*_k_*_∈*R*r_|*e_k_*(*t*)|, where *R_r_* is the set of keypoints of region *r* and *e_k_*(*t*) is the motion energy of keypoint *k* on trial *t*, and its change from trial *t* to the next trial was *Δ_r_*(*t*) = *a_r_*(*t* + 1) − *a_r_*(*t*). Within each session and region, the prediction errors were entered (after z-scoring) into a regression model,

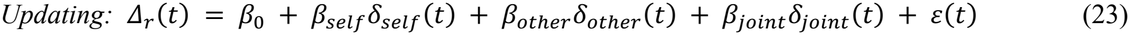

which tests whether facial motion changes with the prediction errors (**Fig. 4E**). Per-session weights were tested against zero with a two-sided Wilcoxon signed-rank test across sessions (mean ± s.e.m.).

Finally, to establish that facial prediction-error signals were linked to adaptive behavior, we tested whether the prediction error on trial *t* predicted the behavioral outcome on trial *t*+1 with a logistic regression fit within each session,

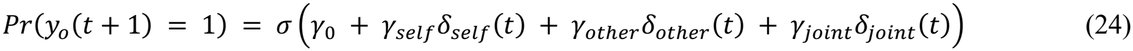

for each next-trial outcome *o* ∈ {self, other, joint}, with the coefficients *γ* tested against zero across sessions (two-sided Wilcoxon signed-rank test, mean ± s.e.m.).

#### Decoding from facial dynamics

To test whether facial dynamics predicted coordinated behavior within and across agents, we decoded each trial’s behavioral state from raw facial keypoint positions. Keypoint coordinates were z-scored across trials. Each trial was labeled as coordinated (both animals succeeded), solo (only the decoded animal succeeded), or error (the decoded animal failed). Decoding used a linear support-vector-machine classifier (scikit-learn). To control for unequal class frequencies, on each of 1,000 iterations, we drew a balanced subsample of 20 trials per class and evaluated classification accuracy with 5-fold stratified cross-validation. The reported accuracy was the mean across iterations, and chance was 1/3. Statistical significance was assessed with a permutation test in which class labels were shuffled and the entire procedure repeated 1,000 times, with the empirical p-value computed as (*C* + 1)/(*n* + 1), where *C* is the number of shuffled accuracies at least as large as the observed value.

For within-agent decoding, features and labels were taken from the same monkeys (MT→MT and MH→MH). For cross-agent decoding, the classifier was trained to predict one animal’s behavioral state from its partner’s facial keypoints (MT→MH and MH→MT), with trials matched by their simultaneous occurrence in the joint task. Identical class-balancing, cross-validation, and permutation procedures were used for both analyses.

#### Cross-agent shared facial subspace

To identify facial dimensions shared between the two interacting animals, we applied a cross-validated, regularized canonical correlation analysis (CCA) ^56^ to the two animals’ per-trial facial keypoint vectors (the median-summarized landmark positions defined above; MT-MH dyad, 6 sessions). For each session, the trial-by-keypoint matrices of the two animals (MT and MH) were entered with principal-component pre-reduction retaining up to five components per animal, ridge regularization (*λ* = 0.5), and five-fold cross-validation. The reported canonical correlation is the cross-validated correlation between the first pair of canonical variates. The analysis was run on all trials of a session. Statistical significance was assessed against a trial-shuffled null distribution in which the trial order of each animal’s facial data was independently permuted and CCA recomputed. This was repeated 1,000 times, and the observed canonical correlation was compared with the resulting null distribution. The contribution of each keypoint to the shared dimension was quantified as the Pearson correlation between that keypoint’s trial-wise value and the corresponding canonical variate. Finally, the first canonical values were compared across behavioral conditions (both animals succeeded, only that animal succeeded, that animal failed) using a one-way ANOVA followed by Tukey’s HSD post hoc tests, computed separately for each animal. Across sessions, the effect size (η²) was compared with a null distribution obtained by shuffling the conditions across trials (1,000 shuffles).

#### Facial AU interaction structure and embedding

To obtain an interpretable, low-dimensional description of facial movements, we derived seven continuous facial action units (AUs) from the per-trial, median-summarized facial landmark positions, following the macaque MaqFACS framework ^17,25^ and adding two ear-movement units (landmark names and numbers as in **Table S1**). Each AU was defined geometrically as follows. Eye closure (AU43_5) was the distance between the upper and lower eyelid landmarks (Eye_Top, no. 17, and Eye_Bottom, no. 19). Mouth opening (AU25_26) was the distance between the upper– and lower-lip centers (UpperLip_Center, no. 26, and LowerLip_Center, no. 28). Brow raise (AU1_2) was the vertical displacement of the brow landmarks (Brow_Top, no. 21, and Brow_Inner, no. 22) relative to a reference placed at the mean position of the eye landmarks (Eye_Top, no. 17, and Eye_Outer, no. 18). Lower-lip movement (AU25_26_16) was the vertical displacement of the lower-lip landmarks (LowerLip_Center, no. 28, and LowerLip_Middle, no. 29) relative to the chin (OutlineChin_Mid, no. 14). Lip stretch (AU25_26_18i) was the distance between the upper– and lower-lip midline landmarks (UpperLip_Middle, no. 27, and LowerLip_Middle, no. 29). Horizontal and vertical ear movement (Ear_dx and Ear_dy) were, respectively, the horizontal (*x*) and vertical (*y*) components of the vector from the outer ear (Ear_Outer, no. 4) to the lower ear (EarBottom_Low, no. 5). Each AU was computed per trial from the median-summarized landmark positions within the 250-ms baseline window, yielding one continuous value per AU per trial.

#### Action unit decoding and ablation

Baseline action unit (AU) activity was used to decode the trial’s behavioral outcome (coordinated, solo success, or error). Baseline AU activity was used to decode the trial’s behavioral outcome (coordinated, solo success of that animal, or error of that animal) with a linear support-vector-machine classifier, evaluated with 5-fold stratified cross-validation and tested against a 1,000-permutation label-shuffled null (chance = 1/3). The three classes were not equally frequent, so the accuracy expected by chance was the mean of this null (about 0.49) and not 1/3. Decoding was performed separately for each animal and session and summarized as mean ± s.e.m. across sessions. To assess the contribution of individual AUs, we performed a leave-one-AU-out ablation analysis in which the decoder was retrained on the remaining six AUs; the importance of each AU was quantified as the reduction in decoding accuracy relative to the full model and tested across sessions with a Wilcoxon signed-rank test relative to the full model and tested across sessions with a one-sided Wilcoxon signed-rank test (reduction greater than zero).

#### Action Unit Interaction Structure and Embedding Analyses

Within each session, AU values were standardized and partial correlations between each pair of AUs were computed, controlling for the remaining five AUs, using the graphical lasso (α = 0.01; scikit-learn). Partial-correlation matrices were combined across sessions by taking the median, which limits the influence of outlying sessions, and the resulting AU-AU interactions were visualized as chord diagrams and compared between the two animals. To assess dimensionality, we applied PCA to the standardized AU values within each session and averaged the cumulative variance explained across sessions (mean ± s.e.m.).

#### Statistics and software

The unit of analysis was the session for the behavioral and facial analyses (each pair, and each monkey’s face, analyzed separately) and the pair of agents for the model (*n* = 10 trained and 10 untrained pairs). Tests were two-sided unless otherwise noted, with a significance threshold of *P* < 0.05. Paired comparisons and tests against zero used the exact Wilcoxon signed-rank test, whose smallest possible *P* value is 0.031 with 6 sessions and 0.002 with 10 pairs. Decoding accuracy, canonical correlations and effect sizes were tested against null distributions from 1,000 permutations, as described in the respective sections, so that the smallest possible *P* value is 1/1,001. Values are mean ± s.e.m. unless stated otherwise, and *P* values were not corrected for multiple comparisons unless stated. Analyses were done in MATLAB (MathWorks) and in Python with PyTorch, scikit-learn, and statsmodels.

## Supplementary Materials

**Figure S1.**
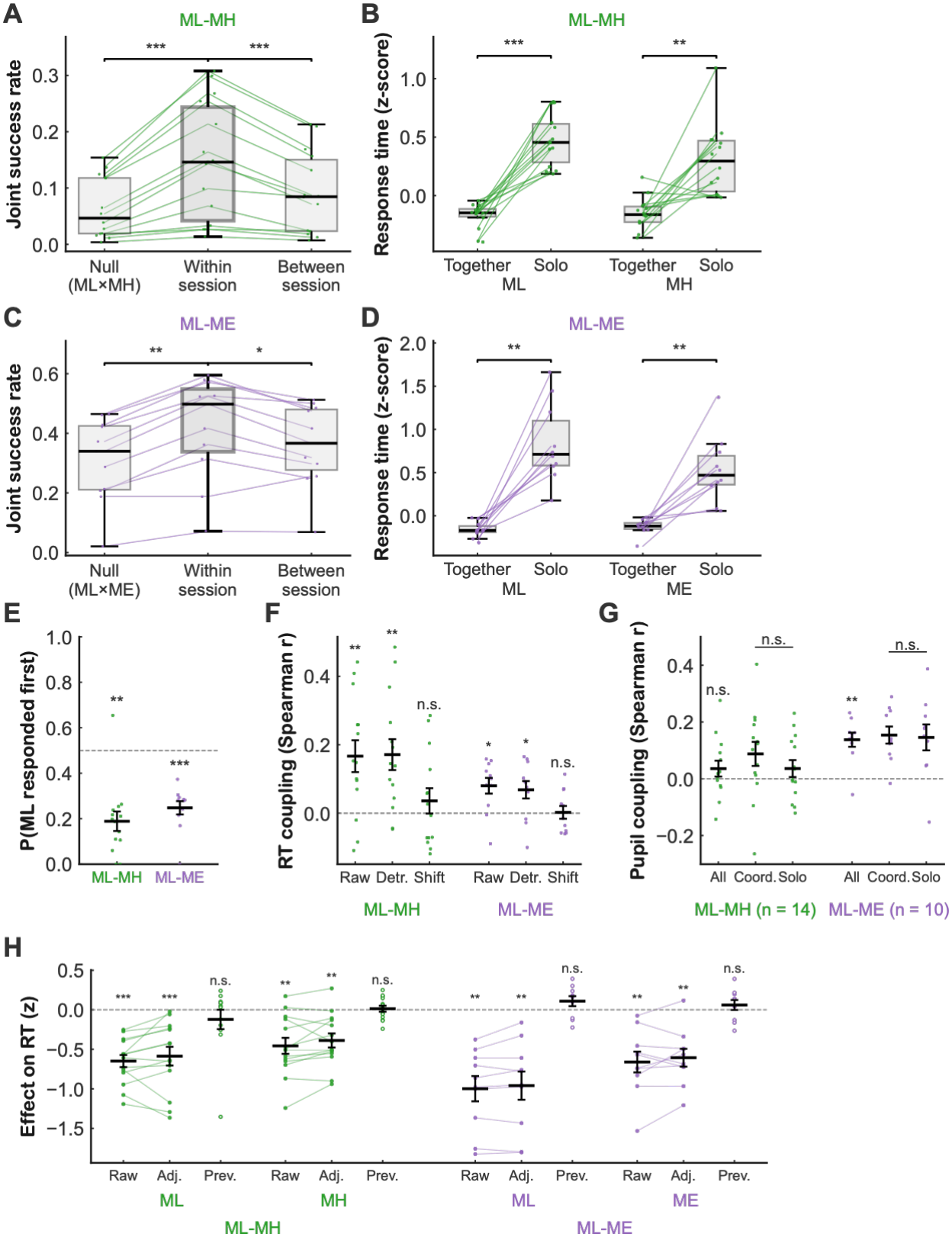
Coordination, response times, response-time coupling, pupil coupling and the control of the response times in the other two pairs of monkeys (ML-MH and ML-ME). Panels A to D repeat the analyses of Fig. 1G, H for these two pairs; panels E to H show the controls for a shared-arousal account and for the larger reward of coordinated trials (Methods). (A, C) Rate of joint success within a session compared with the independent-behavior prediction (null, the product of the success rates of the two monkeys) and with the rate-matched between-session control (Methods) (A, ML-MH, *n* = 14 sessions; C, ML-ME, *n* = 11). (B, D) Z-scored response time on trials in which both monkeys fixated (together) and on trials in which only one fixated (solo), for each monkey (B, ML-MH, *n* = 14 sessions; D, ML-ME, *n* = 10; one ML-ME session had no solo trial of ML, Methods). Boxes, median and quartiles; thin lines connect the values of one session. (E) Probability that ML responded before its partner (shorter response time) in each session (ML-MH, *n* = 14 sessions; ML-ME, *n* = 11); dashed line, chance (0.5). (F) Coupling of the two animals’ response times (Spearman *r* between z-scored response times): raw, after removing slow within-session drift (25-trial moving average; detrended), and with one series shifted by 15 trials (shifted). (G) Trial-by-trial coupling of pupil size between the two animals (Spearman *r*) across all trials, coordinated trials and solo trials (ML-MH, *n* = 14 sessions; ML-ME, *n* = 10; one ML-ME session with a flat pupil signal of ME was left out); bar, coordinated versus solo trials (paired test). (H) Difference in z-scored response time between coordinated and solo trials for each monkey, raw (Raw, as in B and D) and adjusted for the reward of the previous trial, the position of the trial in the session and the pair’s mean pupil (Adj., regression coefficient; Methods), and the effect of a previous reward of two versus one drop in the same regression (Prev., open circles) (ML-MH, *n* = 14 sessions, 12 for Prev. of ML; ML-ME, *n* = 10); thin lines connect the raw and adjusted values of one session. In E to H, dots are sessions and black lines show mean ± s.e.m. Two-sided Wilcoxon signed-rank tests (against 0.5 in panel E, against 0 in panels F to H). * *P* < 0.05; ** *P* < 0.01; *** *P* < 0.001; n.s., not significant. Details of statistical analyses are provided in Table S2.

**Figure S2.**
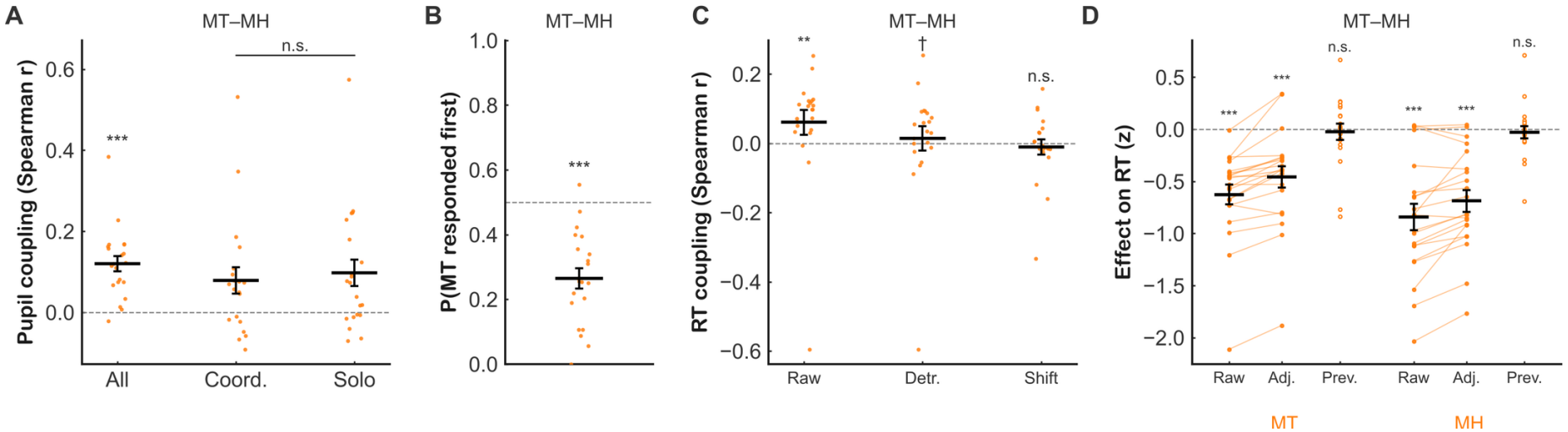
Social coordination is not explained by shared arousal or by the larger reward of coordinated trials. **(A)** Trial-by-trial coupling of pupil size between the two animals (Spearman *r*) across all trials, coordinated trials (both animals succeeded) and solo trials (exactly one succeeded), in all 21 sessions; bar, coordinated versus solo trials (paired test). **(B)** Probability that MT responded before MH (shorter response time) in each session (*n* = 21 sessions); dashed line, chance (0.5). **(C)** Coupling of the two animals’ response times (Spearman *r* between z-scored response times) in the same sessions: raw, after removing slow within-session drift (25-trial moving average; detrended), and with one series shifted by 15 trials (shifted). **(D)** Difference in z-scored response time between coordinated and solo trials for MT and MH, raw (Raw, as in Fig. 1H) and adjusted for the reward of the previous trial, the position of the trial in the session and the pair’s mean pupil (Adj., regression coefficient; Methods), and the effect of a previous reward of two versus one drop in the same regression (Prev., open circles) (*n* = 21 sessions, 19 for Prev. of MT); thin lines connect the raw and adjusted values of one session. Dots, sessions; black lines, mean ± s.e.m. Two-sided Wilcoxon signed-rank tests against 0 (against 0.5 in panel **B**); † *P* < 0.1, ** *P* < 0.01, *** *P* < 0.001; n.s., not significant. Data plots from the MT-MH pair. Details of statistical analyses are provided in **Table S2**.

**Figure S3.**
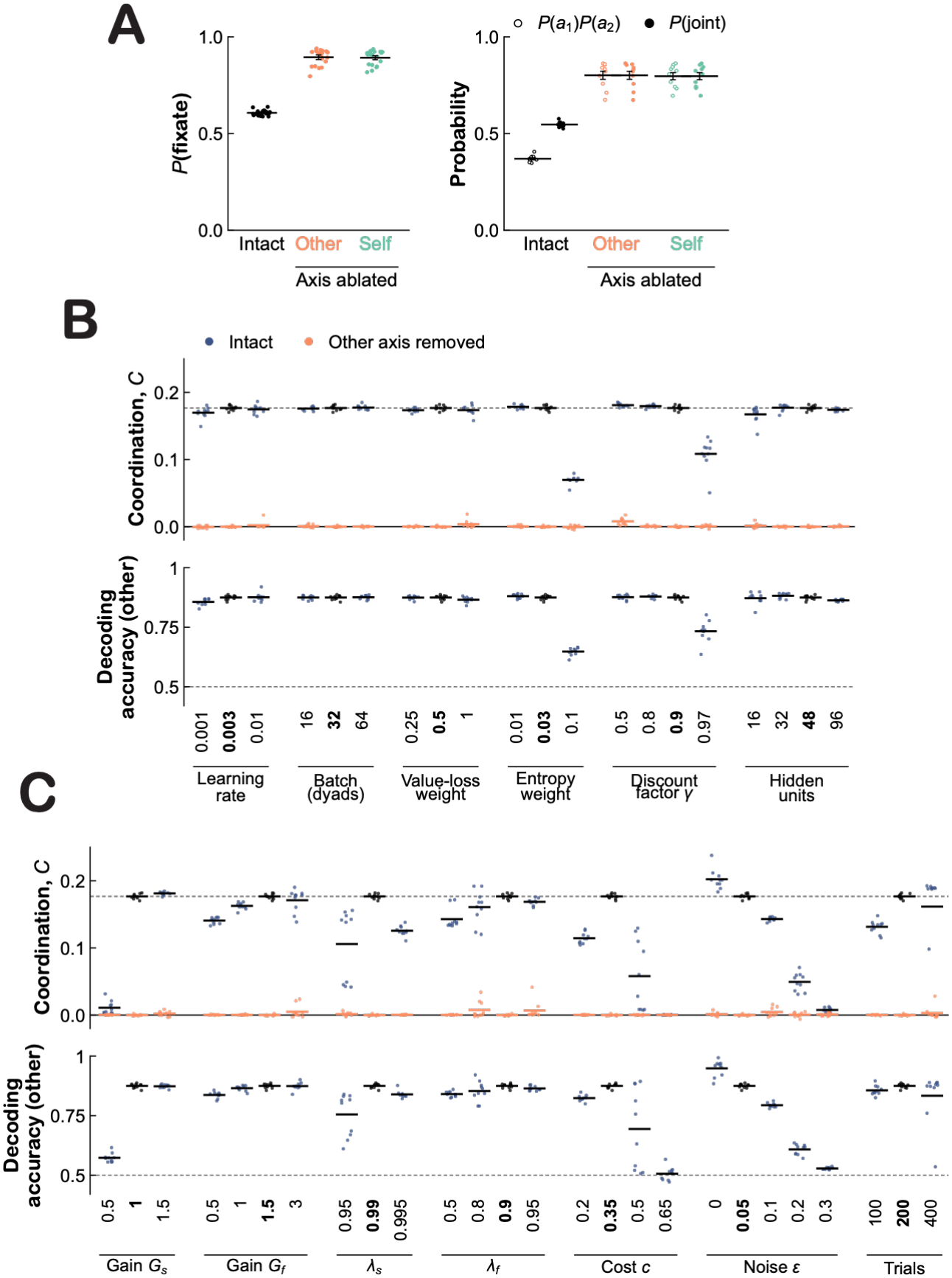
Behavior of the MARL agents after the closed-loop ablation of the hidden state, and robustness to hyperparameters. **(A)** MARL agent behavior in the closed-loop sessions of Fig. 2G, intact and with the other or the self axis ablated. Left, probability of fixating, one dot per agent (*n* = 20; intact 0.61; other axis ablated 0.89; self axis ablated 0.89). Right, probability of joint fixation (filled) and product of the two fixation rates (open): intact 0.55 against 0.37; other axis ablated 0.80 against 0.80; self axis ablated 0.80 against 0.80. **(B, C)** Pairs trained with one hyperparameter changed at a time (10 pairs per setting; bold, the reference setting of Fig. 2). **(B)** Hyperparameters of training and of the network. **(C)** Parameters of the reward function and of the task. Top, coordination index *C* in 30 closed-loop test sessions per pair with intact agents (blue; black, reference setting) and with the other axis removed (orange); dashed line, mean of the reference setting. Bottom, accuracy of decoding the partner’s upcoming action from the hidden state; dashed line, chance. Dots, pairs; lines, means. Details of statistical analyses are provided in **Table S2**.

**Figure S4.**
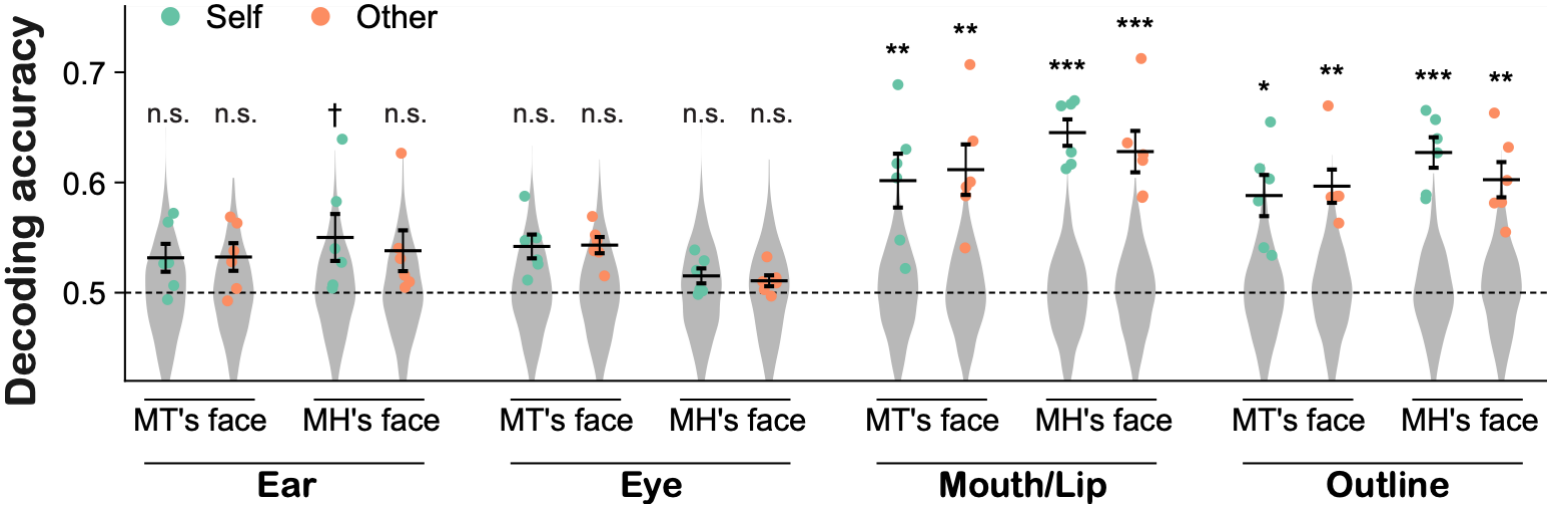
Decoding of upcoming actions from each facial region. Accuracy of decoding the upcoming action of the face’s owner (self) and of its partner (other) from the motion energy of the keypoints of each facial region in the pre-stimulus window (250 ms before target onset), for MT’s and MH’s faces separately (MT-MH pair): ear (6 keypoints), eye (7), mouth and lip (8) and outline (9). The decoding from all 30 keypoints is shown in Fig. 3B. Dots are sessions (*n* = 6 per monkey) and black lines show mean ± s.e.m. Gray, null distributions of the mean over sessions from 1,000 label permutations; dashed line, chance. † *P* < 0.1, * *P* < 0.05, ** *P* < 0.01, *** *P* < 0.001; n.s., not significant (permutation tests). Details of statistical analyses are provided in **Table S2**.

**Figure S5.**
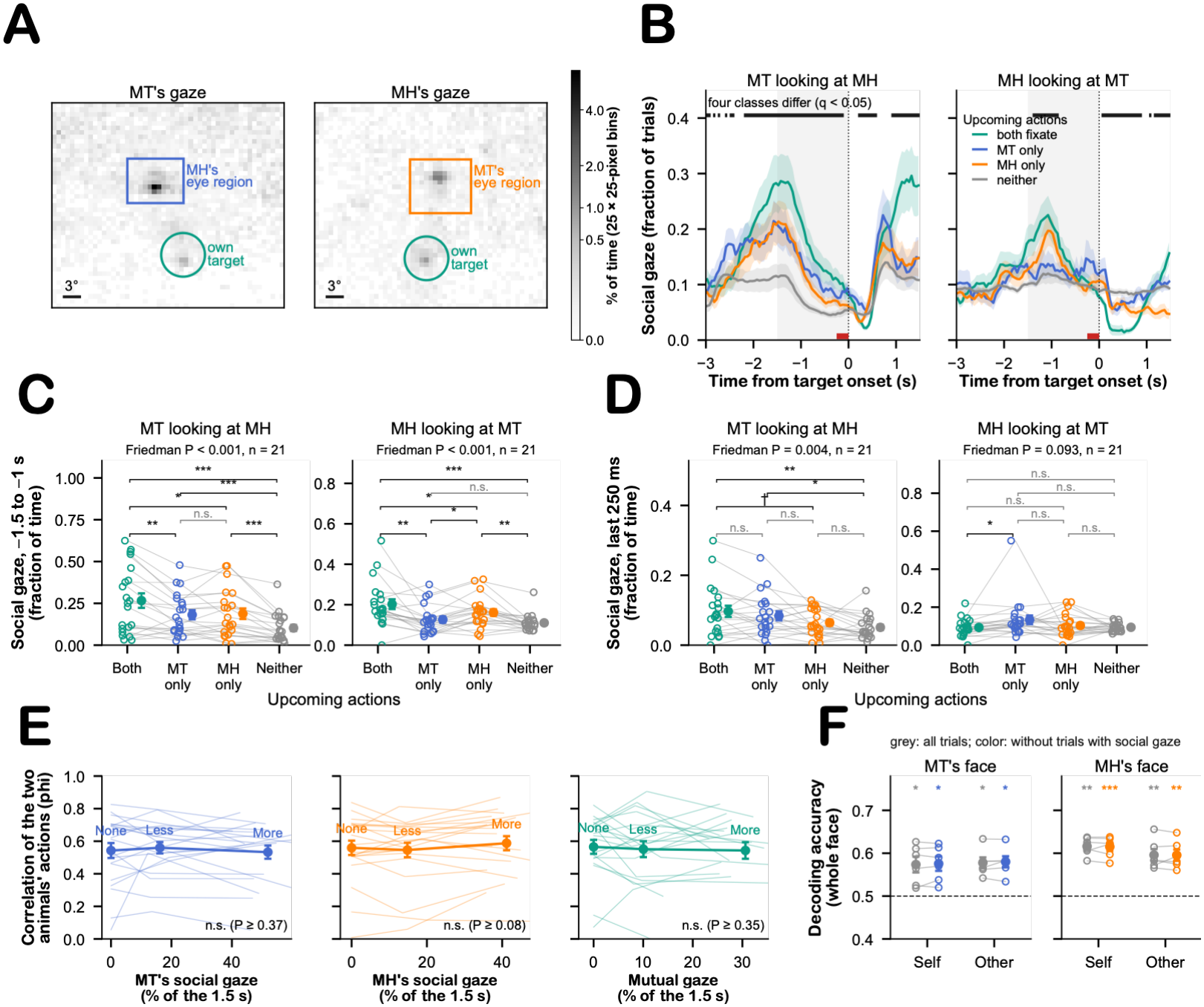
Social gaze before target onset, and facial decoding without trials with social gaze. **(A)** Gaze positions of MT and MH (two monkeys with the facial activity data) in the 1.5-s pre-fixation period of one session. Gaze was averaged in 50-ms bins; each 25 × 25-pixel square shows the percentage of the valid 50-ms bins of the pre-fixation periods (all trials of the session) in which the gaze fell in that square, so that the squares sum to 100%. The color scale is compressed (power 0.4) to show weak values. Rectangle, the partner’s eye region (the region of the partner’s eyes calibrated for the task, enlarged by 50 pixels on each side); circle, own fixation target (radius 120 pixels, 3.5°). Scale bar, 3°. **(B)** Fraction of trials on which each monkey looked at the partner’s eye region in 50-ms bins from 3 s before to 1.5 s after target onset, by the upcoming actions of the two monkeys. Gray shading, pre-fixation period (1.5 s); red bar, the 250-ms window of the facial analyses; black bars, bins in which the four classes differed (Friedman test per bin, Benjamini-Hochberg false discovery rate, *q* < 0.05). Lines and shading, mean ± s.e.m. over sessions (*n* = 21). **(C)** Fraction of time spent looking at the partner’s eye region from 1.5 to 1 s before target onset, by upcoming actions. **(D)** The same in the last 250 ms before target onset, the window of the facial analyses. **(E)** Correlation (phi coefficient) between the two monkeys’ actions in three groups of trials defined by social gaze in the whole pre-fixation period: none (no social gaze), less and more (the trials with any social gaze, split at their median in each session), for MT’s social gaze, MH’s social gaze and mutual gaze. Each group is plotted at its mean fraction of the 1.5 s spent in social gaze. In **C** to **E**, open circles and thin lines, sessions (*n* = 21); filled symbols, mean ± s.e.m. In **C** and **D**, Friedman test across the four classes and two-sided Wilcoxon signed-rank tests between all pairs of classes, Holm-corrected over the six pairs; in E, two-sided Wilcoxon signed-rank tests between the three groups. **(F)** Accuracy of decoding the upcoming action of the face’s owner (self) and of its partner (other) from the whole-face motion energy in the six sessions with facial recordings, with all trials (gray) and without the trials on which either monkey looked at its partner’s eye region in the window of the facial analyses (color; Methods). Open circles and thin lines, sessions (*n* = 6); filled symbols, mean ± s.e.m.; dashed line, chance; asterisks, permutation test against decoding with shuffled labels (1,000 shuffles). † *P* < 0.1; * *P* < 0.05; ** *P* < 0.01; *** *P* < 0.001; n.s., not significant. Details of statistical analyses are provided in **Table S2**.

**Figure S6.**
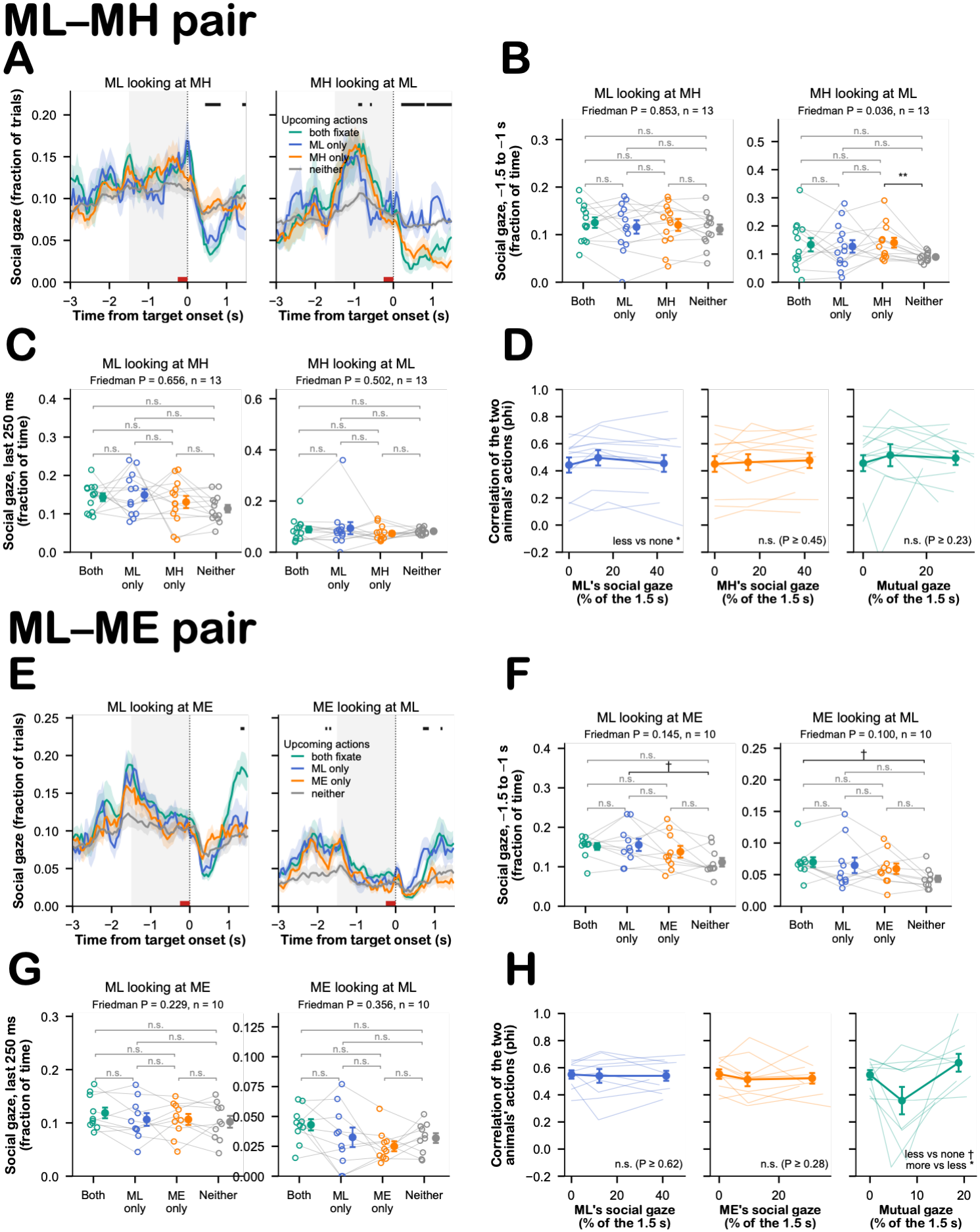
Social gaze before target onset in the other two pairs. The analyses of **Fig. S5B** to **Fig. S5E** for the ML-MH pair (A to D; *n* = 13 sessions) and the ML-ME pair (E to H; *n* = 10 sessions); one session of each pair, in which the partner’s eye region had not been calibrated, was left out. **(A, E)** Social gaze around target onset by upcoming actions (as in **Fig. S5B**). **(B, F)** Social gaze from 1.5 to 1 s before target onset (as in **Fig. S5C**). **(C, G)** Social gaze in the last 250 ms before target onset (as in **Fig. S5D**). **(D, H)** Correlation (phi coefficient) between the two monkeys’ actions in trials without, with less and with more social gaze in the pre-fixation period (as in **Fig. S5E**). Open circles and thin lines, sessions; filled symbols, mean ± s.e.m. In **B**, **C**, **F** and **G**, Friedman test across the four classes and two-sided Wilcoxon signed-rank tests between all pairs of classes, Holm-corrected over the six pairs; in **D** and **H**, two-sided Wilcoxon signed-rank tests between the three groups. † *P* < 0.1; * *P* < 0.05; ** *P* < 0.01; *** *P* < 0.001; n.s., not significant. Details of statistical analyses are provided in **Table S2**.

**Figure S7.**
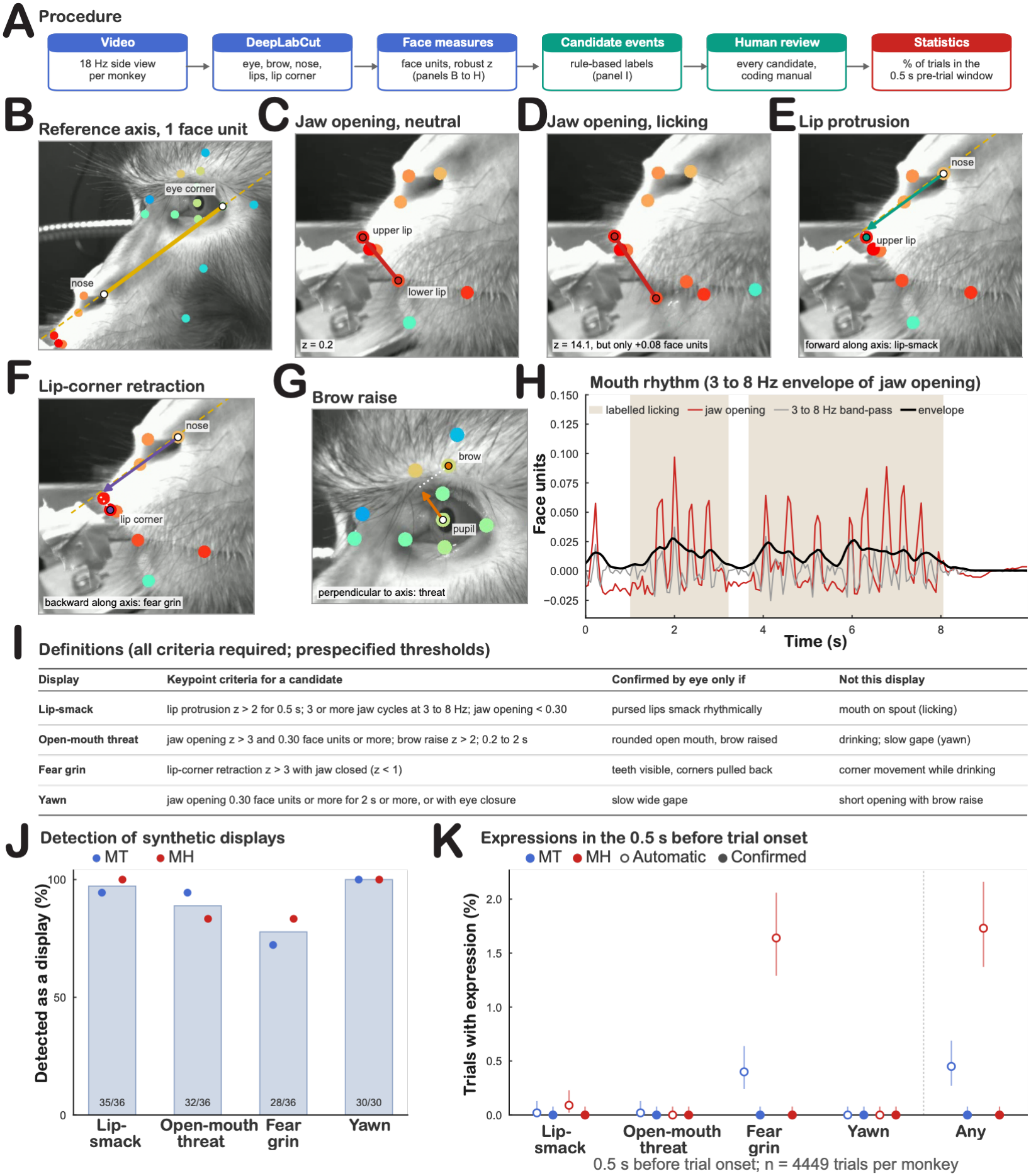
Definition and occurrence of facial displays before trial onset. **(A)** Procedure. Each monkey was filmed from the side at 18 Hz. DeepLabCut keypoints were converted to face measures, candidate display events were identified by prespecified rules, every candidate overlapping a pre-trial window was reviewed by a human observer against the criteria in panel **I**, and the proportion of trials with a confirmed display in the 0.5 s before trial onset was computed. **(B to H)** Face measures, shown on frames from one recording. **(B)** The axis from the posterior eye corner to the nose defines the anterior direction; its length is one face unit, and all distances are expressed in face units. **(C, D)** Jaw opening, the distance between the upper and lower lip, in a neutral frame **(C)** and a licking frame **(D)**. The licking frame deviates from baseline by 14.1 robust z units but by only 0.08 face units, so threats and yawns also required an absolute opening of at least 0.30 face units. **(E)** Lip protrusion, the forward position of the upper lip along the axis. **(F)** Lip-corner retraction, the backward position of the lip corner along the axis. **(G)** Brow raise, the height of the brow above the pupil perpendicular to the axis. **(H)** Mouth rhythm in a 10 s excerpt from one recording: jaw opening (red), its 3 to 8 Hz band-pass (gray) and the amplitude envelope (black); shaded periods were labelled as licking. Each measure was converted to a robust z score, (*x* minus median) / (1.4826 × median absolute deviation), relative to the 40% of frames with the least rhythmic mouth movement. **(I)** Rules for each display. A candidate required all keypoint criteria and was counted only if a human reviewer confirmed the listed features. Tooth exposure is not captured by any keypoint, so a fear grin was confirmed only when teeth were visible. **(J)** Detection of synthetic displays added to real keypoint tracks at quiet times (18 insertions per display and monkey; bars, both monkeys pooled; dots, each monkey). Amplitudes in face units: lip-smack, 1.2 s, protrusion 0.08 with 5 Hz jaw cycles of 0.10; open-mouth threat, 0.6 s, jaw 0.45 and brow 0.10; fear grin, 1.0 s, corner retraction 0.05; yawn, 3 s, jaw 0.50 with eye closure. Yawn counts are lower for MH because fewer quiet periods were long enough. **(K)** Percentage of trials with each display in the 0.5 s before trial onset (*n* = 4,449 trials per monkey). Open symbols, automatic candidates; filled symbols, displays confirmed on one human review. Lines, 95% Clopper-Pearson intervals. All 81 candidate events overlapping a pre-trial window were licking or mouth movements without the defining features; no display was confirmed in either monkey (upper 95% bound 0.083%). Details of statistical analyses are provided in **Table S2**.

**Supplementary Table 1.**
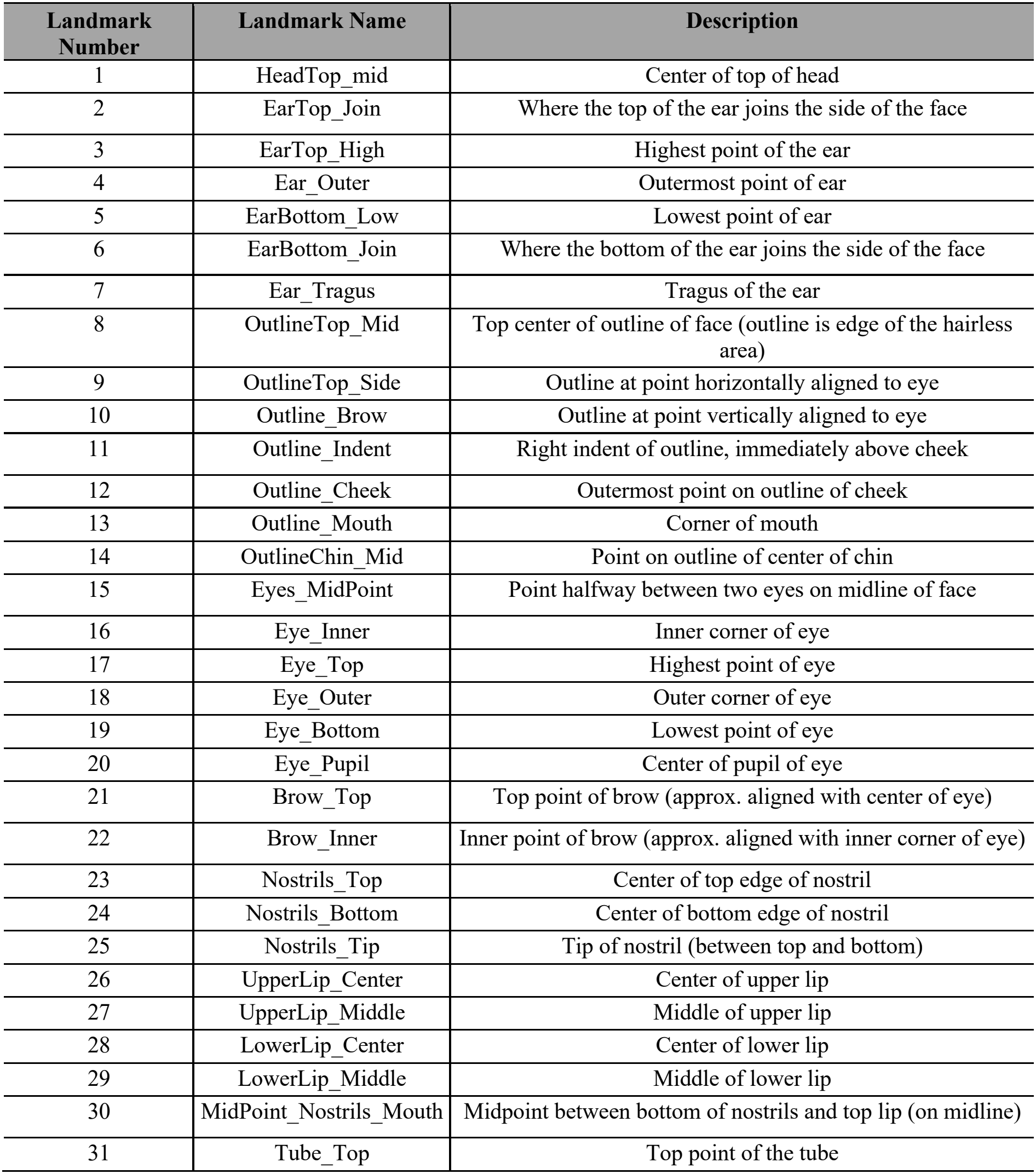
Facial key points and their description.

| **Landmark Number** | **Landmark Name** | **Description** |
|---|---|---|
| 1 | HeadTop_mid | Center of top of head |
| 2 | EarTop_Join | Where the top of the ear joins the side of the face |
| 3 | EarTop_High | Highest point of the ear |
| 4 | Ear_Outer | Outermost point of ear |
| 5 | EarBottom_Low | Lowest point of ear |
| 6 | EarBottom_Join | Where the bottom of the ear joins the side of the face |
| 7 | Ear_Tragus | Tragus of the ear |
| 8 | OutlineTop_Mid | Top center of outline of face (outline is edge of the hairless area) |
| 9 | OutlineTop_Side | Outline at point horizontally aligned to eye |
| 10 | Outline_Brow | Outline at point vertically aligned to eye |
| 11 | Outline_Indent | Right indent of outline, immediately above cheek |
| 12 | Outline_Cheek | Outermost point on outline of cheek |
| 13 | Outline_Mouth | Corner of mouth |
| 14 | OutlineChin_Mid | Point on outline of center of chin |
| 15 | Eyes_MidPoint | Point halfway between two eyes on midline of face |
| 16 | Eye_Inner | Inner corner of eye |
| 17 | Eye_Top | Highest point of eye |
| 18 | Eye_Outer | Outer corner of eye |
| 19 | Eye_Bottom | Lowest point of eye |
| 20 | Eye_Pupil | Center of pupil of eye |
| 21 | Brow_Top | Top point of brow (approx. aligned with center of eye) |
| 22 | Brow_Inner | Inner point of brow (approx. aligned with inner corner of eye) |
| 23 | Nostrils_Top | Center of top edge of nostril |
| 24 | Nostrils_Bottom | Center of bottom edge of nostril |
| 25 | Nostrils_Tip | Tip of nostril (between top and bottom) |
| 26 | UpperLip_Center | Center of upper lip |
| 27 | UpperLip_Middle | Middle of upper lip |
| 28 | LowerLip_Center | Center of lower lip |
| 29 | LowerLip_Middle | Middle of lower lip |
| 30 | MidPoint_Nostrils_Mouth | Midpoint between bottom of nostrils and top lip (on midline) |
| 31 | Tube_Top | Top point of the tube |

**Supplementary Table 2.**
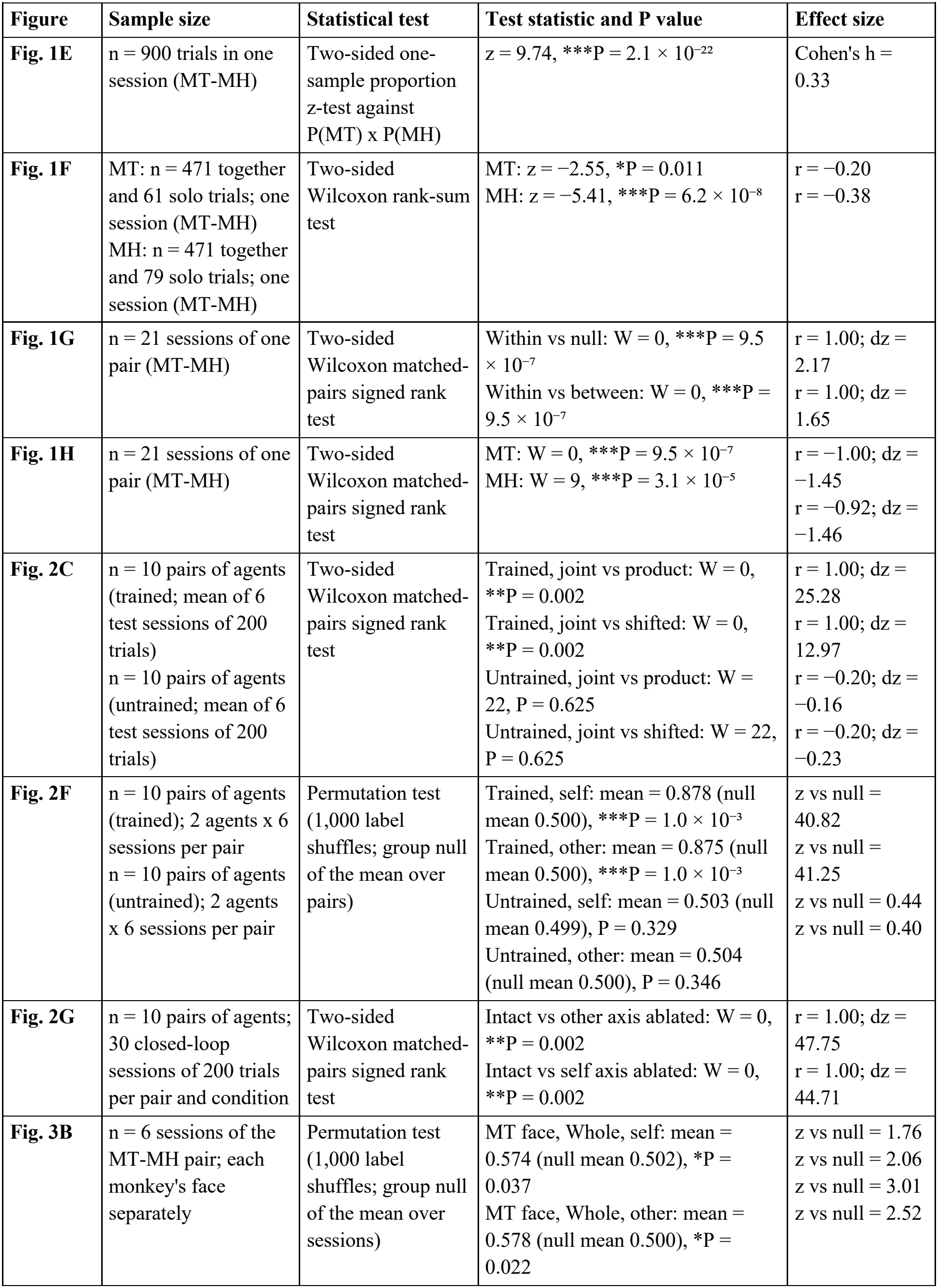
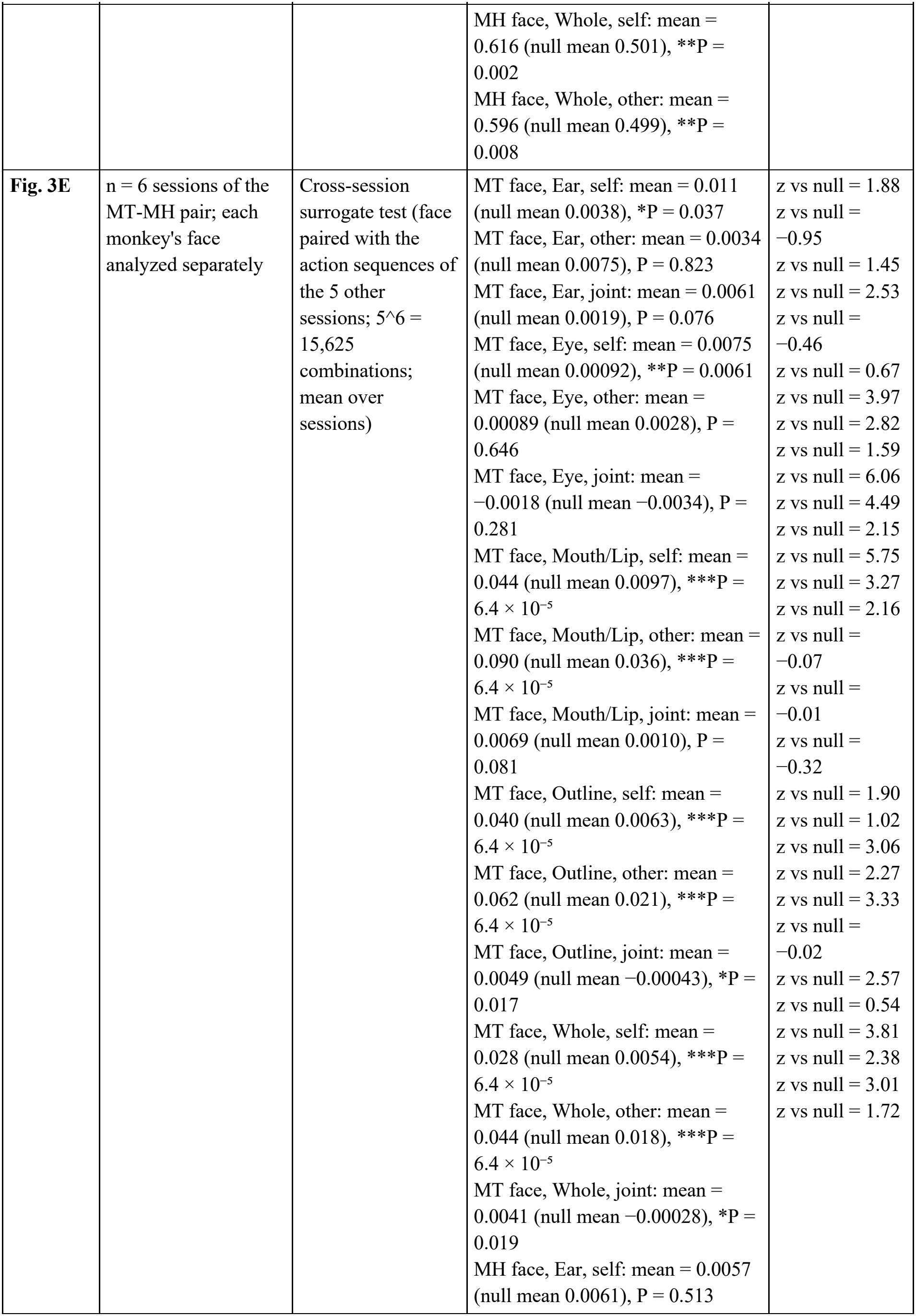
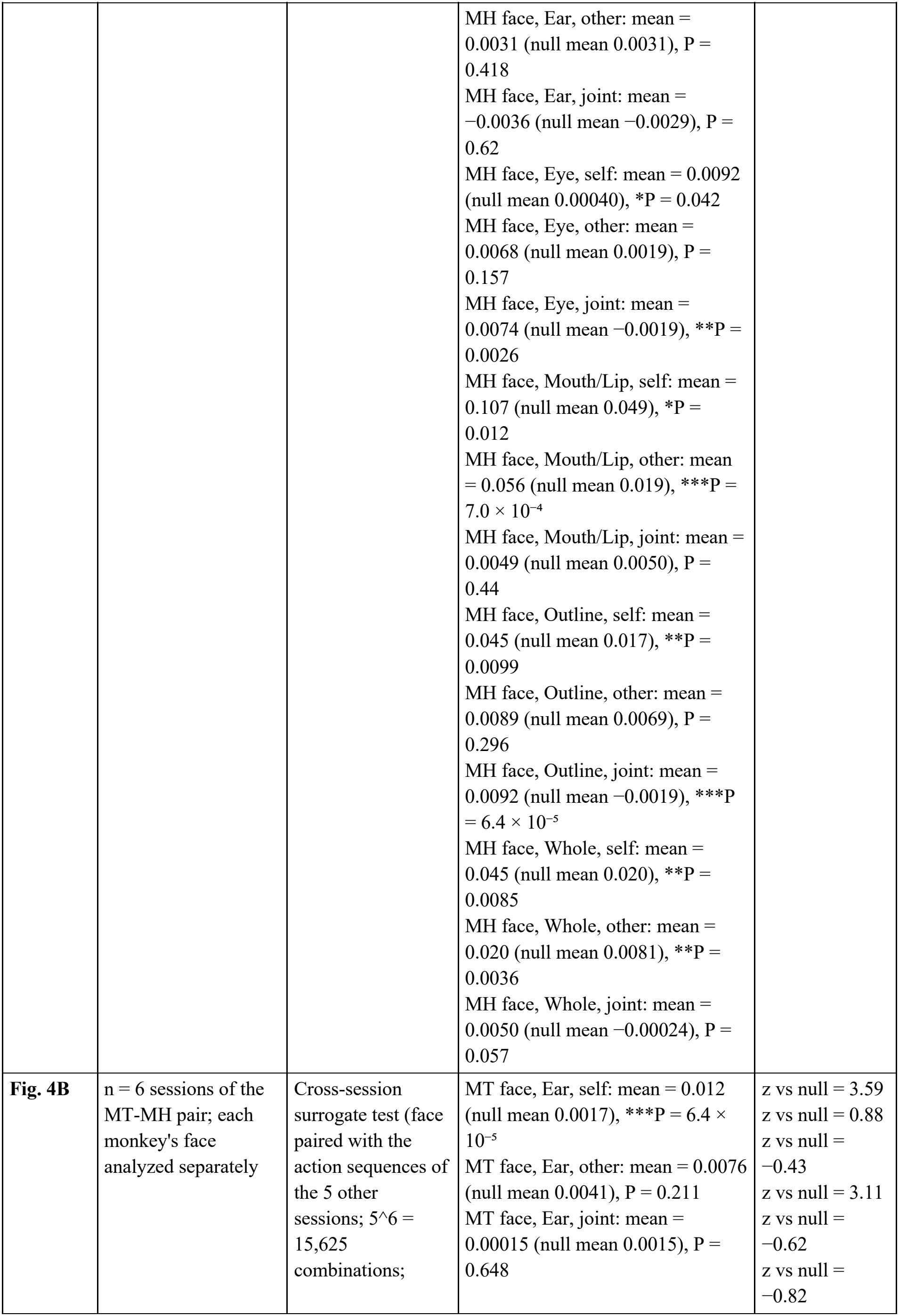
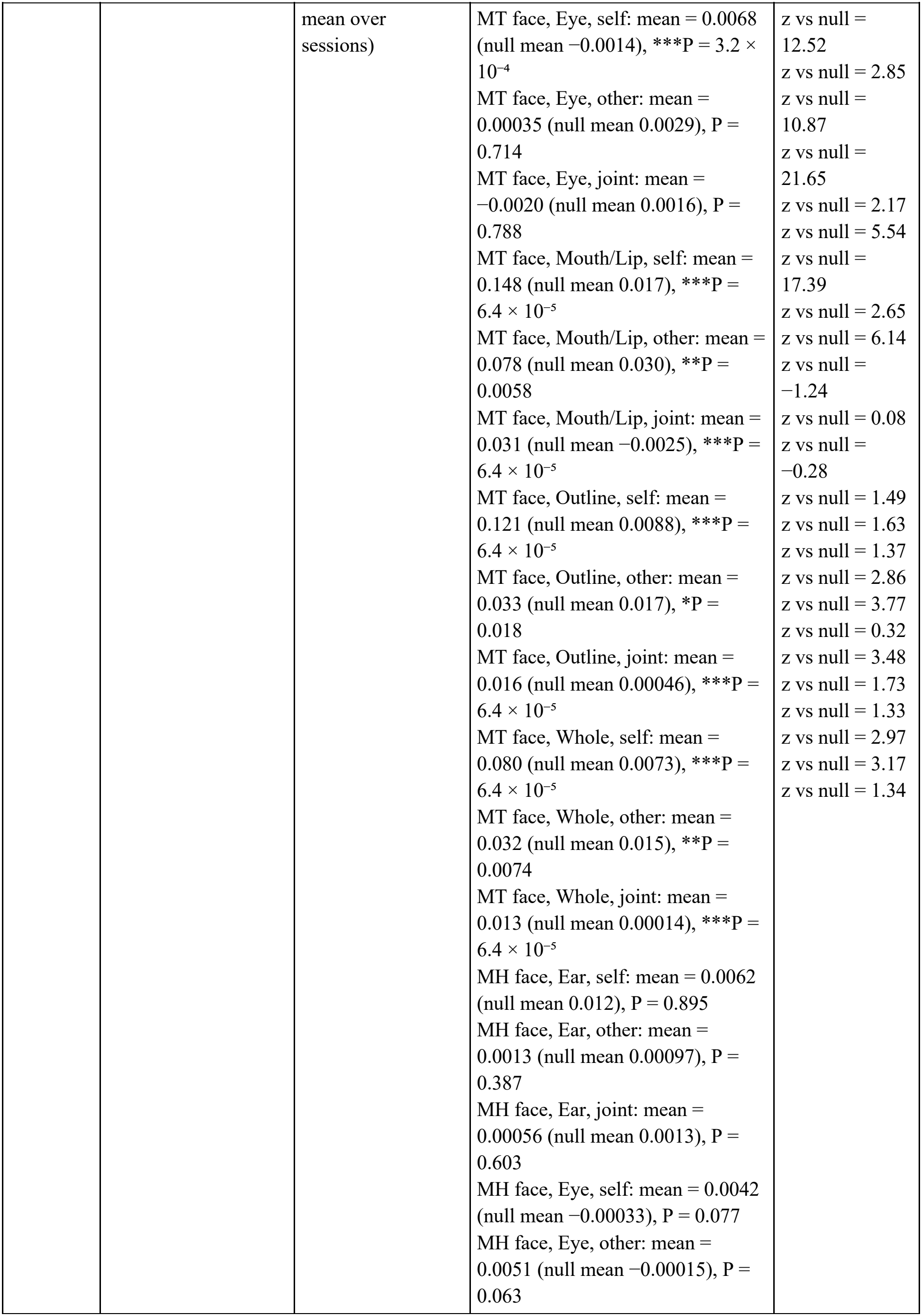
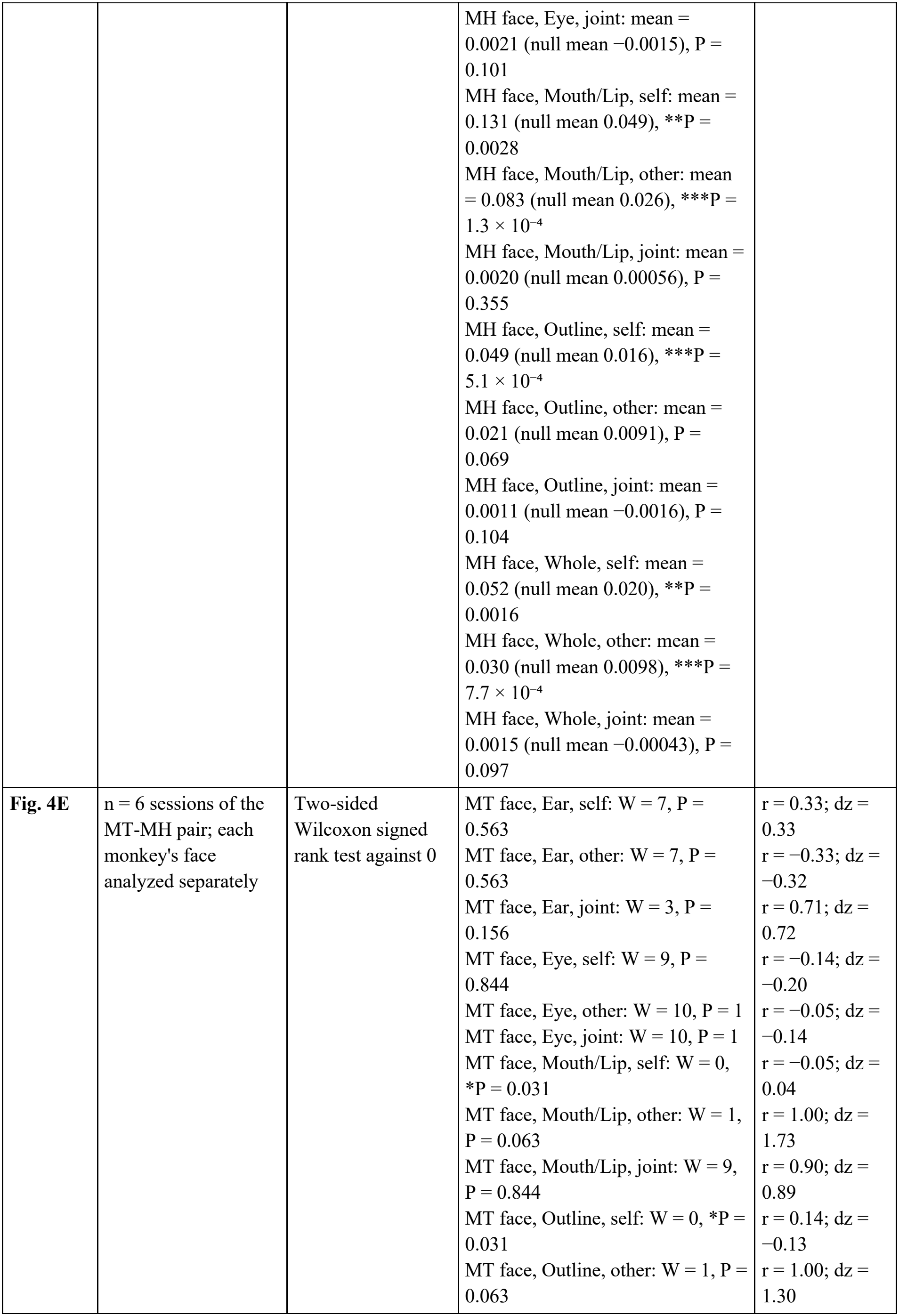
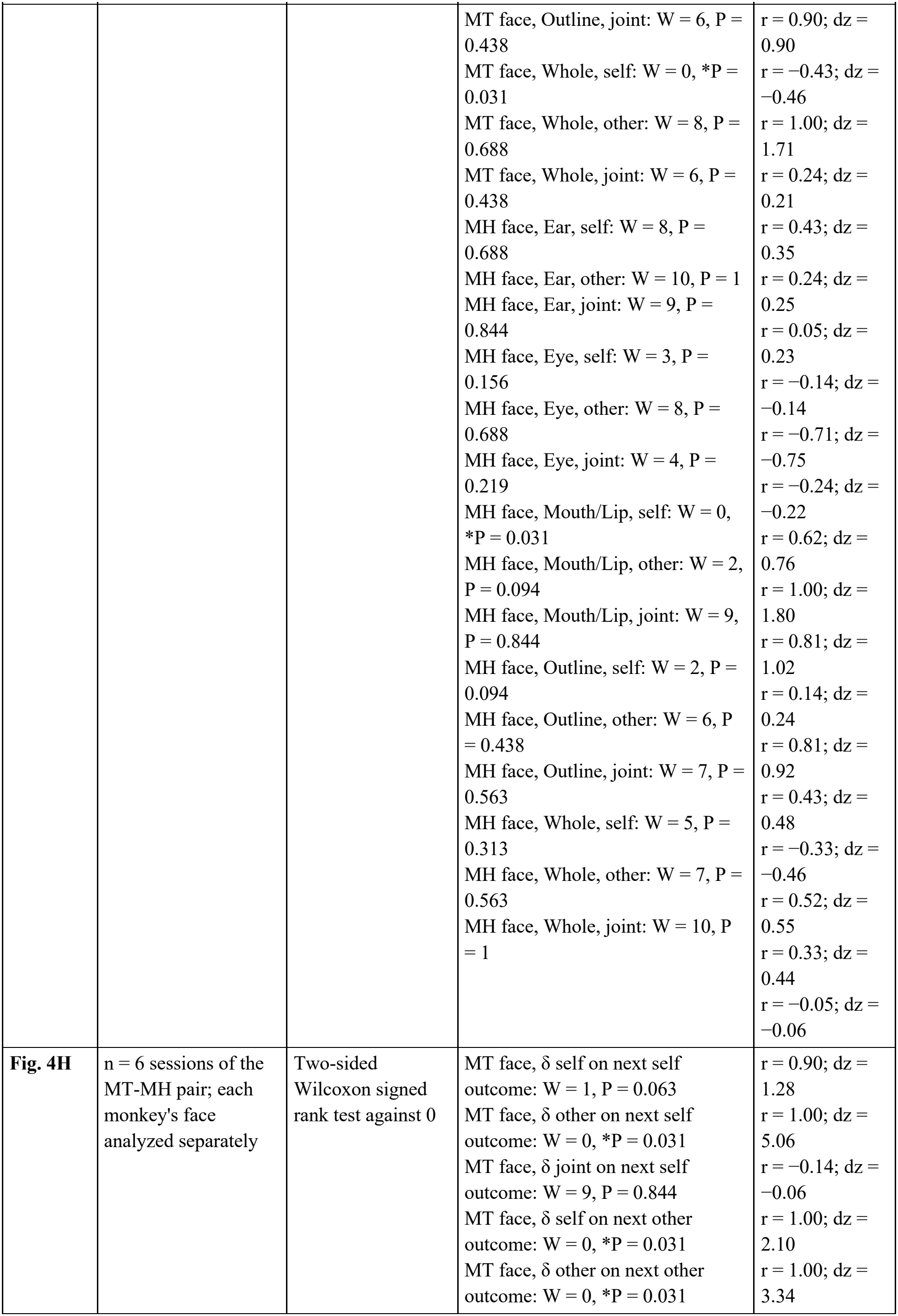
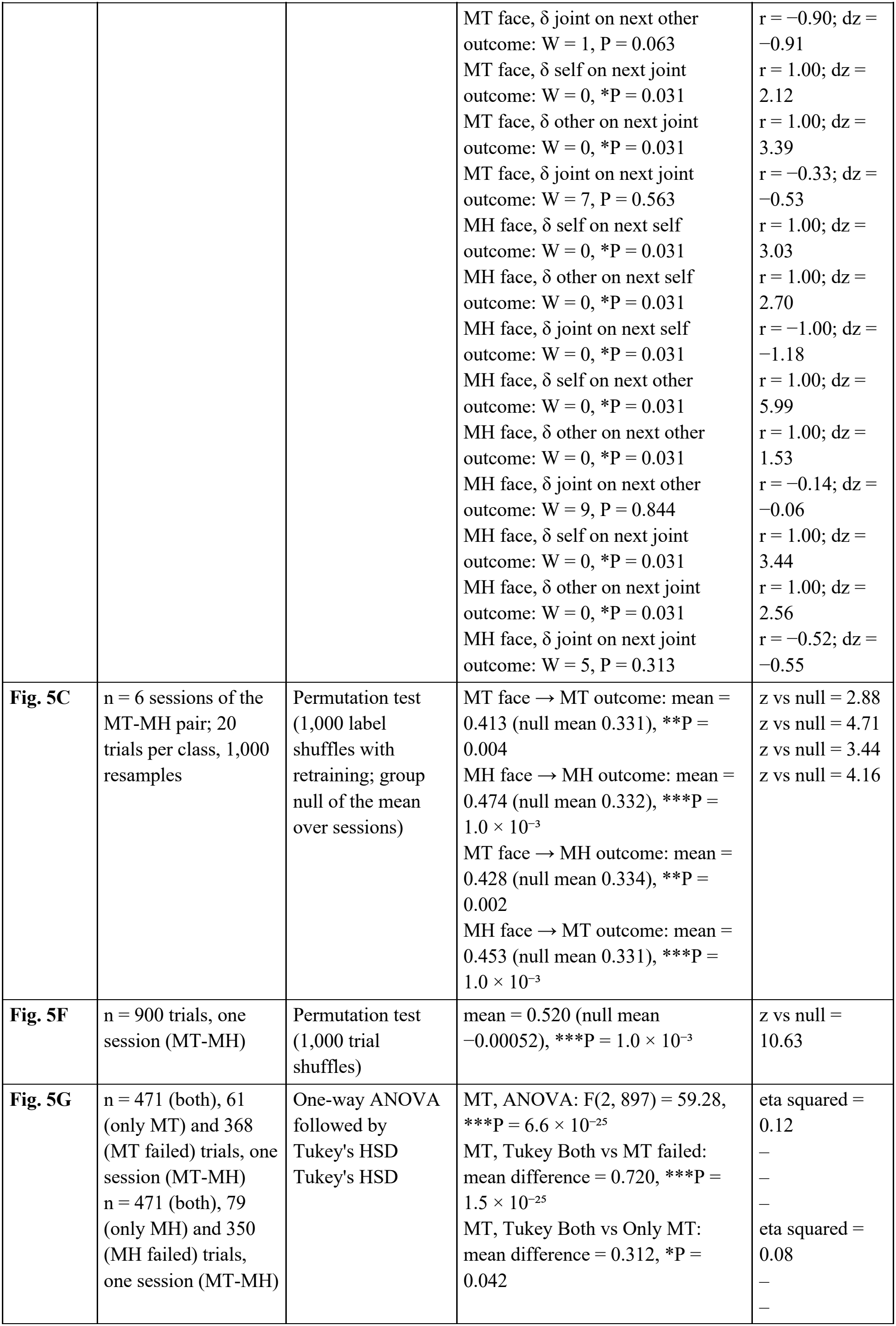
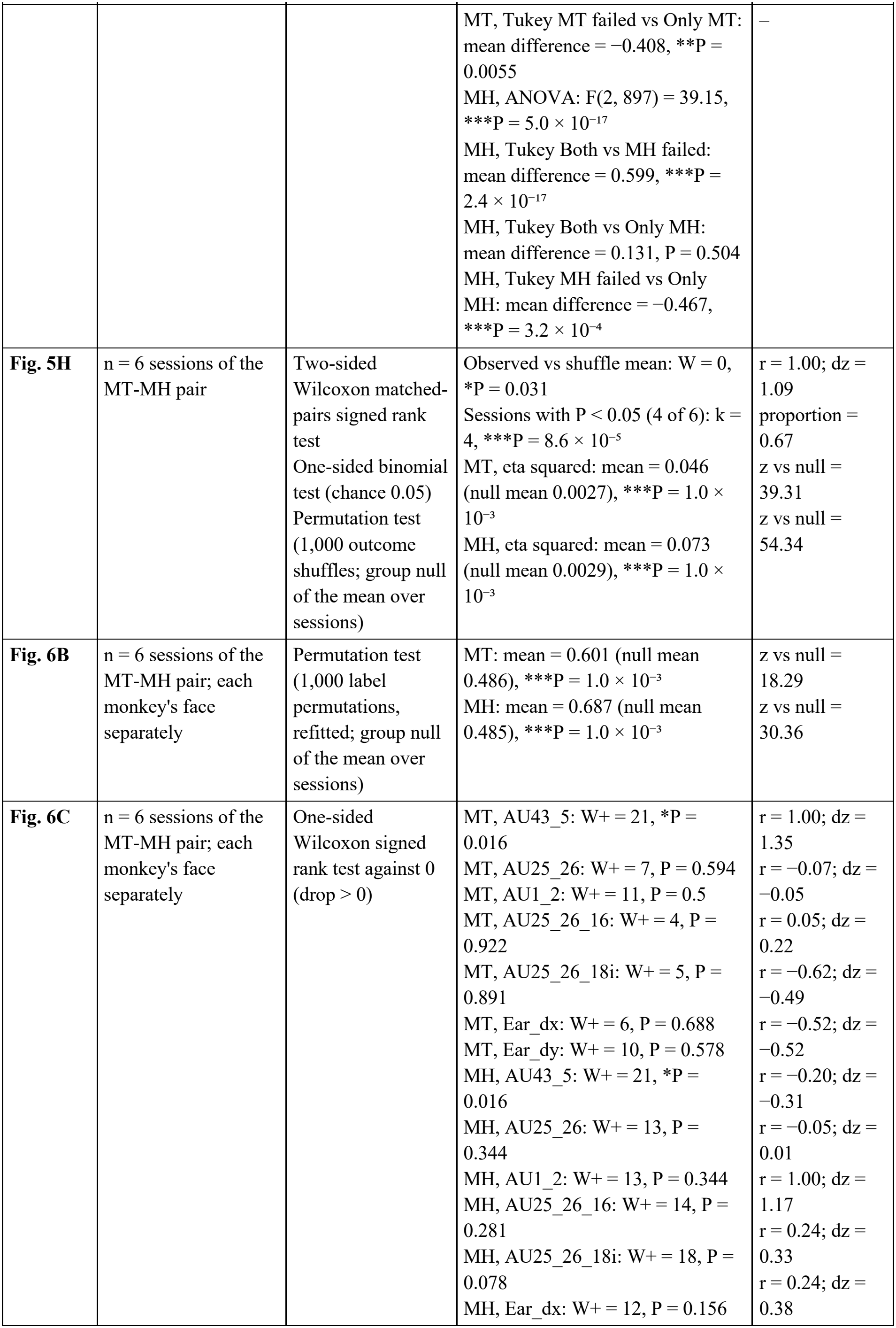
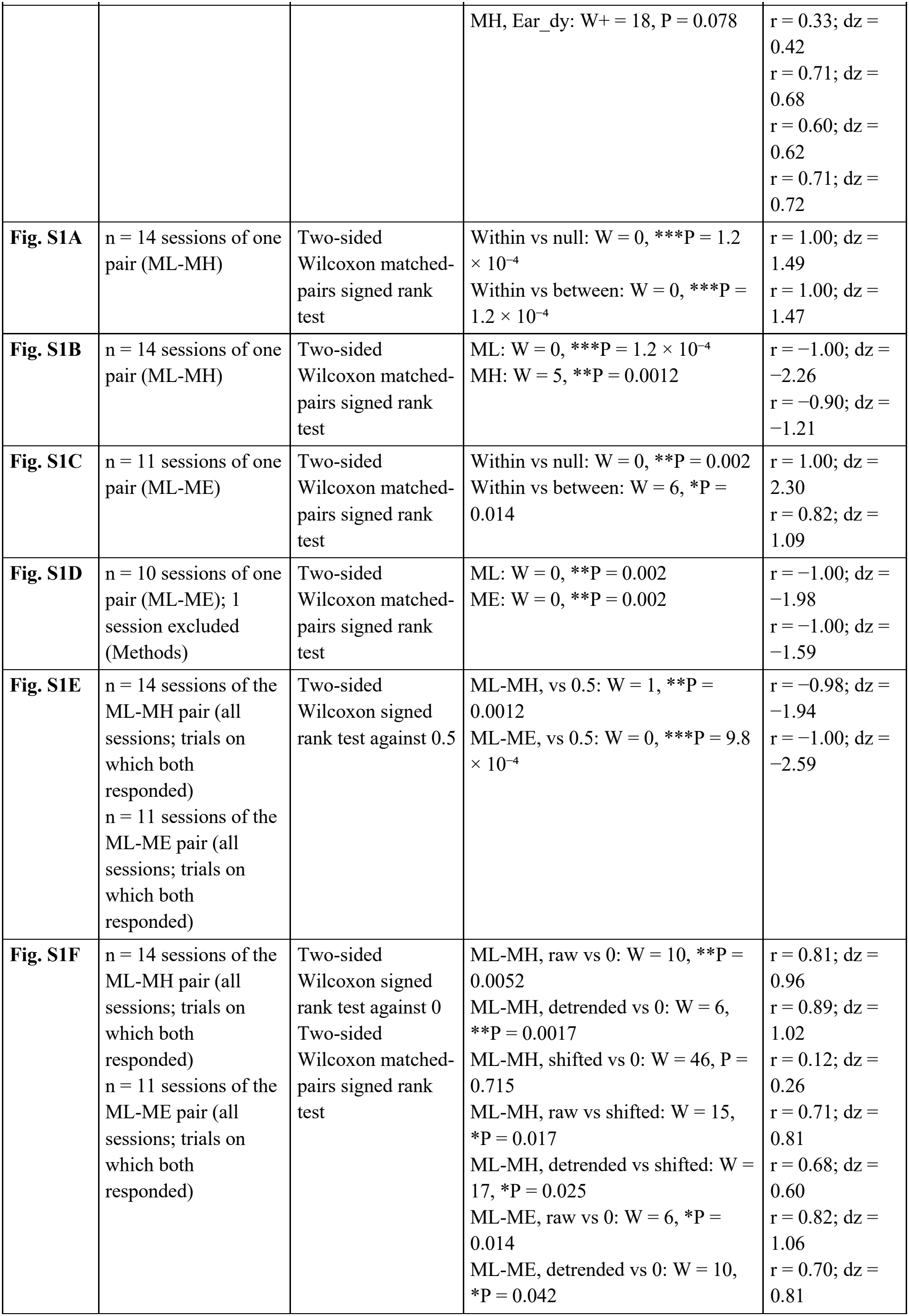
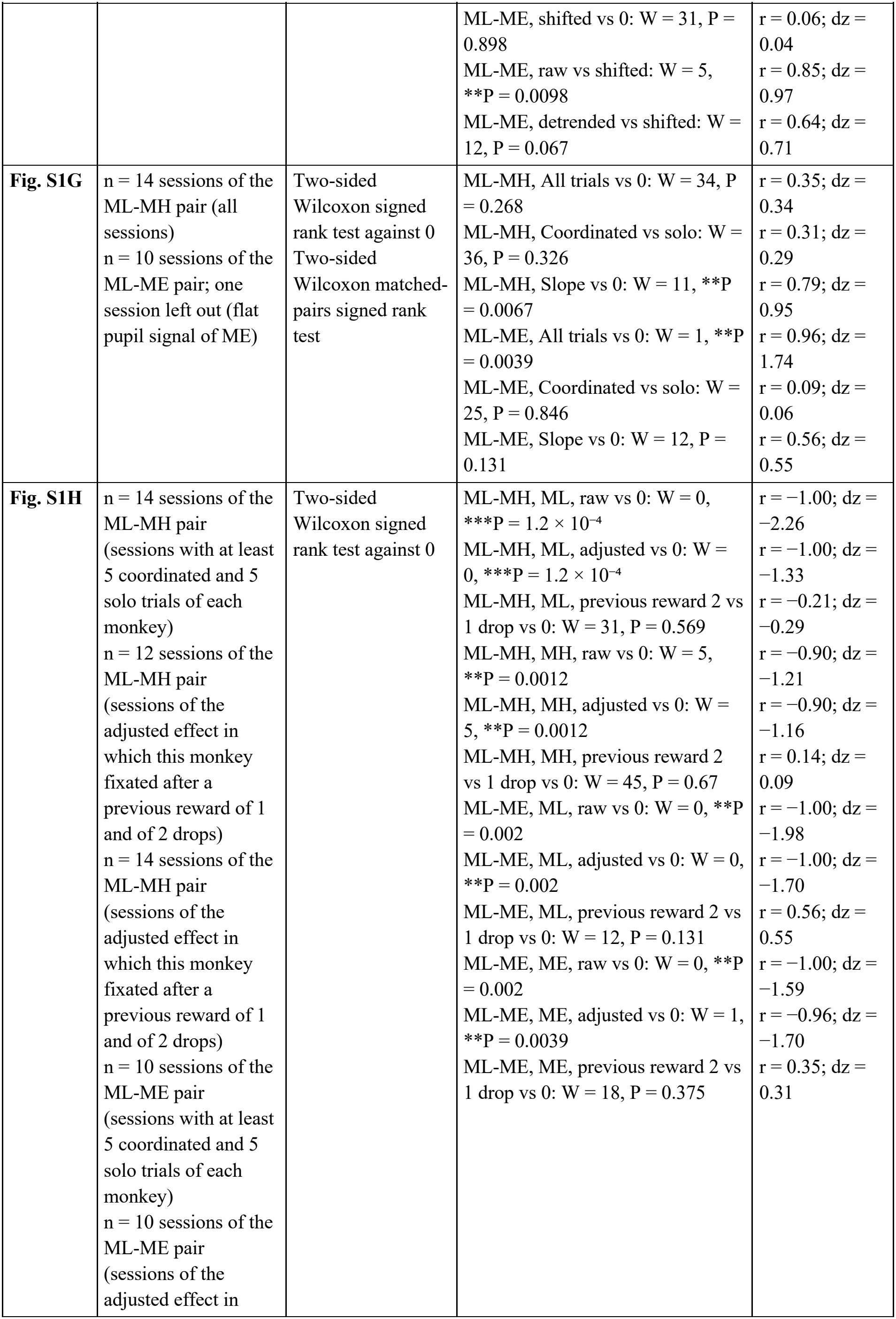
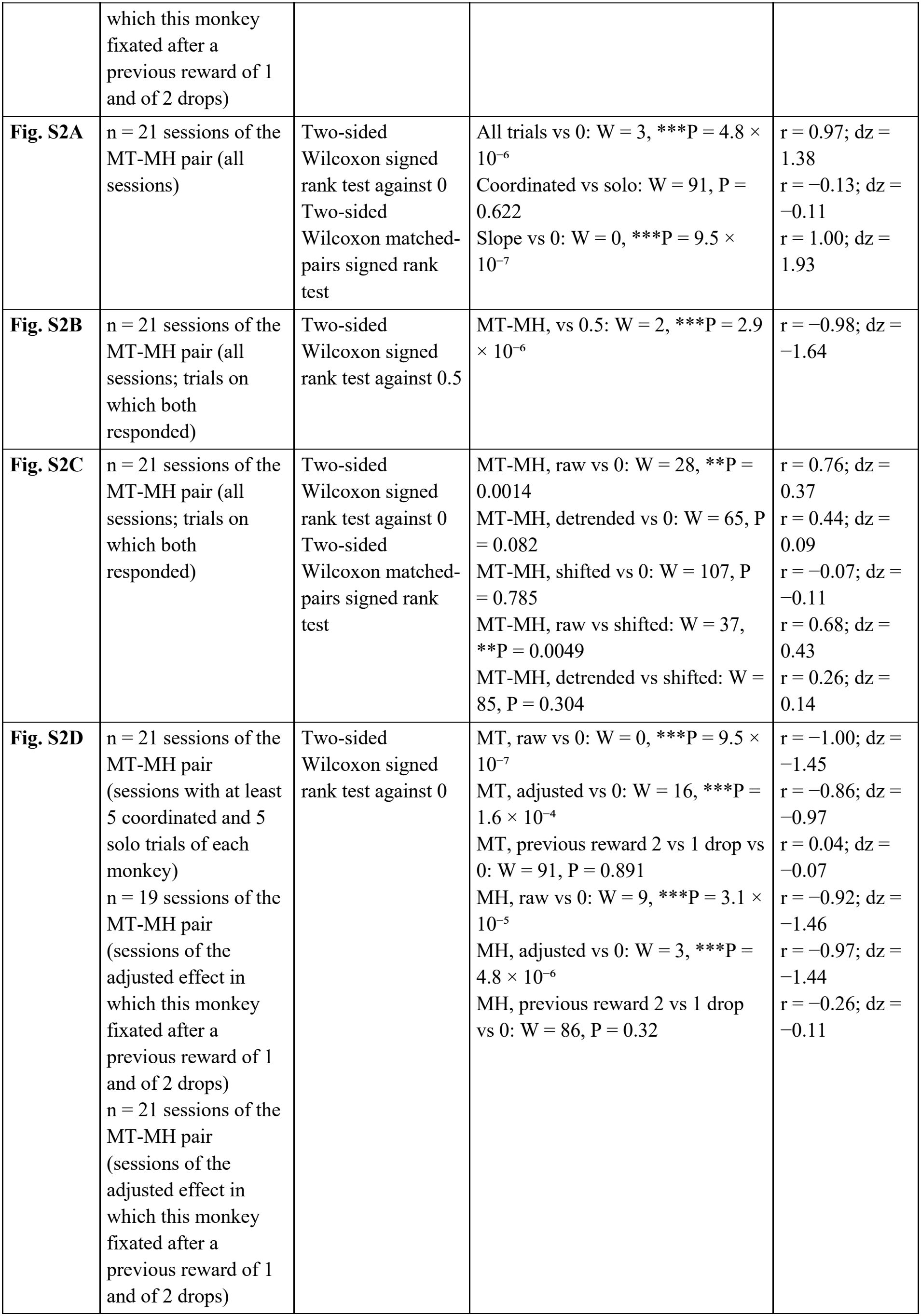
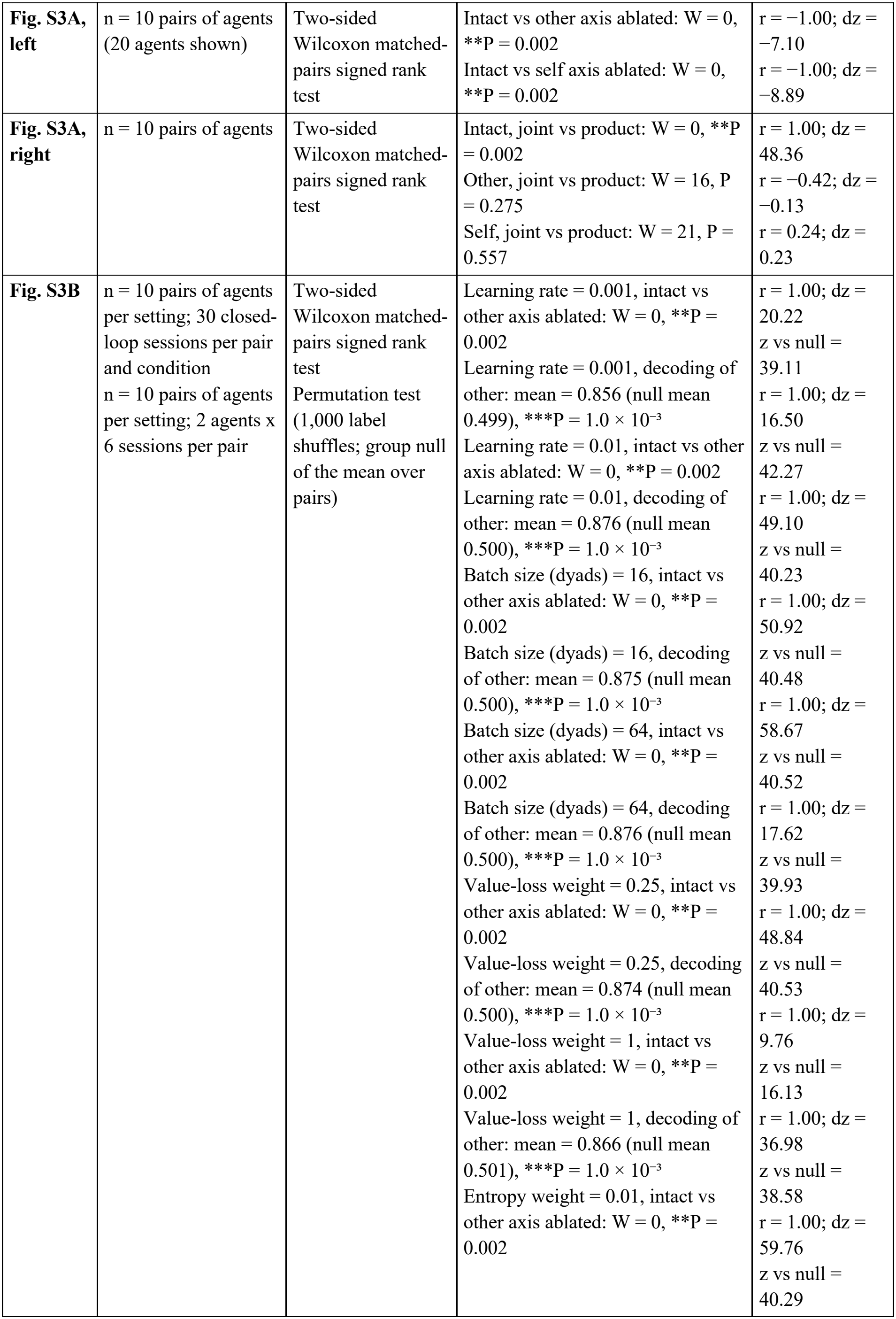
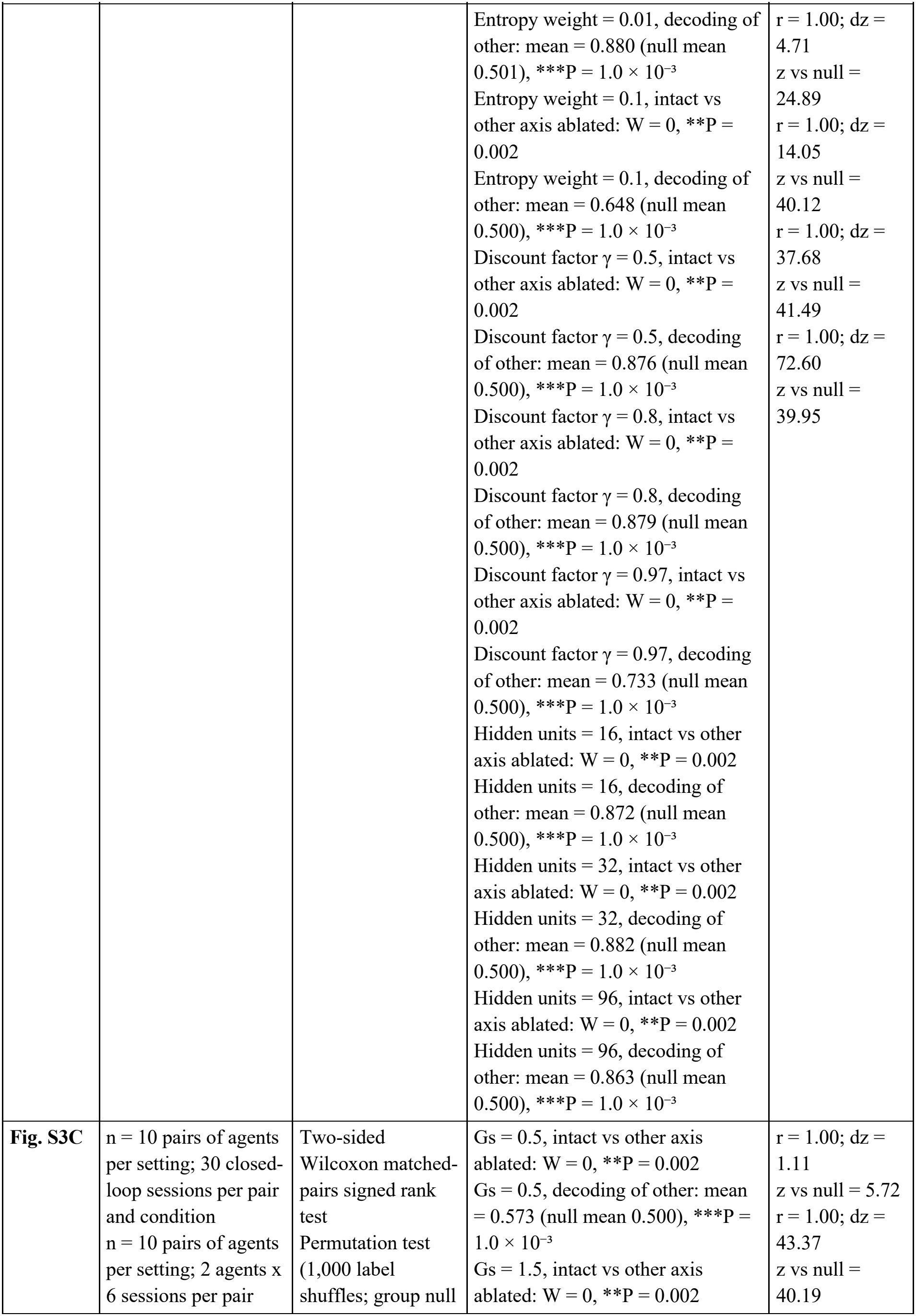
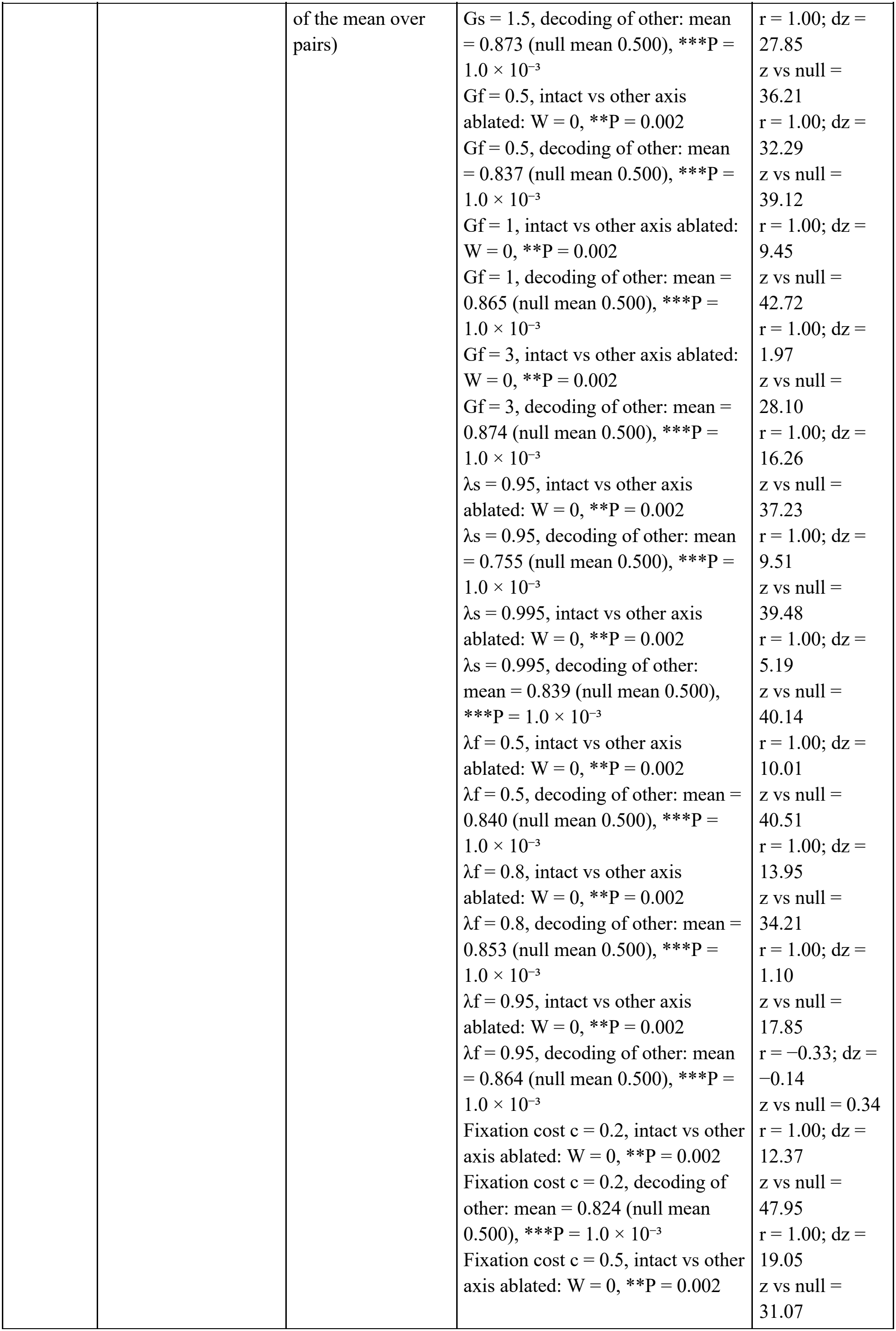
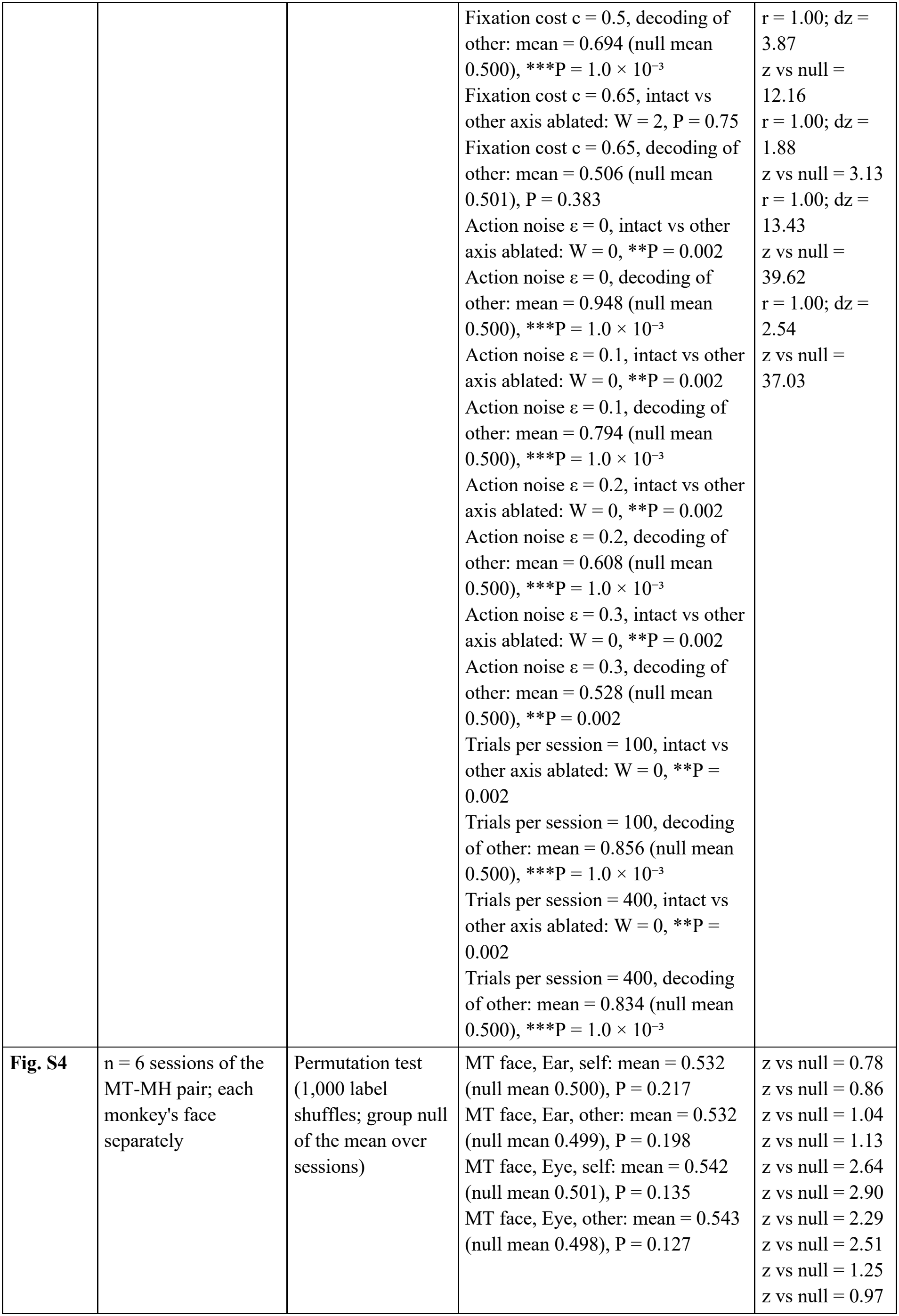
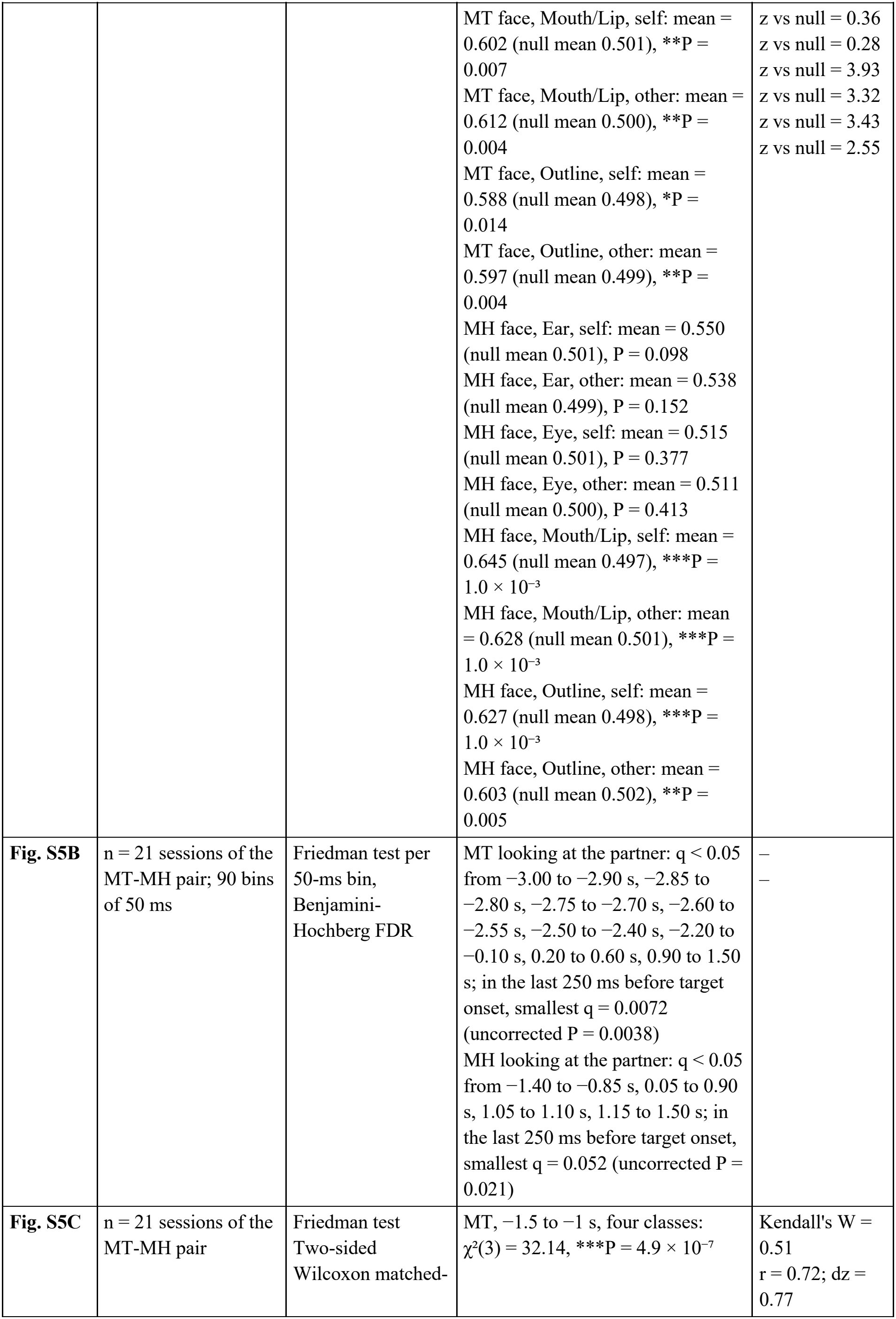
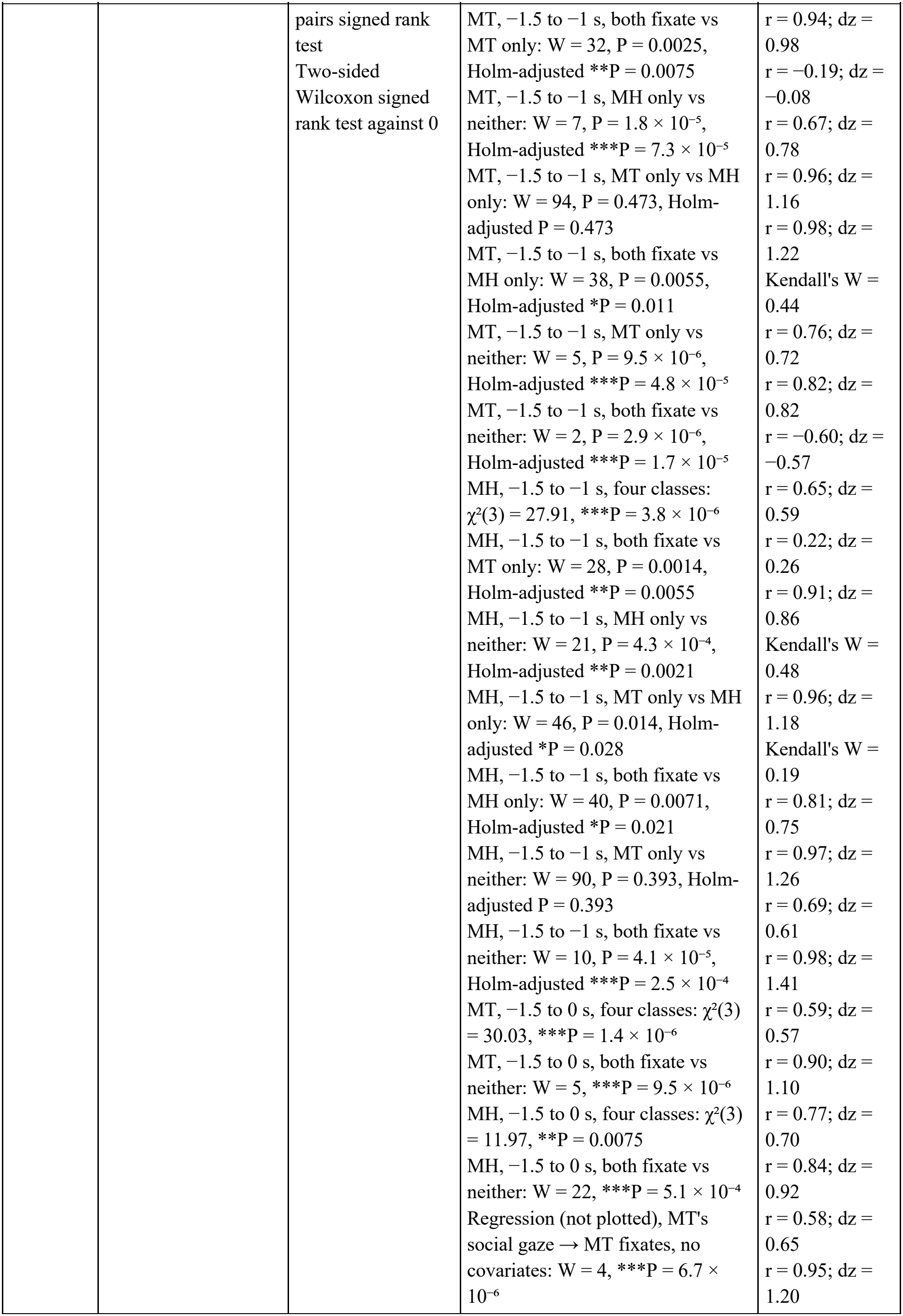
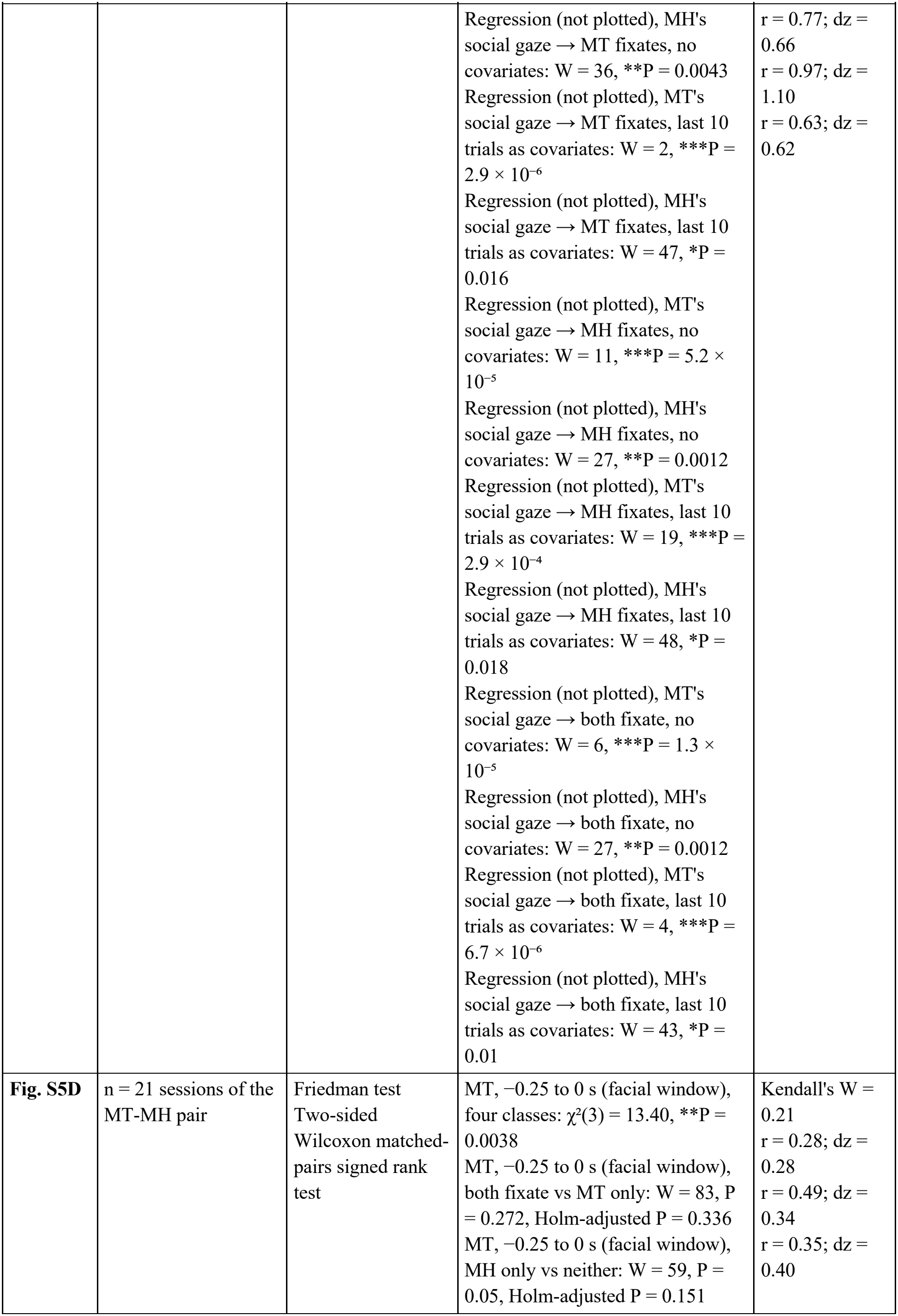
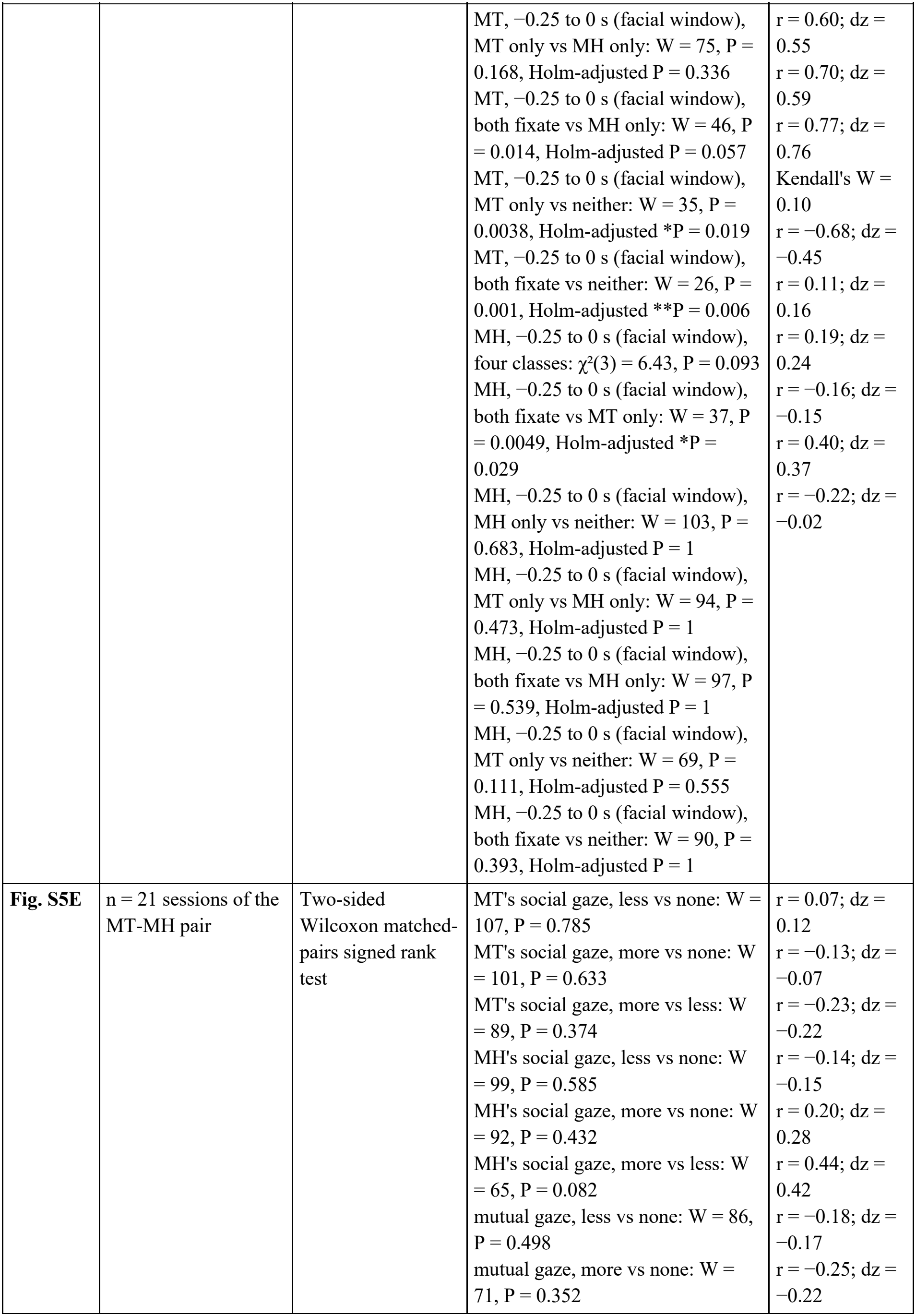
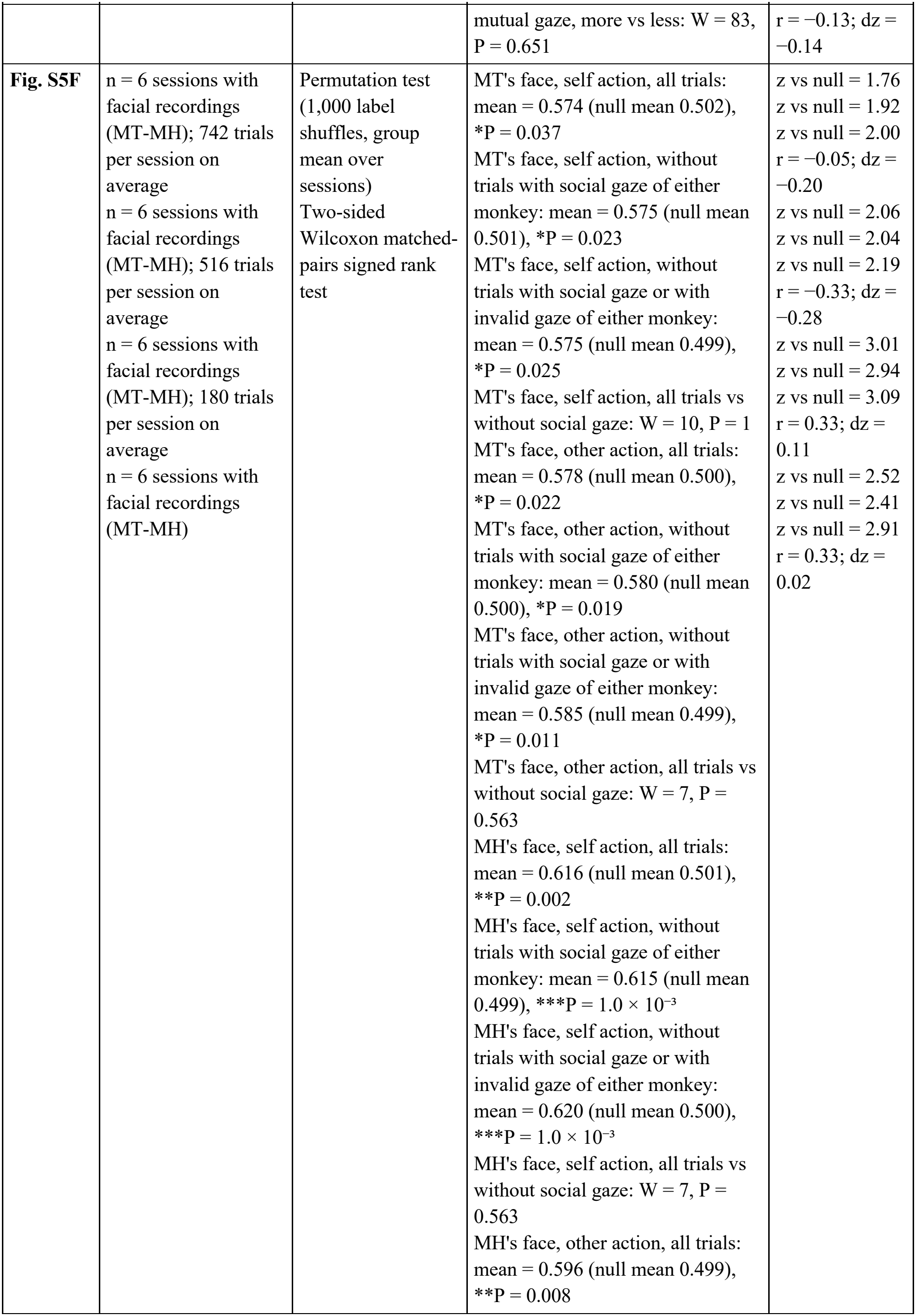
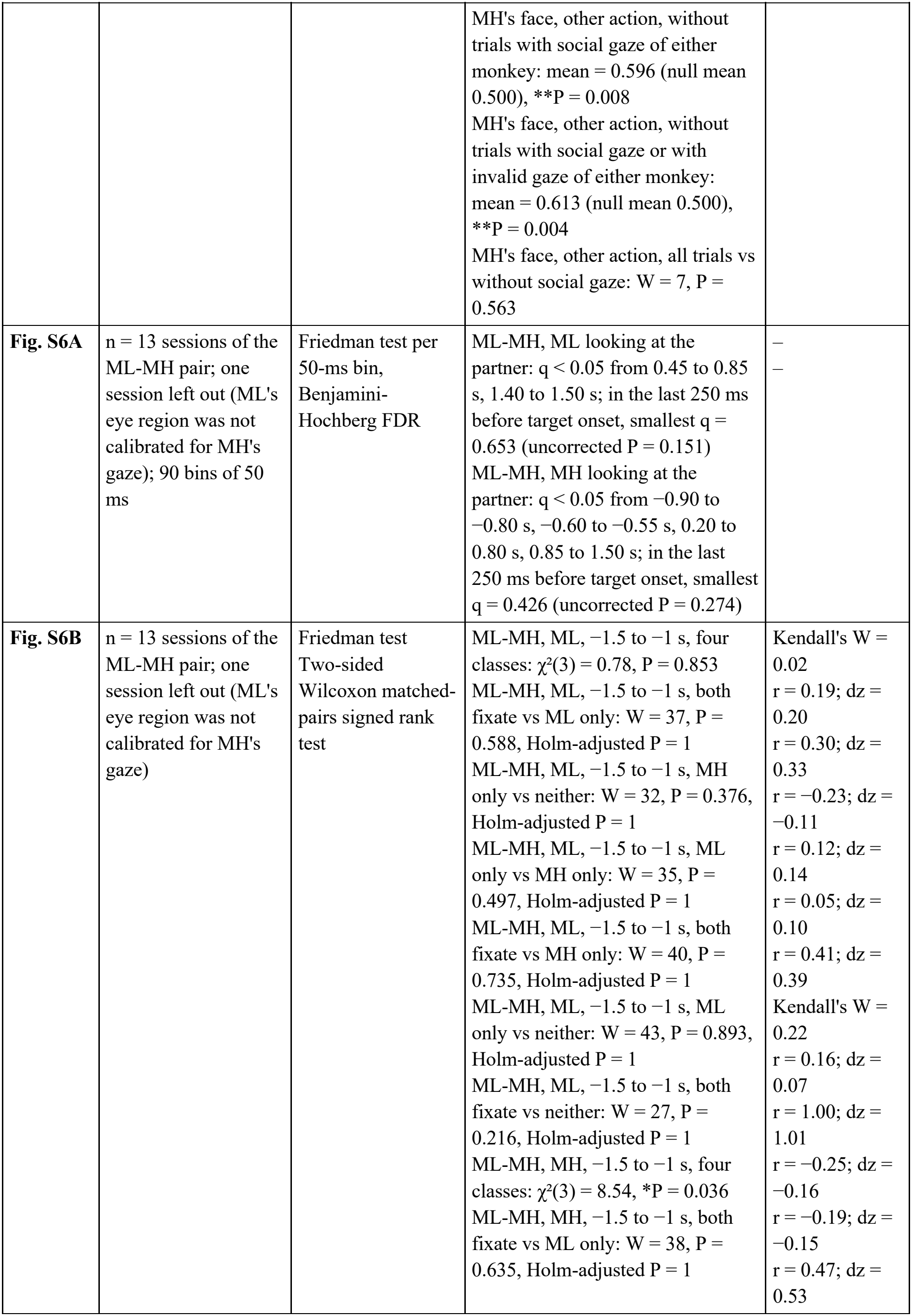
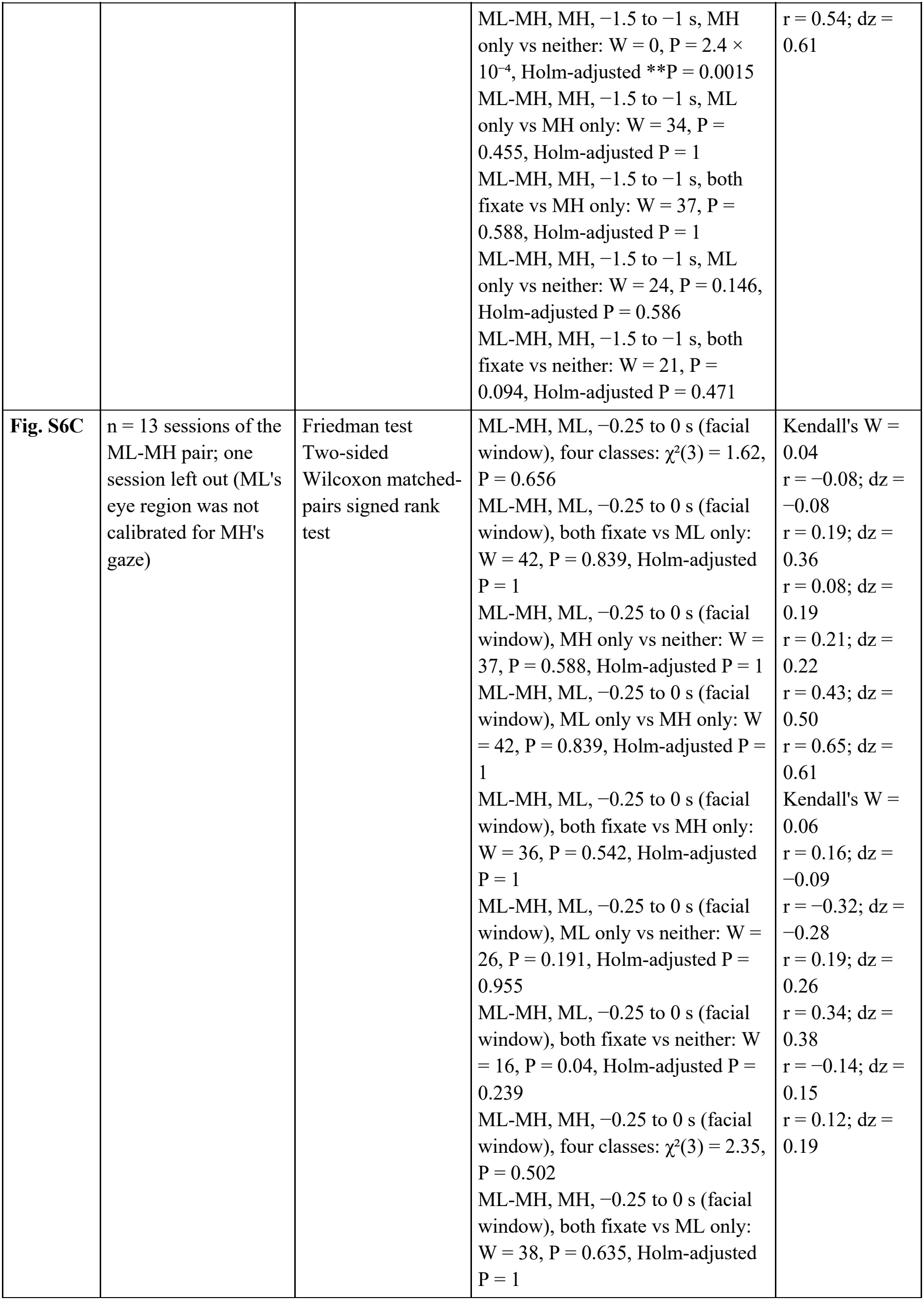
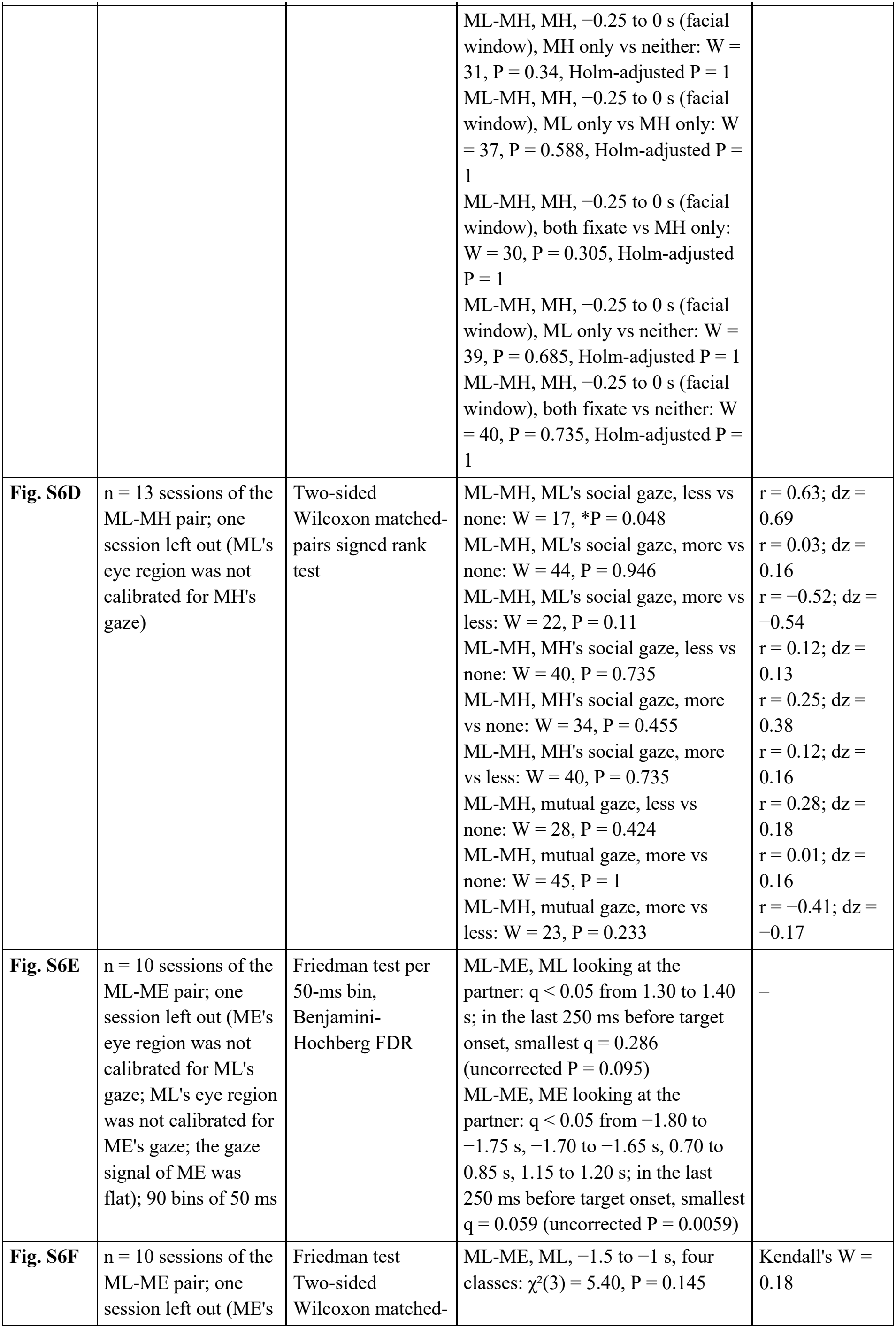
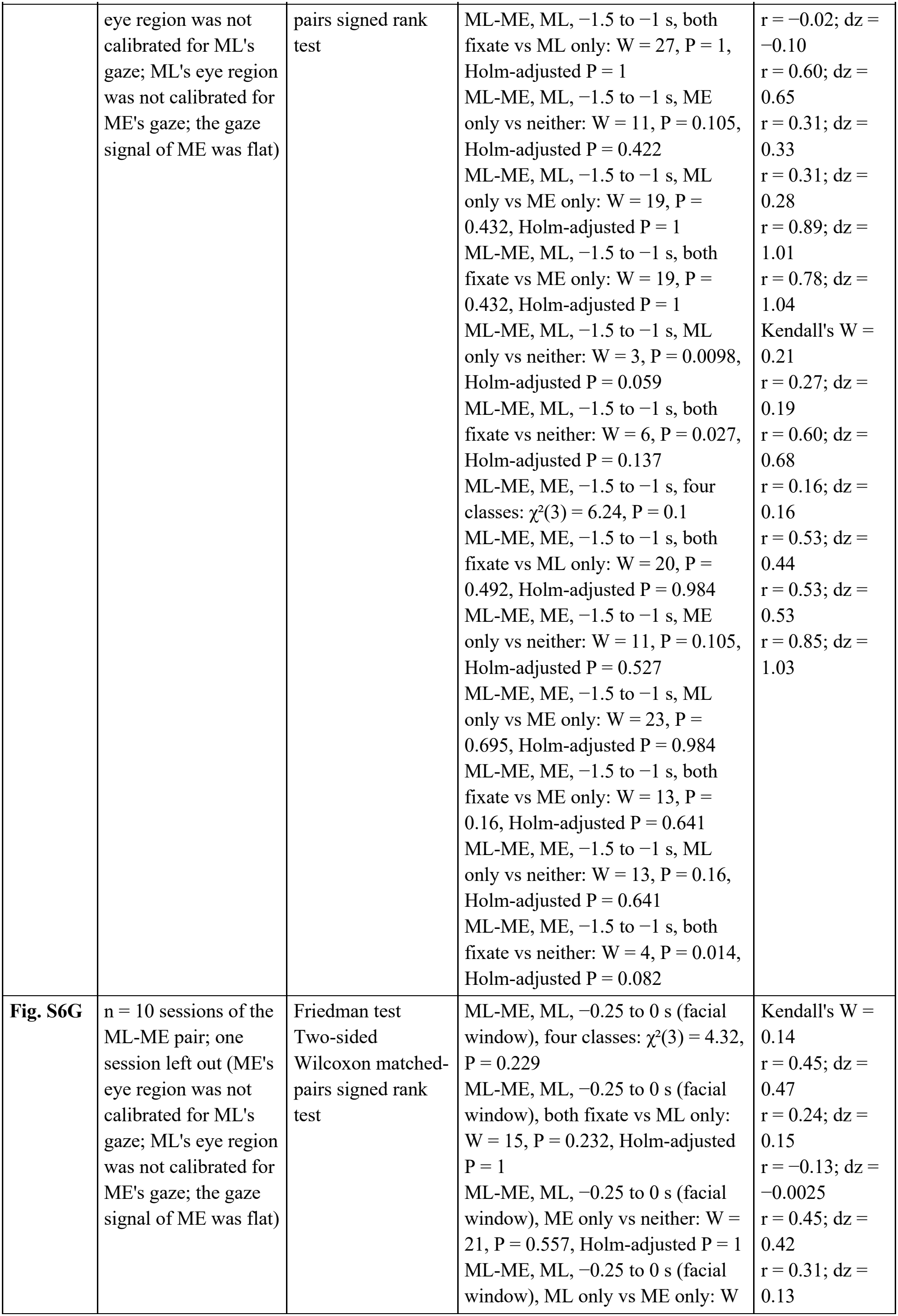
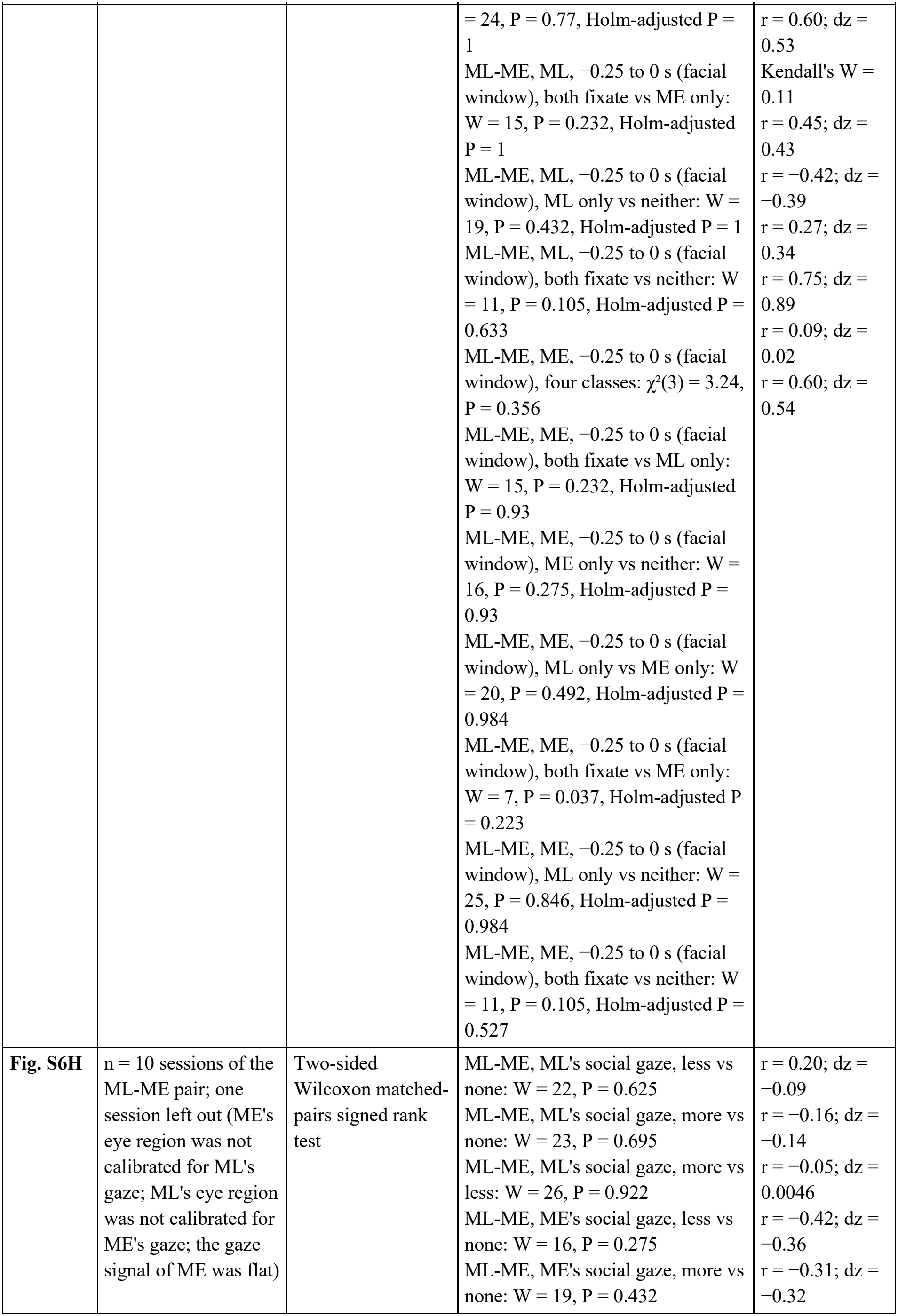
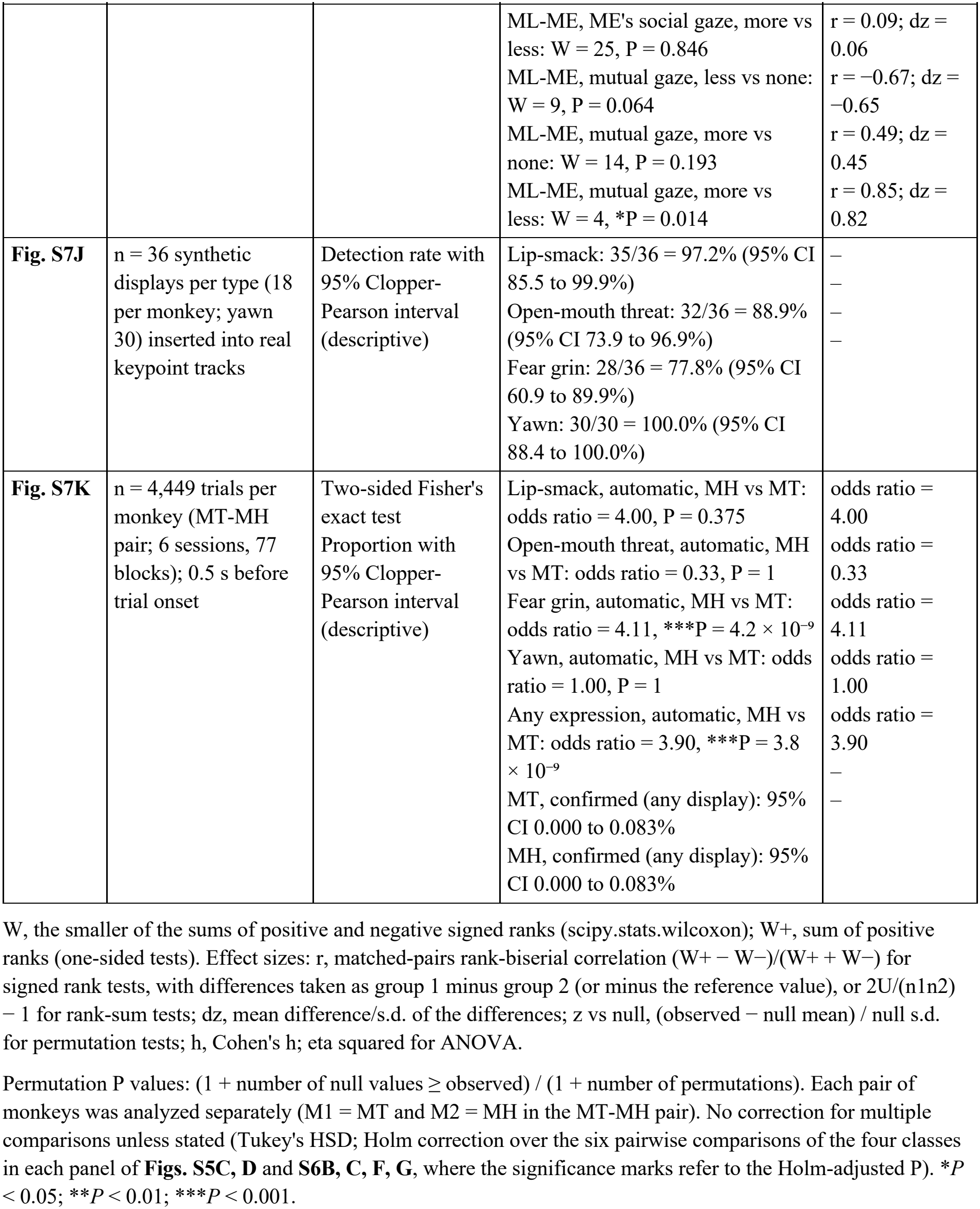
Detailed statistical information.

